# Comprehensive assessment of haplotype phasing with long-read sequencing in the era of complete reference genomes

**DOI:** 10.64898/2026.12.01.770700

**Authors:** Zhenxian Zheng, Daniil Ten, Minggao He, Zilan Qin, Xinyi Guo, Jingcheng Zhang, Xian Yu, Lei Chen, Ruibang Luo

## Abstract

Accurate haplotype phasing is fundamental to long-read genomic analysis, yet its performance across sequencing conditions and complex genomic regions remains insufficiently characterized. Here, we systematically benchmark different phasing methods using Genome in a Bottle samples across different long-read platforms, reference genomes, sequencing coverages, variant inputs, genomic contexts. Our results show that T2T-CHM13 generally improved read haplotagging recall in difficult genomic regions by 11.9–14.7% compared with GRCh38, while enabling more continuous phasing across previously unresolved regions. Nevertheless, switch error rates in difficult regions remained over 16-fold higher than in easy regions. Among five phasing methods, Margin generally achieved the lowest switch error rates but produced shorter phase blocks, while LongPhase provided the best balance between accuracy, continuity, and computational efficiency. Incorporating additional genetic variants improved phasing continuity but often increased errors, whereas allele-specific methylation increased phase-block NG50 on average ∼59% on ONT datasets, with accuracy trade-offs varying by platform and workflow. Notably, despite phasing over 98% of benchmarkable heterozygous SNPs, only 62.40–76.90% of reads could be haplotagged, primarily due to the absence of informative heterozygous variants. Together, our findings reveal key trade-offs and remaining challenges in long-read haplotype reconstruction and provide a reproducible framework for phasing evaluation.

## Introduction

Phasing, or haplotype assembly, which reconstructs the two homologous haplotypes, has evolved from a largely downstream inference problem to a core component of long-read genome analysis^1–3^. With short-read sequencing, long-range haplotypes are difficult to resolve directly because individual reads typically span only a limited number of heterozygous sites, and phasing therefore often relies on population linkage disequilibrium, family information, or statistical inference^4–7^. In contrast, long reads spanning tens of kilobases can connect multiple heterozygous variants in a single read, enabling direct reconstruction of haplotypes across much longer genomic intervals^2^. This capability has become increasingly important in the era of complete reference genomes, which expose previously unresolved repetitive and structurally complex regions where accurate phasing remains challenging^8, 9^. Reliable long-read phasing enables haplotype-resolved variant analysis^10–13^, allele-specific studies^14, 15^, and genome assembly^16^, providing essential insights into genetic variation and genome organization^17^.

Although existing phasing methods adopt different algorithmic strategies, their core objective is to use allele co-occurrence across sequencing reads to partition heterozygous variants, and often the reads themselves, into two homologous haplotypes. WhatsHap formulates read-based phasing as a weighted minimum error correction problem to minimize allele conflicts across reads^18^. HapCUT2 models variant linkage as a graph and uses likelihood-based optimization to identify the most supported haplotype configuration^19^. Margin uses a probabilistic hidden Markov model to jointly infer genotypes, haplotypes, and read assignments^13^, while LongPhase constructs long-range phase blocks using linkage among heterozygous variants on long reads^20^. In parallel, assembly-based methods such as hifiasm^21, 22^ and Verkko^23, 24^ directly reconstruct haplotype-resolved genome assemblies from long-read data. Together, these approaches offer diverse phasing strategies, but their performance requires evaluation within the broader workflow. The effects of key workflow components, including upstream variant inputs, core phasing algorithms, and downstream read haplotagging, on phasing accuracy and overall performance remain insufficiently characterized. Although current methods can produce phase blocks spanning hundreds of kilobases with low phasing error rates^25^, their performance across sequencing coverages and challenging genomic regions, including low-complexity regions, segmental duplications, centromeres, challenging medically-relevant genes and other repetitive or structurally complex sequences, is less well understood^26^. The effects of different variant classes, including SNPs, indels, and multi-allelic variants, as well as allele-specific methylation (ASM), also remain underexplored.

In this study, we systematically benchmarked five alignment-based phasing methods using three Genome in a Bottle (GIAB) reference samples across sequencing platforms, reference genomes, coverage levels, and variant inputs. Using the near-complete HG002 Q100 truth set, we evaluated phasing accuracy, continuity, and downstream read haplotagging. T2T-CHM13 improved phasing continuity and read haplotagging, particularly in challenging genomic regions, while reducing switch-error counts in 16 of 18 method–platform combinations across challenging medically relevant genes. Across sequencing coverages, LongPhase reduced switch error rates by 39–69% from 10× to 30×, achieving a favorable balance between phasing accuracy and continuity, while Margin consistently achieved the lowest error rates at the expense of shorter phase blocks. Our results showed that additional genetic and epigenetic signals improved phasing continuity but sometimes increased errors. Assembly-based methods achieved substantially longer phase blocks but generally exhibited higher switch error rates than alignment-based methods. At the read level, haplotagging remained incomplete, with 20.90–29.50% of ONT reads lacking overlapping heterozygous SNPs. Together, these results characterize the effects of reference completeness, sequencing conditions, variant inputs, and informative marker availability on long-read phasing performance.

## Results

### Overview of the phasing benchmarking design

We benchmarked phasing performance using five major long-read phasing algorithms, WhatsHap^27^, LongPhase^20^, Margin^28^, HapCUT2^19^, and HiPhase^25^ (PacBio only), to assess the robustness and consistency of current phasing methods across different datasets and conditions. Three GIAB reference samples (HG001, HG002, and HG005) with high-confidence phased truth sets were included in the evaluation. HG002 served as the primary benchmarking sample, using the GIAB v5.0q phased small-variant benchmark, derived from the T2T-HG002 v1.1 diploid assembly^29^, which provides highly accurate (Q100+) and near-complete maternal and paternal haplotype sequences validated using multiple sequencing technologies. For HG001, we used the Platinum Pedigree truth set^30^, which integrates sequencing evidence and Mendelian inheritance information from an extended family to establish high-confidence phased variants. For HG005, we used GIAB v4.2.1 benchmark variants phased using HPRC2 trio-assisted haplotype assemblies for phasing evaluation^31^. As illustrated in **Figure 1a**, we also used all phased heterozygous SNPs from the truth set within benchmark regions as phasing inputs to assess phasing performance independently of upstream variant calling errors. We also included variants called by Clair3^10^, DeepVariant^11^, and LongcallD^32^ to assess the impact of variant inputs on downstream phasing, rather than caller performance.

**Figure 1.**
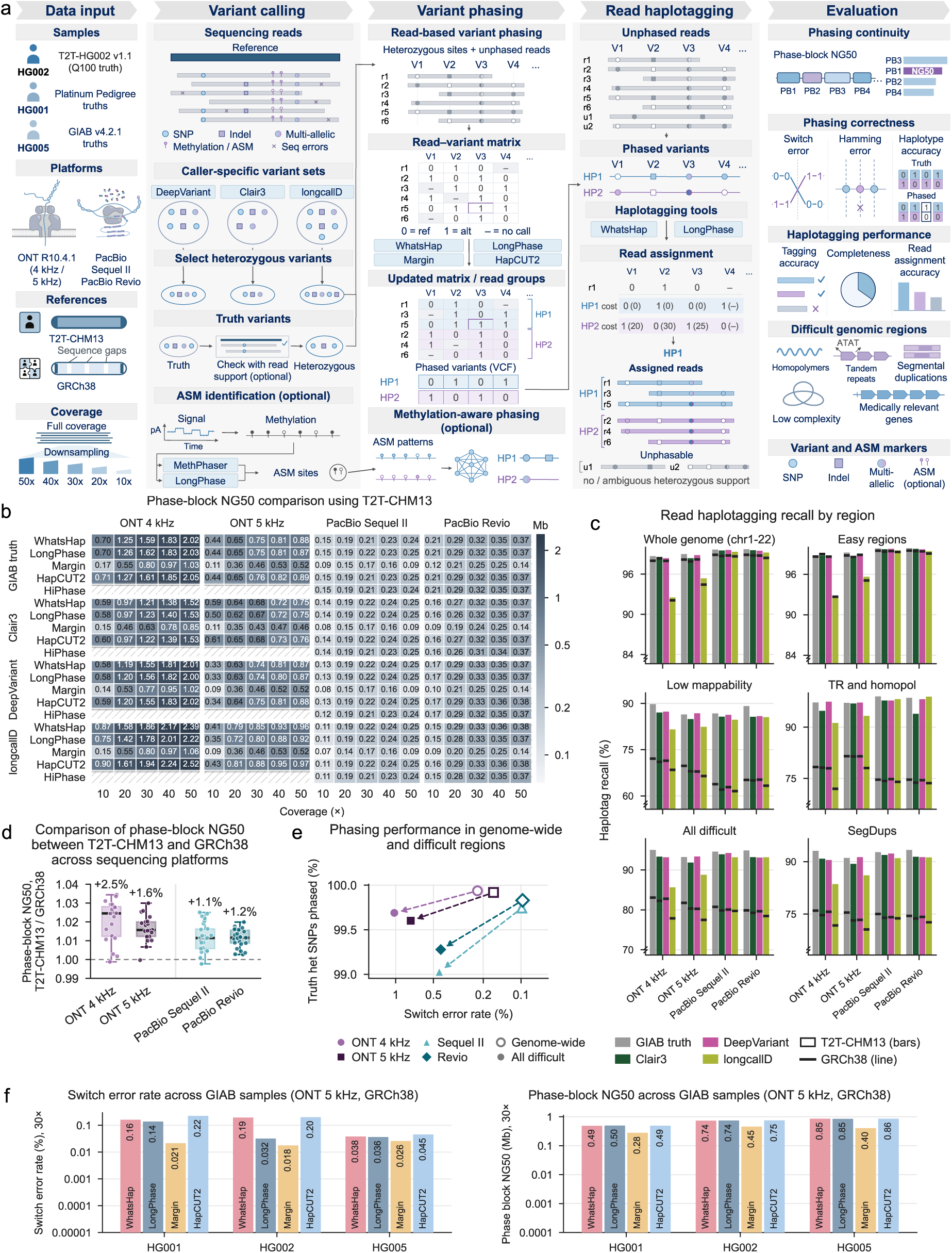
Overview of the long-read haplotype phasing and read haplotagging benchmarking workflow. (a) Overview of sequencing datasets, reference genomes, variant inputs, phasing methods, read haplotagging, and evaluation metrics. (b) Phase-block NG50 across phasing methods, variant inputs, sequencing platforms, and coverages on T2T-CHM13 reference. (c) Read haplotagging recall between T2T-CHM13 and GRCh38 across different genomic regions. Bars represent T2T-CHM13, and horizontal lines represent GRCh38. (d) Comparison of phase-block NG50 between T2T-CHM13 and GRCh38 across sequencing platforms. (e) Comparison of switch error rates and percentages of phased heterozygous SNPs between genome-wide and difficult regions using WhatsHap on T2T-CHM13. (f) Switch error rates (left) and phase-block NG50 (right) across HG001, HG002, and HG005 using ONT 5kHz data at 30× on GRCh38.

For all ONT and PacBio samples in HG002, we benchmarked phasing performance against both T2T-CHM13 v2.0 and GRCh38 reference genomes at sequencing coverages ranging from 10× to 50× to assess the effects of sequencing platform, reference genome, and coverage (**Figure 1a** and **Supplementary Tables 1–3**). As T2T-CHM13-based benchmark truth variants were available only for HG002, the HG001 and HG005 samples were evaluated using GRCh38 only. We further focused on challenging genomic regions, where phasing performance remains insufficiently characterized, to systematically evaluate the robustness and limitations of different phasing algorithms across complex genomic contexts.

### Analysis of the phasing performance on T2T-CHM13 and GRCh38 reference genomes

To assess the impact of reference genome completeness on long-read phasing, we systematically compared phasing performance using T2T-CHM13 and GRCh38 across four sequencing datasets using HG002: ONT 4 kHz, ONT 5 kHz, PacBio Sequel II, and PacBio Revio. We first used GIAB truth variants as input to isolate phasing performance from upstream variant calling errors. **Figure 2a** and **Supplementary Table 4** summarize the results for each reference. Because the benchmark SNP sets differ between references, switch error rates were not interpreted as a direct measure of cross-reference accuracy improvement. Phasing continuity also improved, albeit modestly, with an average increase of 1.74% in phase-block NG50 (**Figures 1d and 2d**). At four representative loci, including *SHANK2* gene and repetitive regions, GRCh38 exhibited 82–131-kb phase-block gaps associated with reduced or absent read coverage, whereas T2T-CHM13 restored local coverage and enabled phase blocks to span these intervals (**Figure 2e**), revealing localized improvements. These results indicate that the more complete T2T-CHM13 reference improves read coverage and local phase continuity in regions unresolved in GRCh38.

**Figure 2.**
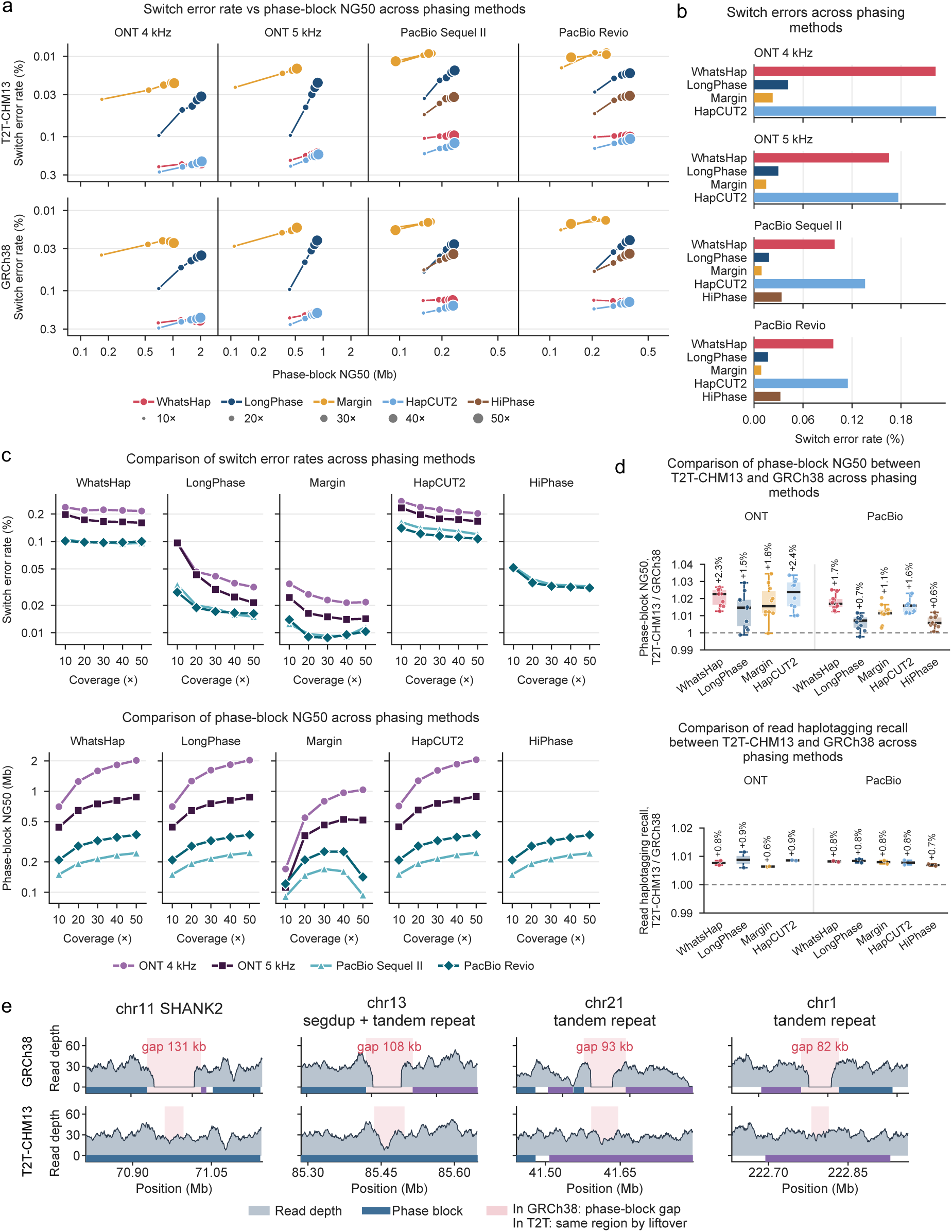
Performance comparison of phasing methods across sequencing platforms and coverages. (a) Comparison of switch error rates and phase-block NG50 across five phasing methods on T2T-CHM13 and GRCh38. Circle sizes indicate sequencing coverages from 10× to 50×. (b) Switch error rates across phasing methods at 30× on T2T-CHM13. (c) Switch error rates (top) and phase-block NG50 (bottom) across sequencing coverages (10×–50×) on T2T-CHM13. (d) Comparison of phase-block NG50 (top) and read haplotagging recall (bottom) between T2T-CHM13 and GRCh38 across phasing methods. (e) Representative genomic regions illustrating phase-block gaps on GRCh38 and their resolution on T2T-CHM13.

**Figure 3.**
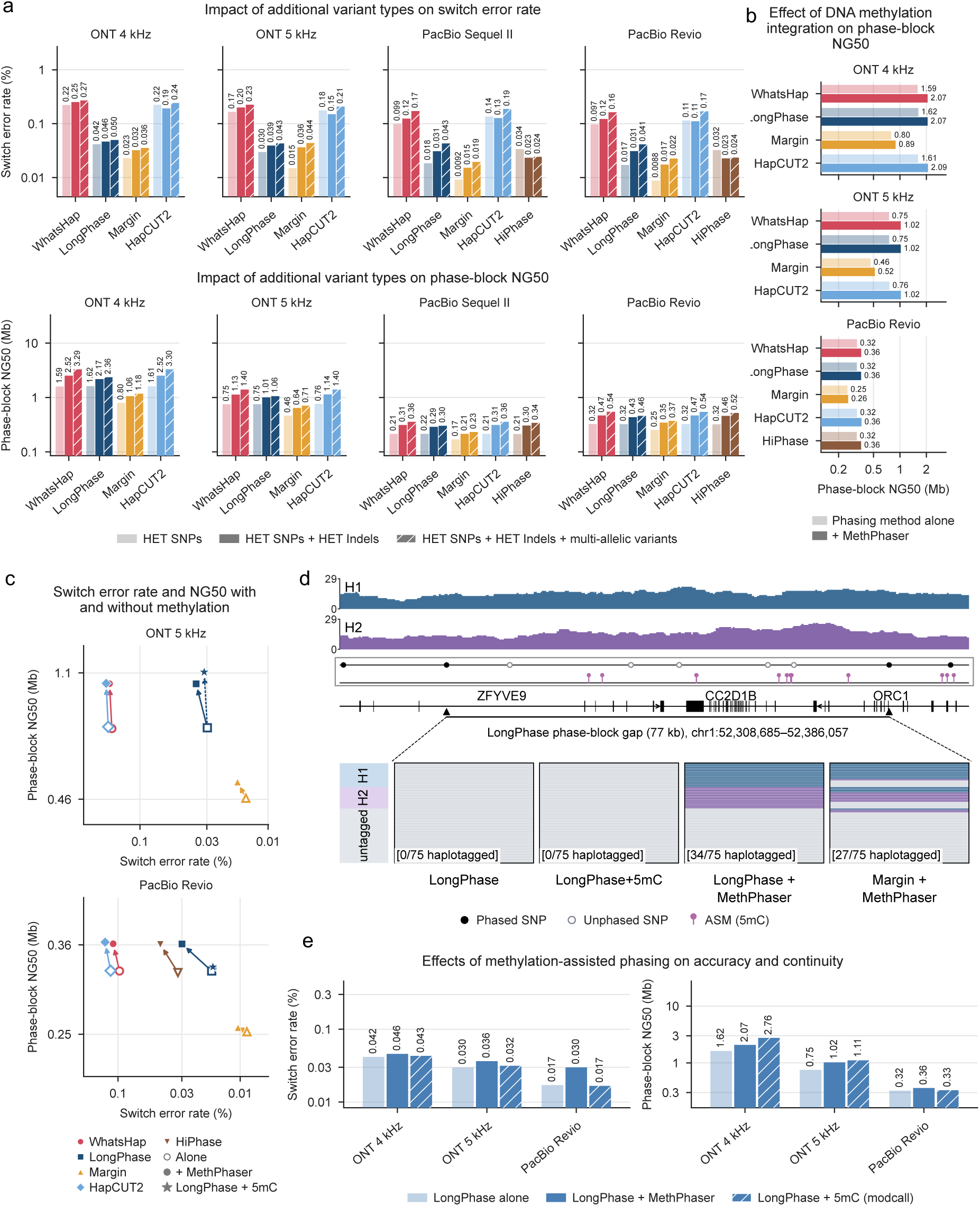
Effects of additional genetic and epigenetic signals on haplotype phasing. (a) Effects of incorporating heterozygous indels and multi-allelic variants on switch error rates (top) and phase-block NG50 (bottom) across phasing methods and sequencing platforms at 30× coverage on T2T-CHM13. Three input configurations were compared: SNPs only, SNPs plus heterozygous indels, and all heterozygous variants. (b) Comparison of phase-block NG50 before and after MethPhaser-based methylation-assisted phase-block extension across phasing methods and sequencing platforms. (c) Comparison of switch error rates and phase-block NG50 with and without methylation-assisted phasing on ONT 5kHz and PacBio Revio datasets. (d) Representative genomic example illustrating methylation-assisted read haplotagging across a 77-kb phase-block gap. Haplotype-specific read coverage, phased and unphased SNPs, and informative ASM sites are shown, together with read assignments obtained using LongPhase, LongPhase with 5mC phasing, and MethPhaser-assisted workflows. (e) Comparison of switch error rates and phase-block NG50 among LongPhase alone, LongPhase followed by MethPhaser, and LongPhase with native 5mC phasing across ONT and PacBio Revio datasets.

Notably, the benefits of T2T-CHM13 were more pronounced in read haplotagging recall within challenging genomic regions (**Figures 1c**, **4d and Supplementary Table 8**). At 30× coverage, the mean read haplotagging recall across four phasing methods increased from 82.9% to 95.1% in difficult regions for ONT 4 kHz, from 81.9% to 93.8% for ONT 5 kHz, from 80.7% to 94.8% for PacBio Sequel II, and from 80.0% to 94.7% for PacBio Revio. Substantial improvements were also observed in specific genomic contexts, including tandem repeats and homopolymers (78.0% to 97.2% for ONT 4 kHz and 74.7% to 98.9% for Sequel II), segmental duplications (74.9% to 93.1% for Sequel II), and satellites (68.5% to 98.2% for Revio) (**Supplementary Table 8**). Of these reads, 19.5–21.2% could not be evaluated on GRCh38, consistent with the read transitions in Figure 5d, where 8.60% of reads moved from outside the GRCh38 benchmark to correct assignments on T2T-CHM13. These results highlight the greater benefits of T2T-CHM13 for read haplotagging in challenging genomic regions than for genome-wide haplotagging completeness (**Supplementary Table 8).** Read-level transition analysis using ONT 5 kHz (**Figure 5d**) and PacBio Revio (**Supplementary Figure 2b**) further highlighted the benefits of T2T-CHM13 for haplotype recovery in difficult genomic regions. Using ONT 5 kHz data, 74.00% of reads remained correctly haplotagged on both references, while 10.67% gained correct haplotype assignments on T2T-CHM13, more than twice the proportion showing the reverse transition (4.55%). Notably, 8.60% of reads previously outside GRCh38 benchmark regions became correctly haplotagged on T2T-CHM13, compared with only 3.20% in the opposite direction. These findings demonstrate that T2T-CHM13 substantially expands the recovery of haplotype-resolved information in challenging regions by improving reference representation and benchmark accessibility.

**Figure 4.**
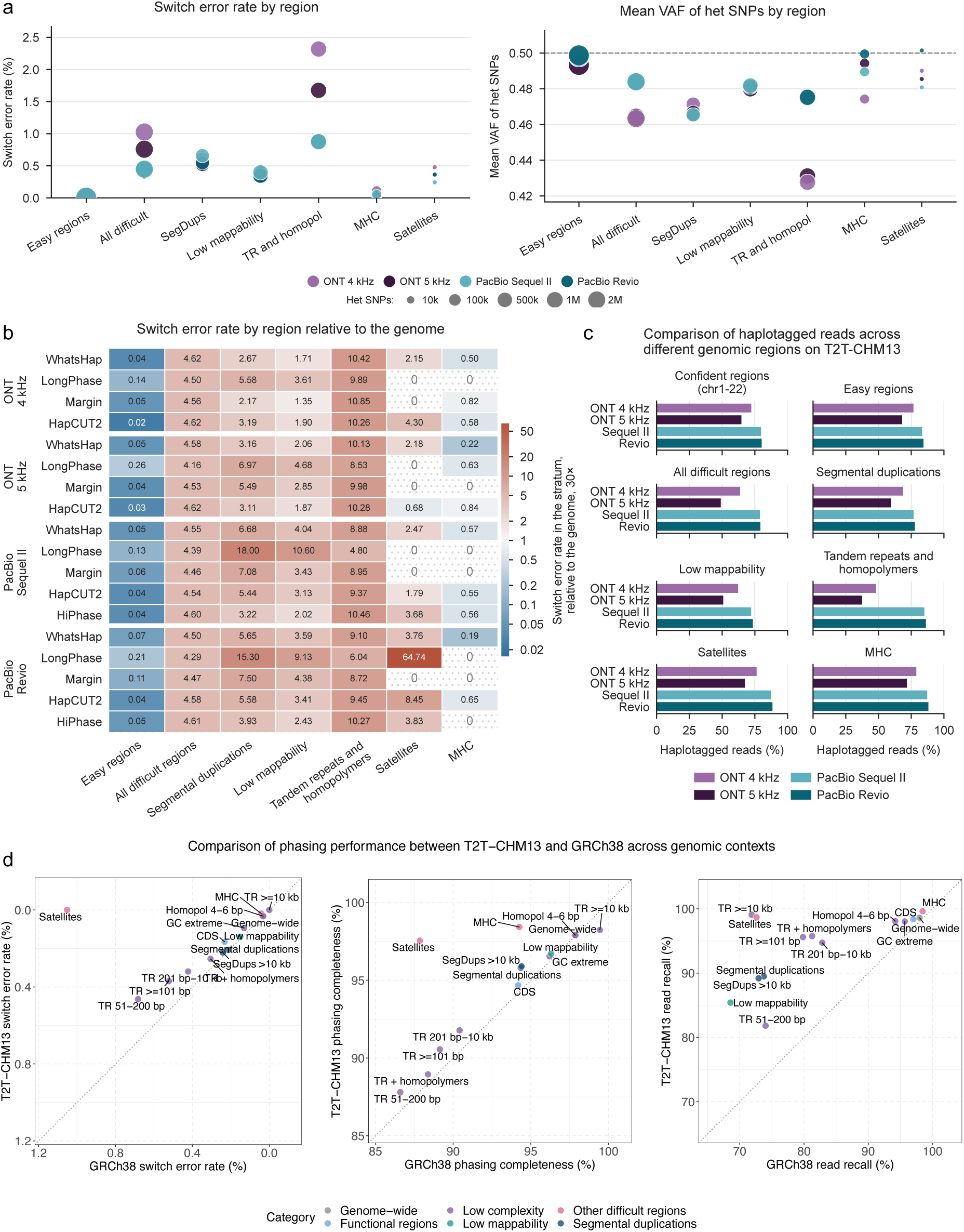
Phasing accuracy and read haplotagging performance across different genomic regions. (a) Comparison of switch error rates (left) and mean variant allele frequencies (VAFs) of heterozygous SNPs (right) across genomic regions and sequencing platforms at 30× on T2T-CHM13, using WhatsHap with GIAB truth variants. Circle sizes indicate the number of benchmark heterozygous SNPs. (b) Heatmap of switch error rates across genomic regions and phasing methods at 30× on T2T-CHM13, normalized to the corresponding genome-wide switch error rates. (c) Comparison of haplotagged-read percentages across genomic regions and sequencing platforms on T2T-CHM13. (d) Switch error rates (left), phasing completeness (middle), and read haplotagging recall (right) for T2T-CHM13 and GRCh38 across genomic contexts; switch error rates based on different benchmark SNP sets are shown descriptively. Colors distinguish genomic categories, and dashed lines indicate equal performance.

**Figure 5.**
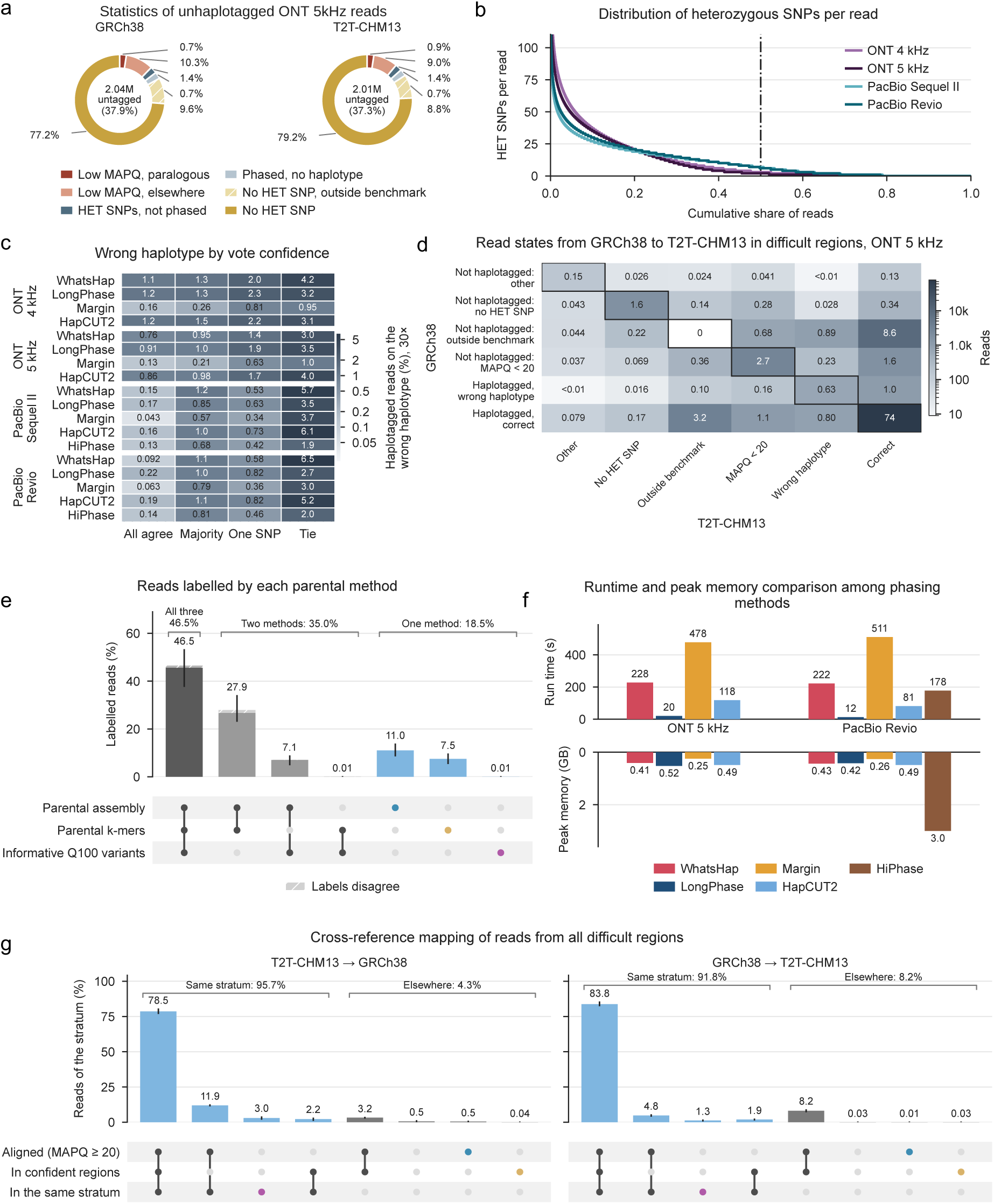
Characterization of read haplotagging, truth-label assignment, and computational performance. (a) Distribution of reasons for unhaplotagged reads in ONT 5-kHz data using GRCh38 and T2T-CHM13. (b) Number of heterozygous SNPs covered per read plotted against the cumulative proportion of reads across ONT and PacBio sequencing platforms. The vertical dashed line marks the 50th percentile of reads. (c) Percentage of incorrectly haplotagged reads across phasing methods and sequencing platforms at 30× on T2T-CHM13, grouped by allele-support confidence all agree (≥2 SNPs, all supporting one haplotype), majority (more SNPs supporting one haplotype, at least one supporting the other), one SNP, and tie (equal support). (d) Comparison of read haplotagging states between GRCh38 (rows) and T2T-CHM13 (columns) in difficult genomic regions using ONT 5 kHz data. Cell values indicate read fractions, with color intensity representing read counts. (e) Comparison of read haplotype assignments using parental-assembly alignment, parental-specific k-mers, and informative variants, including consensus and method-specific assignments. (f) Runtime and peak memory usage of phasing methods on chromosome 20 using ONT 5kHz and PacBio Revio data at 30× on T2T-CHM13. (g) Mapping destinations of reads originating from difficult genomic regions when aligned to the other reference genome, shown separately for T2T-CHM13 to GRCh38 and GRCh38 to T2T-CHM13. Reads are classified according to alignment status (MAPQ ≥ 20), inclusion in high-confidence benchmark regions, and retention within the same genomic stratum or mapping elsewhere.

We further evaluated phasing performance using variants called by Clair3^10^, DeepVariant^11^, and LongcallD^32^ (**Supplementary Table 5**). At HG002 30× coverage, variant callers missed 1.46–3.56% and 0.56–1.44% of truth heterozygous SNPs on ONT and PacBio, respectively, across the two reference genomes. Notably, missed heterozygous SNPs may reduce the informative markers available for phasing, particularly in complex regions newly resolved by T2T-CHM13. Meanwhile, phase-block NG50, phasing completeness, and genome-wide read haplotagging recall remained largely unchanged between the two references. These findings suggest that lower switch-error counts with caller-derived variants may reflect missed difficult-to-phase SNPs, potentially underestimating phasing errors and obscuring the benefits of T2T-CHM13 in complex regions.

### General analysis of different phasing methods across sequencing coverages

As shown in **Figure 2a-2c**, we evaluated five phasing algorithms across sequencing coverages from 10× to 50× using GIAB truth variants to assess coverage-dependent phasing performance. Generally, the five phasing algorithms exhibited distinct performance characteristics, with LongPhase achieving a favorable balance between phasing accuracy and continuity, Margin prioritizing accuracy, and WhatsHap and HapCUT2 achieving high phasing completeness but relatively higher error rates. At 30× coverage, Margin achieved the lowest switch error rates (0.0088–0.0239% across platforms and references), followed by LongPhase (0.0171–0.0424%), whereas WhatsHap and HapCUT2 exhibited higher error rates of 0.097–0.231% and 0.115–0.230%, respectively. On T2T-CHM13, LongPhase achieved ∼5–6-fold lower switch error rates than WhatsHap while maintaining comparable phase-block NG50 across all four sequencing platforms. Margin consistently achieved the lowest switch error rates but also the shortest phase blocks across all 40 settings. At 30× on T2T-CHM13, its phase-block NG50 was 21–51% shorter than LongPhase (**Supplementary Table 3**). Notably, LongPhase benefited substantially from increased coverage, reducing switch error rates by 39–69% from 10× to 30× on T2T-CHM13, with further reductions of 5–29% at 50×. In contrast, WhatsHap showed limited accuracy gains with increasing coverage, reducing switch error rates by only 4–16% from 10× to 30× and showing little further improvement at 50×, possibly due to its default 15× coverage limit. HapCUT2 also showed moderate accuracy improvements with increasing coverage but retained substantially higher switch error rates than LongPhase and Margin.

Phasing continuity also varied across sequencing platforms (**Figure 2c**). ONT datasets generally produced longer phase blocks than PacBio, with phase-block NG50 increasing from ∼0.4–0.7 Mb at 10× to 0.9–2.1 Mb at 50×, whereas PacBio showed more modest increases, from ∼0.15–0.21 Mb to 0.24–0.37 Mb. WhatsHap, LongPhase, and HapCUT2 achieved comparable phasing continuity, while Margin generally produced 21–51% shorter blocks (**Supplementary Table 3a** and **3b**). For example, LongPhase achieved NG50 values of 1.62 and 0.75 Mb on ONT 4kHz and 5kHz datasets, compared with 0.80 and 0.46 Mb for Margin, respectively. Despite achieving the lowest switch error rates, Margin showed declining phasing completeness at higher PacBio HiFi coverage. From 30× to 50×, completeness decreased from 99.04% to 94.56% on Sequel II and from 99.16% to 96.16% on Revio, accompanied by 44–45% reductions in phase-block NG50, potentially due to internal read downsampling. In contrast, the other four methods generally maintained high phasing completeness (>98%) and continued to improve phasing continuity with increasing coverage. These results highlight distinct trade-offs among phasing algorithms, with LongPhase providing a favorable balance between accuracy and continuity, Margin achieving the highest accuracy at the expense of shorter phase blocks, and WhatsHap and HapCUT2 prioritizing phasing completeness.

As shown in **Figure 5f** and **Supplementary Table 18**, computational efficiency differed substantially. LongPhase was the fastest, completing chromosome 20 phasing on average in ∼16 seconds on all platforms, substantially faster than HapCUT2 (∼100 seconds), WhatsHap (∼220 seconds), and Margin (∼495 seconds). HiPhase required 177 seconds on PacBio Revio. In terms of memory usage, Margin required the least memory (252–271 MB), followed by WhatsHap (418–445 MB), HapCUT2 (497 MB), and LongPhase (433–535 MB), whereas HiPhase required substantially more memory (3,066 MB) on PacBio Revio.

### Performance on different genomic contexts

Beyond genome-wide evaluation, we assessed phasing performance across challenging genomic regions from GIAB genomic stratifications^33^, including segmental duplications, low-mappability regions, tandem repeats, homopolymers, satellites, and the MHC region (**Figures 4a**, **4b** and **Supplementary Tables 6, 7 and 11**). Difficult regions contained ∼21% of benchmark heterozygous SNPs (452,885 on GRCh38 and 465,066 on T2T-CHM13), yet exhibited substantially elevated switch error rates across all five phasing methods and sequencing platforms (**Figure 1e**). At 30× coverage, switch error rates ranged from ∼0.06% to 1.1% in difficult regions on GRCh38, compared with 0.001–0.009% in easy regions. Similar differences persisted on T2T-CHM13 (0.04–1.0% versus 0.001–0.008%). Tandem repeats, homopolymers, and satellites were particularly challenging. For example, WhatsHap switch error rates on ONT 4kHz data increased from 0.0085% in easy regions to 1.1% across difficult regions and 2.5% in tandem repeats and homopolymers. These differences persisted despite using high-confidence truth variants as phasing inputs, indicating that phasing errors in complex regions cannot be attributed solely to upstream variant calling.

On T2T-CHM13, substantial differences in phasing accuracy persisted across genomic contexts (**Figures 4a** and **4b**). At 30× coverage, WhatsHap switch error rates in tandem repeats and homopolymers reached 2.32% and 1.68% on ONT 4 kHz and 5 kHz, and 0.88% on both PacBio Sequel II and Revio, compared with 0.0080%, 0.0083%, 0.0048%, and 0.0066% in easy regions, respectively. LongPhase reduced these errors to 0.41%, 0.25%, 0.09%, and 0.10%, respectively, but substantial regional differences remained. After normalization to the corresponding genome-wide switch error rates, tandem repeats and homopolymers exhibited 4.80–10.83-fold higher error rates across phasing methods and sequencing platforms on T2T-CHM13 (**Figure 4b**). On ONT 5 kHz, WhatsHap switch error rates also reached 0.52% in segmental duplications and 0.34% in low-mappability regions. Consistent with these patterns, the proportion of inconsistent read links increased on average from 1.02% in easy regions to 13.20% in tandem repeats and homopolymers on ONT, and from 0.04% to 8.56% on PacBio (**Supplementary Figure 3**). Chromosome-wide analysis further revealed uneven distributions of switch errors across both references, alongside extensive sequence gaps in GRCh38 that were absent from T2T-CHM13 (**Figure 6b**). These results highlight the persistent challenges of accurate phasing in repetitive and structurally complex regions, even with a complete reference genome.

**Figure 6.**
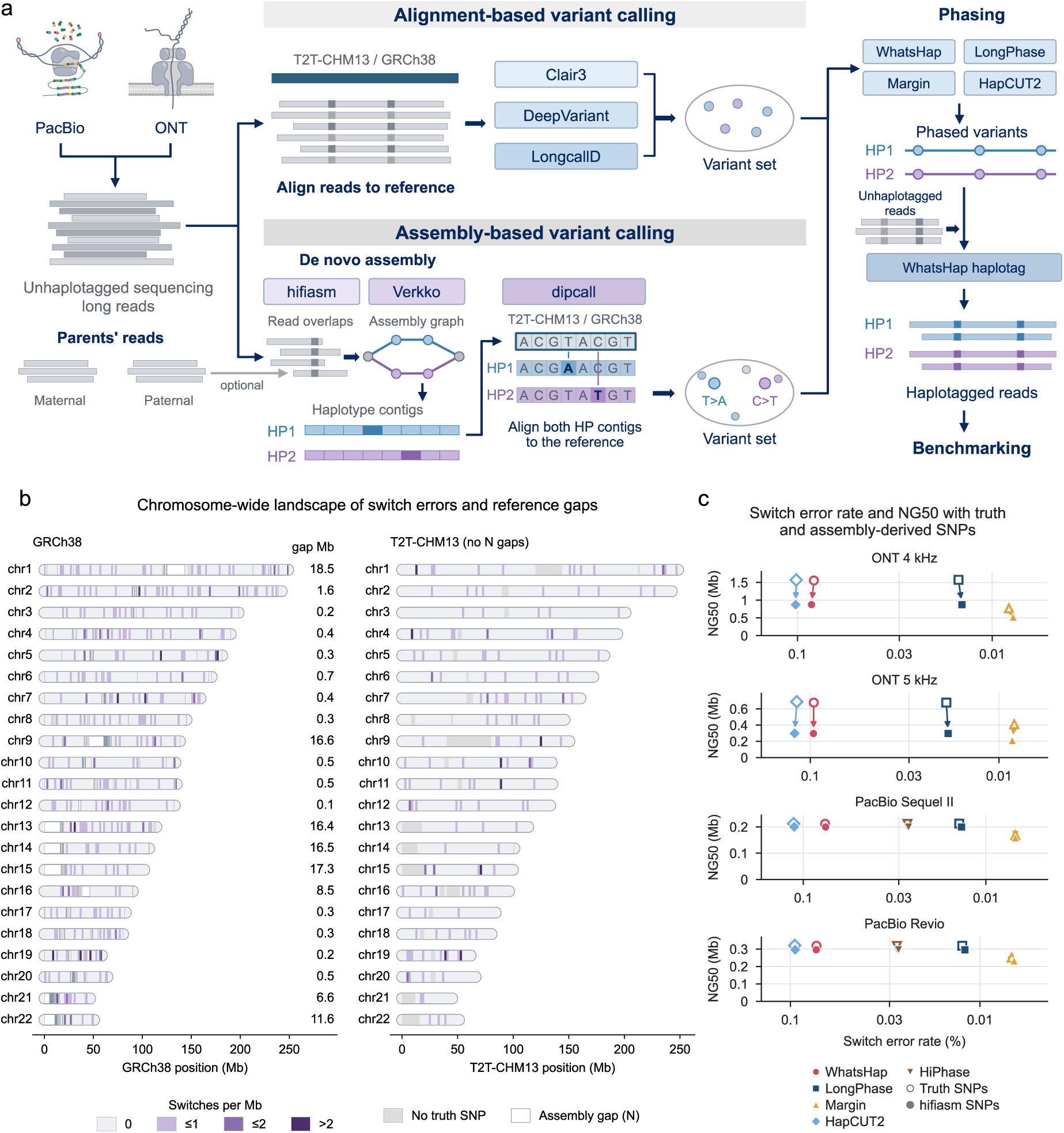
Assembly-based variant calling workflow and benchmarking. (a) Workflow of assembly-based variant calling, followed by read-based phasing, read haplotagging, and benchmarking. Parental reads were optionally incorporated for trio-assisted assembly. (b) Chromosome-wide distribution of switch errors and reference sequence gaps on GRCh38 and T2T-CHM13 using PacBio data with LongPhase at 30× coverage. Colors indicate switch error densities, gray regions lack benchmark truth SNPs, and the central column indicates GRCh38 sequence gap sizes. (c) Switch error rates and phase-block NG50 with GIAB truth SNPs (open) and hifiasm-derived SNPs (filled), evaluated on heterozygous SNPs present in both inputs, at 30× on T2T-CHM13.

Read-level analyses further revealed distinct limitations across these regions (**Figures 4a**, **4c**, **Supplementary Figure 3, Supplementary Tables 8, and 10**). In the 30× ONT 5kHz dataset, T2T-CHM13 reduced mismatch rates from 0.62% to 0.58% and indel rates from 1.5% to 1.3% across difficult regions, but the haplotagged-read fraction remained unchanged at 49%. In tandem repeats and homopolymers, the mean absolute deviation of heterozygous SNP allele frequencies from the expected value of 0.50 reached 0.13, compared with 0.085 in easy regions, while the fraction of read links exhibiting more than two allele patterns increased from ∼1% to 13–14%. Only 36–38% of reads were haplotagged in these regions, compared with 68% in easy regions (**Supplementary Figures 2d** and **3**). In segmental duplications, low-mapping-quality read depth increased from 3.5% to 4.9% with T2T-CHM13, with no improvement in the haplotagged-read fraction (60%). By contrast, satellite regions showed substantial alignment improvements, with low-mapping-quality read depth decreasing from 6.7% to 0.88%, mismatch rates from 1.9% to 0.59%, and indel rates from 3.9% to 1.3%, accompanied by an increase in haplotagged reads from 49% to 67%. However, only 859 benchmark heterozygous SNPs were available in T2T-CHM13 satellite regions, compared with 2,494 on GRCh38, limiting reliable assessment of phasing accuracy. Together, these results reveal region-specific benefits of T2T-CHM13, with persistent challenges in phasing and haplotagging (**Figure 4d**). To further assess the comparability of these regional results, we examined cross-reference read mapping (**Figure 5g**). While 95.70% and 91.80% of reads retained their genomic-stratum assignments in the T2T-to-GRCh38 and reverse comparisons, respectively, only 78.50% and 83.80% also remained within high-confidence benchmark regions with MAPQ ≥ 20. These findings indicate that regional performance differences may partly reflect reference-dependent changes in benchmark eligibility.

### Phasing performance on challenging medically relevant genes

We further assessed phasing performance across challenging medically relevant genes (CMRG) to investigate the benefits of T2T-CHM13 at clinically relevant loci using the v1.0 CMRG reference comparison described in the **Methods “Challenging medically relevant genes evaluation”** section (**Supplementary Tables 11** and **13**). Among 224 CMRG genes represented on both references with at least two heterozygous SNPs on each, T2T-CHM13 improved phasing completeness in all 18 method– platform combinations. Switch-error counts decreased in 16 combinations and remained unchanged in two. For WhatsHap, the percentage of correctly phased genes increased from 95.10% to 98.20% (213 to 220 of 224 genes) on ONT 4 kHz and from 87.10% to 90.60% (195 to 203 genes) on PacBio Revio, with switch errors decreasing from 18 to 4 and from 21 to 0, respectively. CMRG benchmark coverage differed by more than 1 percentage point between references for 21 of the 224 genes, in all but one case being lower on T2T-CHM13. Restricted to the remaining 203 genes, WhatsHap phased more genes correctly on T2T-CHM13 in all four datasets (86.70–97.54% versus 82.76–94.09% on GRCh38), with lower switch error rates (0–0.068% versus 0.158–0.260%; **Supplementary Table 11**).

The benefits were particularly pronounced at individual genes. For example, phasing completeness at *CBS* increased from 9.30% to 100.00% on PacBio Sequel II and from 44.20% to 100.00% on Revio, accompanied by increases in read haplotagging recall from 0.00% to 100.00% in both datasets (49 and 36 evaluable reads, respectively). Similarly, at *KCNE1*, phasing completeness increased from 68.80– 93.80% on GRCh38 to 100.00% on T2T-CHM13 across all four sequencing datasets, while read haplotagging recall increased from 38.00–51.60% to 100.00% (**Supplementary Table 13**). Notably, masking GRC-flagged false duplications in GRCh38 restored complete phasing at *KCNE1*, *CBS*, and *CRYAA*, suggesting that reference assembly errors contributed substantially to the observed phasing failures. These results highlight the benefits of complete reference genomes for improving phasing and read haplotagging at medically relevant loci.

### Integrating multiple variant signals into phasing workflows

Most existing long-read phasing workflows primarily rely on heterozygous SNPs, although any genetic or epigenetic signal that distinguishes the two haplotypes including indels, multi-allelic variants, and allele-specific methylation (ASM) may provide complementary haplotype information^34, 35^. These additional phasing signals may be particularly beneficial in regions with sparse informative heterozygous SNPs. To assess the contributions of additional genetic variants, we compared SNP-only phasing with the inclusion of all available heterozygous variants. In the HG002 T2T-CHM13 benchmark, ∼2.20 million heterozygous SNPs were benchmarked, alongside 477,062 heterozygous indels and 175,271 multi-allelic variants available as additional phasing markers, representing 21.7% and 8.0% of the 2,200,909 SNPs, respectively. Incorporating additional variants generally improved phasing continuity across sequencing platforms and algorithms, but often increased phasing errors (**Figure 3a** and **Supplementary Table 14**). For WhatsHap, adding indels increased phase-block NG50 from 1.59 to 2.52 Mb on ONT 4 kHz and from 0.75 to 1.13 Mb on ONT 5 kHz, with further increases to 3.29 and 1.40 Mb when all heterozygous variants were included. Similar improvements were observed on PacBio Sequel II (0.21 to 0.36 Mb) and Revio (0.32 to 0.54 Mb). LongPhase and HapCUT2 also benefited substantially, with NG50 increasing from 1.62 to 2.36 Mb and from 1.61 to 3.30 Mb, respectively, on ONT 4 kHz. However, these gains were accompanied by increased switch error rates, particularly for LongPhase on PacBio Sequel II (0.018% to 0.043%) and Margin on ONT 5 kHz (0.015% to 0.044%). In contrast, adding indels reduced switch errors for HapCUT2 on ONT 4 kHz (0.22% to 0.19%) and HiPhase on PacBio Sequel II (0.034% to 0.023%), highlighting algorithm-dependent optimization to additional variants.

We further evaluated whether ASM could provide additional haplotype-informative signals beyond genetic variants (**Supplementary Table 15**). In total, 396,598, 385,054, and 32,608 informative ASM sites were identified for LongPhase methylation-assisted phasing on ONT 4 kHz, ONT 5 kHz, and PacBio Revio, respectively (**Supplementary Table 15c**). Incorporating ASMs into LongPhase substantially improved phasing continuity on ONT datasets, increasing phase-block NG50 by 70% (1.62 to 2.76 Mb) and 47% (0.75 to 1.11 Mb) on ONT 4kHz and 5kHz datasets, respectively (**Figure 3e**). These improvements exceeded those achieved by SNP-only phasing with WhatsHap (1.59 and 0.75 Mb), Margin (0.80 and 0.46 Mb), and HapCUT2 (1.61 and 0.76 Mb). For LongPhase’s native 5mC mode on ONT, the increased continuity was accompanied by small absolute increases in switch error rates, from 0.042% to 0.043% and from 0.030% to 0.032%, respectively. Even after incorporating methylation, LongPhase maintained substantially lower switch error rates than WhatsHap (0.22% and 0.17%) and HapCUT2 (0.22% and 0.18%) on the two ONT datasets. In contrast, PacBio Revio showed a limited NG50 improvement of ∼2% (0.32 to 0.33 Mb), with an almost unchanged switch error rate (0.017%), consistent with the substantially fewer informative ASM sites identified in Revio data.

We further evaluated MethPhaser across different phasing methods (**Figure 3b**, **Supplementary Figures 1a**). On T2T-CHM13, MethPhaser increased phase-block NG50 by 1.12–1.36-fold across ONT datasets, with platform- and method-dependent accuracy trade-offs. On PacBio Revio, NG50 increased by only 1.02–1.12-fold. Joint SER–NG50 analysis showed greater continuity gains on ONT 5 kHz than PacBio Revio, with variable increases in phasing errors (**Figure 3c** and **Supplementary Figure 1b**). For LongPhase on Revio, MethPhaser increased switch error rates from 0.0171% to 0.0299% (+75%) on T2T-CHM13 and from 0.0283% to 0.0589% (∼2.1-fold) on GRCh38 (**Supplementary Table 15**). Compared with LongPhase followed by MethPhaser, LongPhase with its native 5mC mode achieved longer phase blocks on ONT 4 kHz (2.76 versus 2.07 Mb) and 5 kHz (1.11 versus 1.02 Mb), together with lower switch error rates across all three datasets (**Figure 3e**). A representative 77-kb phase-block gap further illustrated how informative ASM signals could support read haplotagging and provide additional linkage between regions that remained disconnected using SNP-only phasing (**Figure 3d**). However, the correctness of newly established methylation-mediated phase connections was not assessed here using SNP-based metrics in regions lacking informative heterozygous SNPs. Overall, these results highlight the potential of allele-specific methylation to improve phasing continuity, particularly on ONT datasets, while revealing accuracy trade-offs that depend on the platform and implementation.

### Characterization of remaining unhaplotagged reads

We further evaluated read haplotagging performance across different settings. As shown in **Supplementary Tables 2 and 3**, using GIAB truth variants, all five phasing methods achieved high haplotagging precision (∼98–100%), whereas haplotagging completeness varied substantially across sequencing platforms but changed little with increasing coverage (10×–50×) or different phasing methods. At 30× coverage on T2T-CHM13, WhatsHap assigned 69.3% and 62.7% of reads to haplotypes in ONT 4kHz and 5kHz datasets, respectively, compared with 76.6% and 76.9% for PacBio Sequel II and Revio. Switching from GRCh38 to T2T-CHM13 changed read haplotagging completeness by less than 1% (**Supplementary Table 8)**. Notably, although ONT showed lower read-level completeness, haplotagged reads accounted for 82.5–83.8% of aligned bases, compared with 76.9– 78.4% for PacBio. This discrepancy is consistent with a length-dependent bias in ONT read assignment, where longer reads are more likely to span informative heterozygous variants. Thus, read-level completeness alone may underestimate the amount of haplotype-resolved sequence information recovered from ONT data.

To investigate why reads remained unhaplotagged, we classified unassigned reads according to informative variant availability, mapping quality, benchmark-region coverage, and haplotype assignment status (**Figure 5a, Supplementary Figure 2a**, and **Supplementary Table 10**). The absence of overlapping heterozygous SNPs was the predominant cause, accounting for 20.90–29.50% of all reads in ONT and 12.70–12.80% in PacBio datasets, representing ∼55–79% of unhaplotagged reads. The distribution of heterozygous SNPs per read further supported this observation (**Figure 5b**). In contrast, only 0.10–0.27% of all reads overlapped phased SNPs but remained unassigned. Moreover, WhatsHap and LongPhase produced highly concordant read haplotype assignments using identical phased variant inputs, with conflicting labels for no more than 0.04% of all reads (**Supplementary Table 19**). These findings indicate that read haplotagging completeness is primarily constrained by the availability of informative variants rather than the haplotagging algorithm itself, even when variant phasing is highly accurate.

Genomic context also substantially influenced haplotagging completeness (**Figure 4c and Supplementary Table 8**). For ONT 5 kHz at 30×, the proportion of haplotagged reads decreased from 68% in easy regions to 49% across difficult regions, reaching only 38% in tandem repeats and homopolymers and 51% in low-mappability regions. Furthermore, conflicting haplotype evidence increased assignment errors, with 3.0–6.5% errors among reads with tied allele support compared with 0.09–1.1% for reads with consistently supporting SNPs in WhatsHap-based evaluations (**Figure 5c** and **Supplementary Figure 2c**). Together, these results indicate that the availability of informative heterozygous variants, rather than read assignment failure alone, is a major limitation of comprehensive read haplotagging, particularly in challenging genomic regions.

### Effects of variant calling accuracy on variant phasing and read haplotagging

Accurate variant calling is essential for reliable haplotype reconstruction, as missed or incorrectly called heterozygous variants can reduce the informative signals available for phasing. To assess this effect, we compared phasing performance using GIAB truth variants with variants called by Clair3, DeepVariant, and LongcallD across sequencing platforms and coverages. As shown in **Supplementary Table 5**, caller-derived variants generally resulted in fewer correctly phased heterozygous SNPs than truth variants, particularly at lower coverages. At 30× ONT 4 kHz on T2T-CHM13, among ∼2.20 million benchmark heterozygous SNPs, using WhatsHap, the number of truth SNPs missed or not correctly phased increased from ∼28,000 (1.3%) with truth variants to ∼64,000 (2.9%), ∼95,000 (4.3%), and ∼178,000 (8.1%) with DeepVariant, Clair3, and LongcallD, respectively. Notably, ∼141,000 SNPs (6.4%) in the LongcallD workflow were successfully called but remained unphased or incorrectly phased. In contrast, phase-block NG50 was 1.6 Mb with truth variants, compared with 1.6, 1.2, and 1.9 Mb for DeepVariant, Clair3, and LongcallD, respectively (**Figure 1b**), indicating that longer phase blocks did not necessarily correspond to more correctly phased variants.

The impact of variant calling extended to downstream read haplotagging. At 30× ONT 4 kHz on T2T-CHM13, read haplotagging recall decreased from 98.67% with truth variants to 98.36%, 98.56%, and 92.52% with DeepVariant, Clair3, and LongcallD, respectively (**Supplementary Table 5**). Genomic-context analyses further revealed substantial challenges in difficult regions (**Supplementary Table 12**), which contained 465,066 benchmark heterozygous SNPs, compared with 1,735,843 in easy regions on T2T-CHM13 (**Supplementary Table 6**). Overall, these results indicate that upstream variant calling substantially influences phasing correctness and read haplotagging, while phase-block continuity alone does not fully reflect the quality of haplotype reconstruction.

### Generalizability of different methods and settings across multiple GIAB samples

To assess the consistency of phasing performance across individuals, we further benchmarked three GIAB samples (HG001, HG002, and HG005) at 30× coverage on GRCh38 (**Supplementary Table 2**). On ONT 5 kHz (**Figure 1f**), Margin consistently achieved the lowest switch error rates across HG001, HG002, and HG005 (0.0215%, 0.0178%, and 0.0260%, respectively). In contrast, LongPhase, WhatsHap, and HapCUT2 generally achieved comparable phase-block NG50 within each sample, ranging from 0.49 Mb in HG001 to 0.85 Mb in HG005. Similar trends were observed on PacBio, where Margin maintained low switch error rates on HG001 and HG002 (0.0137% and 0.0133%), while LongPhase, WhatsHap, HapCUT2, and HiPhase achieved comparable phase-block NG50 values (0.268–0.275 Mb and 0.318–0.321 Mb, respectively).

Notably, on PacBio Sequel II, HG005 exhibited lower switch error rates (0.0007–0.0058%) but substantially shorter phase blocks (0.032–0.039 Mb) than HG002 in the corresponding comparison. This may reflect the more conservative GIAB v4.2.1 benchmark for HG005, which includes fewer highly complex genomic regions where phasing errors are concentrated. Overall, the relative performance of phasing methods was consistent across samples, although absolute error rates depended on the benchmark regions evaluated.

### Effects of assembly-derived variants on phasing performance

We evaluated the effects of assembly-derived variants on downstream phasing performance using hifiasm assemblies at 30× coverage (**Figure 6a** and **Supplementary Table 16**). Phased SNPs were obtained from the assemblies using dipcall and subsequently provided as inputs to read-based phasing methods. On PacBio datasets, hifiasm-derived SNPs yielded phasing accuracy broadly comparable to DeepVariant-derived SNPs, with LongPhase switch error rates of 0.0124–0.0138% versus 0.0106– 0.0130%, respectively. However, hifiasm-derived SNPs generally produced shorter phase blocks and lower read haplotagging recall, with more pronounced differences on ONT datasets. Relative to DeepVariant-derived SNPs, LongPhase phase-block NG50 on T2T-CHM13 decreased from 1.56 to 0.88 Mb on ONT 4 kHz and from 0.74 to 0.30 Mb on ONT 5 kHz, while smaller reductions were observed on PacBio Sequel II and Revio (Supplementary Table 16a).

The impact was particularly pronounced on ONT 5 kHz (**Figure 6c** and Supplementary Figure 1c). Compared with GIAB truth variants, hifiasm-derived SNPs recovered only 89.52% of benchmark heterozygous SNPs, with LongPhase NG50 decreasing from 0.75 to 0.30 Mb. The percentage of correctly phased SNPs declined from 97.90% to 88.24%, and read haplotagging recall decreased from 98.77% to 91.68% (**Supplementary Tables 5a** and **16a**). Although switch error rates were lower with hifiasm-derived SNPs (0.0203% versus 0.0298%), this reflected the absence of difficult-to-phase SNPs from the hifiasm call set: on the 1.95 million heterozygous SNPs present in both inputs, switch error rates were nearly identical (0.0186% versus 0.0190% for LongPhase; **Figure 6c**). These results indicate that lower switch error rates do not necessarily reflect more complete or accurate haplotype reconstruction^36^.

## Discussion

Haplotype phasing underpins long-read genomic analysis, yet its performance depends on multiple factors beyond the phasing algorithm itself. Using the near-complete HG002 Q100 benchmark, we systematically evaluated phasing accuracy, continuity, and read haplotagging across sequencing platforms, reference genomes, variant inputs, and genomic contexts. A central finding is that the value of complete reference genomes extends beyond improvements in genome-wide metrics to expanding the genomic regions accessible to haplotype reconstruction. Despite a modest average NG50 increase of 1.74%, T2T-CHM13 enabled phasing across previously unresolved 82–131-kb gaps, while improving phasing completeness across all 18 method–platform combinations at challenging medically relevant genes. These findings suggest that reference completeness provides a foundation for recovering haplotype information in previously inaccessible regions, with potential implications for haplotype-aware variant interpretation. However, fully realizing this potential will require advances in informative marker selection and phasing strategies, particularly in repetitive and structurally complex regions.

Although heterozygous SNPs remain the primary markers for long-read phasing, our results highlight the potential of additional genetic and epigenetic signals to improve phasing continuity, particularly in SNP-sparse regions. However, increased phasing errors following indel incorporation emphasize the importance of careful marker selection. In contrast, integrating ASM increased phase-block NG50 by 47–70% on ONT datasets, with increases in switch error rates, supporting ASM as a complementary phasing signal. Further improvements may be achieved through quality-aware ASM selection and weighting, considering haplotype-specific methylation contrast, modification-call confidence, and consistent read-level support. Such strategies could improve long-range phasing while minimizing erroneous haplotype connections.

Taken together, our findings highlight the need to move beyond evaluating individual phasing algorithms toward optimizing the entire haplotype reconstruction workflow. Despite phasing over 98% of benchmark heterozygous SNPs, only 62.40–76.90% of reads could be haplotagged, while differences in variant inputs reduced read haplotagging recall from 98.67% to 92.52% using the same phasing method. These results underscore that variant-level accuracy and phase-block continuity alone cannot fully capture downstream haplotype recovery^36^. Future advances should prioritize integrated, context-aware workflows that jointly optimize reference representation, variant quality, phasing accuracy, and read-level haplotype assignment to enable more reliable haplotype-resolved genomic analyses.

## Methods

### Selected variant phasing and read haplotagging methods

As shown in **Figure 1a**, we benchmarked five alignment-based phasing methods (WhatsHap, LongPhase, Margin, HapCUT2, and HiPhase) using their recommended settings on ONT and PacBio data, with HiPhase evaluated only on PacBio. Detailed software versions, parameters, and commands are provided in the **Supplementary Table 17** and **Supplementary Note “Command lines used”** section. All methods used heterozygous SNPs as primary phasing inputs, with optional indels, multi-allelic variants, and ASM incorporated where supported. Linked heterozygous variants were grouped into phase blocks, with their alleles assigned to two haplotypes and recorded using phase-set identifiers. Read haplotagging was subsequently performed using the WhatsHap or LongPhase haplotagging modules. For each read, haplotype support was evaluated from overlapping phased variants, using local realignment within flanking windows where applicable. Reads were then assigned to the best-supported haplotype within the corresponding phase block. Detailed evaluation procedures and metric definitions for phasing and read haplotagging are described in the **Methods “Benchmarking metrics design”** section below.

### Small variant calling methods

Accurate detection of heterozygous small variants, particularly SNPs, provides the fundamental input for reliable haplotype phasing. We evaluated three commonly used long-read small-variant callers, Clair3^10^, DeepVariant^11^, and LongcallD^32^, and additionally used the truth variants of each sample directly as an oracle input to assess phasing performance in the absence of variant-calling errors (**Figure 1a**). For truth-based phasing, we included all heterozygous SNPs from the phased truth sets within benchmark regions, regardless of read coverage. Rather than benchmarking the variant callers themselves, our primary aim was to assess the robustness of downstream phasing to differences in upstream variant inputs. All callers were run using their default settings and recommended pretrained models. For Clair3, ONT data were analyzed using the latest ONT-trained “r1041_e82_400bps_sup_v500“ and “r1041_e82_400bps_sup_v410” model for 5kHz and 4kHz data, respectively. PacBio data were processed using the platform-specific “hifi_sequel2” and “hifi_revio” models for Sequel II and Revio datasets, respectively. For DeepVariant, the corresponding pretrained “ONT_R104” and “PACBIO” models were used. DeepVariant does not provide separate pretrained models for 4kHz versus 5kHz ONT data or for Sequel II versus Revio HiFi data, and the same model was therefore applied within each sequencing technology. LongcallD was similarly run using its corresponding preset ‘ont’ or ‘hifi’ configurations. For all variant callers, we independently performed downstream variant phasing and read haplotagging using the corresponding phasing methods, ensuring a consistent evaluation across different variant callers.

### Sequencing datasets

Publicly available long-read whole-genome sequencing datasets from GIAB reference samples^37^ were used in this study. Detailed descriptions and sequencing statistics of the benchmark datasets are provided in **Supplementary Table 1**. For ONT sequencing, we analyzed two datasets generated using R10.4.1 nanopore chemistry, released through the ONT EPI2ME open data project (https://epi2me.nanoporetech.com/category/data-releases). The 2025.01 release (https://epi2me.nanoporetech.com/giab-2025.01) comprises seven GIAB samples (HG001–HG007), including both the Ashkenazi and Han Chinese trios. Each sample was sequenced on two PromethION flow cells using the Ligation Sequencing Kit V14 (SQK-LSK114), and the released data were basecalled using Dorado with the “dna_r10.4.1_e8.2_400bps_sup@v5.0.0” model. The earlier 2023.05 release (https://epi2me.nanoporetech.com/askenazi-kit14-2022-12) includes Ashkenazi trio and was generated on PromethION using the same R10.4.1/LSK114 sequencing configuration with the 4kHz acquisition and basecalled by Dorado “dna_r10.4.1_e8.2_400bps_sup@v4.1.0” model. These two releases were used to assess phasing performance across different ONT sequencing chemistries.

For PacBio HiFi sequencing^38^, we included datasets generated on both the Revio and Sequel II platforms. Revio HiFi data for HG001 and HG002 were obtained from the public PacBio Revio 2024Q4 release (https://downloads.pacbcloud.com/public/revio/2024Q4/WGS). Libraries were prepared using the SMRTbell prep kit 3.0 and sequenced on the PacBio Revio system with 24-h movies. For PacBio Sequel II HiFi data, all samples were obtained from the GIAB team. (https://ftp.ncbi.nlm.nih.gov/ReferenceSamples/giab/data). All sequencing reads from replicate runs were merged into a single BAM file and then downsampled to predefined coverage levels using “samtools view -s“^39^ with a fixed random seed to ensure reproducibility. The resulting datasets were further assessed with “mosdepth”^40^ to verify consistency of the achieved sequencing coverage across replicates and target coverages. A detailed description and statistics of our benchmarking dataset is provided in **Supplementary Table 1**.

### Read-level ground-truth haplotype assignment

To accurately evaluate read haplotagging performance, reliable ground-truth paternal or maternal haplotype labels are required for individual sequencing reads. We therefore established read-level truth assignments independently of the reference genome used for phasing by integrating three complementary approaches based on the paternal and maternal haplotype assemblies: alignment-based, k-mer-based, and variant-based assignment. First, alignment-based assignment was performed by aligning each read separately to the paternal and maternal assemblies using minimap2^41^. Reads were assigned to the haplotype with the higher alignment score when the difference between the two alignments exceeded a predefined threshold, (default 10), measuring the confidence uniqueness of read to the specific haplotypes. Second, k-mer-based assignment was performed using yak trio binning. Paternal- and maternal-specific k-mers (default length 31) were used to distinguish the two haplotypes, and each read was classified according to its supporting parental-specific k-mers. Assignments required at least three parent-specific k-mers, with at least 80% supporting one parent. Third, variant-based assignment was performed using informative heterozygous SNPs identified by aligning the paternal and maternal assemblies. We considered only reads with MAPQ ≥ 20 and alleles with base quality ≥ 20. For each read, we counted informative SNPs supporting the paternal or maternal haplotype. A confident assignment required at least five informative SNPs, at least 90% of which supported one parent.

The final parental truth label for each read was determined by majority voting across the three approaches, requiring at least two concordant assignments:

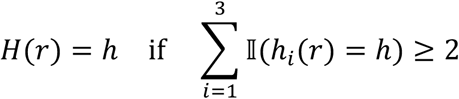

Here, *h* denotes the paternal or maternal haplotype, *h*_i_(*r*) denotes the haplotype label assigned to read *r* by approach *i*, and I(·) is the indicator function. Missing or ambiguous assignments contributed no vote. Reads without two concordant assignments were considered ambiguous and excluded from haplotagging accuracy evaluation (**Figure 5e** and **Supplementary Table 9**). Moreover, methylation-assisted read haplotagging was excluded from independent validation to avoid circularity arising from variant-based truth labels.

### Challenging medically relevant genes evaluation

We used the GIAB CMRG v1.00 benchmark^42^, comprising 273 challenging medically relevant genes. Because the T2T-CHM13 CMRG benchmark was available only for the v1.0 draft assembly, reads were realigned to T2T-CHM13 v1.0 with the same minimap2 settings. Genes were placed on this assembly using the GIAB GRCh38-equivalent regions of the v1.0 benchmark: 269 of the 273 genes had equivalent regions; *ESPN*, *FCGR2B*, *FCGR3A* and *IFITM3* did not. Benchmark heterozygous SNPs were used as phasing inputs. For gene-level phasing comparisons, we selected 224 genes with at least two benchmark heterozygous SNPs on each reference. Phasing performance was evaluated using the percentage of correctly phased genes, phasing completeness and switch-error counts. Read haplotagging recall was evaluated across all 269 mapped genes on reads with a primary alignment on both references, using the same consensus parental truth labels. For CMRG genes, a gene was considered correctly phased when all of its benchmark heterozygous SNPs were phased in a single phase block without switch or Hamming errors. We report the percentage of genes with at least two heterozygous SNPs that were correctly phased.

To control for differences in benchmark coverage between references, gene-level benchmark coverage was defined as the percentage of the gene interval overlapping the CMRG v1.00 benchmark regions of the corresponding reference:

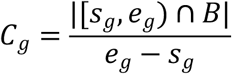

Here, *s_g_* and *e_g_* denote the start and end coordinates of gene *g*, *B* denotes the CMRG v1.00 benchmark regions of the corresponding reference, and | · | denotes interval length in bases. The comparison was repeated on the 203 of the 224 genes whose coverage differed by at most 1 percentage point between references (for T2T-CHM13, via its GRCh38-equivalent regions provided by CMRG dataset).

### Assembly-based workflow benchmarking

In addition to alignment-based phasing, we evaluated two assembly-based haplotype reconstruction methods, hifiasm^21, 22^ and Verkko^23, 24^. Unlike alignment-based methods, assembly-based approaches reconstruct haplotypes directly from sequencing reads. We included hifiasm and Verkko to assess whether reducing dependence on reference alignment and predefined heterozygous variants improves phasing, particularly in complex and off-reference regions.

For each dataset, hifiasm or Verkko was used to generate haplotype-resolved assemblies, from which HP1- and HP2-specific contigs were extracted. The two haplotype assemblies were then aligned to GRCh38 or T2T-CHM13v2.0, and dipcall^43^ was used to derive phased small variants (**Figure 6a**). These phased variants were also used for read haplotagging with the same downstream procedure. To compare assembly-based and alignment-based phasing on identical variants, the phasing of each trio assembly was compared with alignment-based phasing of benchmark SNPs at heterozygous SNPs phased by both, with identical positions and alleles; assembly switch errors were additionally counted within the phase blocks of the alignment-based method (**Supplementary Table 16c**). Beyond comparing alignment-based and assembly-based haplotype reconstruction, we also assessed how assembly-derived and reference-based variant calls affect downstream phasing performance. To this end, each alignment-based method was run on heterozygous SNPs from hifiasm assemblies without parental data and compared with the same method run on benchmark SNPs, at SNPs present in both inputs (**Figure 6c**).

### Reference genomes and truth variants

T2T-CHM13v2.0^44^ (https://github.com/marbl/CHM13) was used as the primary reference genome, with the GRCh38 reference^45^ included for comparison. The CMRG analysis used T2T-CHM13 v1.0 as described above. ONT and PacBio reads were aligned using minimap2, with modified-base MM/ML tags retained in ONT alignments for downstream methylation-aware analyses. For phasing evaluation, HG002 was assessed using the latest GIAB Q100 assembly-based phased truth set^29^. HG001 (NA12878) was evaluated using the Platinum Pedigree truth set^30^, which integrates sequencing and inheritance information from a multigenerational pedigree to provide high-confidence phased variants. For HG005, we derived phase information for GIAB v4.2.1 benchmark variants from the paternal and maternal haplotype assemblies generated using hifiasm-trio in HPRC2 (Human Pangenome Reference Consortium Phase 2)^46^, retaining confidently phasable variants for evaluation. Genomic-context analyses included challenging medically relevant genes v1.00(CMRG)^42^ (https://ftp-trace.ncbi.nlm.nih.gov/ReferenceSamples/giab/release/AshkenazimTrio/HG002_NA24385_son/CMRG_v1.00), together with GIAB genomic stratifications v3.6^33^ for T2T-CHM13 (https://ftp-trace.ncbi.nlm.nih.gov/ReferenceSamples/giab/release/genome-stratifications/v3.6/CHM13@all) and GRCh38 (https://ftp-trace.ncbi.nlm.nih.gov/ReferenceSamples/giab/release/genome-stratifications/v3.6/GRCh38@all), including newly additional coverage of CHM13-specific regions, including telomeres, MHC loci, expanded satellite and low-complexity regions. All evaluations were restricted to high-confidence benchmark BED regions. Genomic-context stratifications and CMRG, with all regions intersected with the corresponding benchmarkable high-confidence BED files.

### Phasing with additional variant types

#### Indel- and multi-allelic variant-assisted phasing

To assess the contribution of additional genetic variants, we compared three phasing inputs: heterozygous SNPs alone, SNPs plus heterozygous indels, and all heterozygous small variants, including multi-allelic variants (split into biallelic records). The same read alignments and phasing settings were used across configurations, with performance evaluated against the same benchmark heterozygous SNPs.

#### Allele-specific methylation-assisted phasing

We evaluated the contribution of ASM to phasing using MethPhaser^35^ and LongPhase^20^. MethPhaser extracts CpG methylation probabilities from MM and ML tags in read alignments and identifies ASM sites by comparing methylation signals between haplotypes using a Wilcoxon rank-sum test (P < 0.05). These informative sites are then used to assign previously untagged reads and connect adjacent phase blocks, requiring at least three supporting reads per haplotype and three informative votes per read. For LongPhase, we used its built-in “modcall” module (https://github.com/twolinin/longphase#modcall-command) to identify informative heterozygous 5mC sites directly from MM/ML-tagged alignments. Methylation probabilities above 0.80 and below 0.20 were classified as methylated and unmethylated, respectively, while intermediate-confidence calls were excluded. The resulting modification VCF was combined with heterozygous SNPs for LongPhase joint SNP–methylation phasing.

### Benchmarking metrics design

#### Phase-block NG50

As summarized in **Figure 1a**, phasing continuity was measured using phase-block NG50. Phase blocks were ranked by genomic span from longest to shortest, and NG50 was defined as the block length at which the cumulative phased span reached 50% of the total autosomal reference genome length. A higher NG50 indicates greater phasing continuity. Specifically, let *L*_1_ ≥ *L*_2_ ≥ … denote the phase-block spans sorted in descending order, and *G* the total length of the autosomal chromosome. NG50 was calculated as follows:

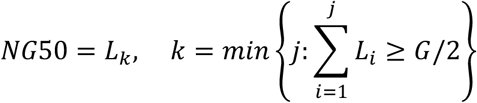

#### Switch and Hamming error

Phasing accuracy was evaluated by comparing the predicted phase of heterozygous variants with the corresponding phased truth set. Switch errors were defined as incorrect relative haplotype assignments between consecutive evaluable heterozygous SNPs within a phase block, with the error rate calculated as the number of switch errors divided by the total number of evaluable adjacent SNP pairs. Hamming errors were calculated as the minimum number of incorrectly phased SNPs within each block after considering both possible haplotype orientations, with the overall Hamming error rate defined as the total Hamming errors divided by the total number of evaluated phased SNPs.

#### Phasing completeness

Phasing completeness was defined as the proportion of benchmark heterozygous SNPs assigned to phase blocks containing at least two heterozygous SNPs. Unphased SNPs and singleton phase blocks were excluded from the numerator.

#### Correctly phased heterozygous SNPs

To assess the proportion of correctly phased SNPs, predicted haplotypes were compared with the corresponding phased truth set. Because HP1/HP2 assignments are arbitrary, the orientation of each phase block was adjusted to maximize agreement with the truth haplotypes. A SNP was considered correctly phased if its haplotype assignment matched the truth after orientation. The correctly phased SNP percentage was calculated as the number of correctly phased SNPs divided by the total number of benchmark heterozygous SNPs, with missed, unphased, and incorrectly phased SNPs counted as unsuccessful.

#### Haplotagged-read percentage

Read haplotagging completeness was measured as the proportion of aligned reads that could be assigned to either haplotype (HP1 or HP2). Reads without an informative haplotype assignment were treated as untagged. The untagged reads mainly come from two major categories: (i) reads that did not overlap any informative heterozygous variant, and (ii) reads for which the evidence supporting the two haplotypes was tied, preventing a confident HP assignment.

#### Read haplotagging recall and precision

The parental truth labels of individual reads were determined as described in the **Methods “Read-level ground-truth haplotype assignment”** section. After accounting for the arbitrary HP1/HP2 orientation within each phase block, a read was considered correctly haplotagged if its assigned haplotype matched its paternal or maternal truth label. Read haplotagging recall was calculated as the proportion of correctly assigned reads among reads with confident parental truth labels covering at least two benchmark heterozygous SNPs. Read haplotagging precision was calculated as the proportion of correctly assigned reads among haplotagged reads meeting the same criteria. Unhaplotagged reads and reads assigned to the wrong parent were counted as unsuccessful for recall, whereas precision considered only haplotagged reads.

Reads without confident parental truth labels or covering fewer than two benchmark heterozygous SNPs were excluded. For comparisons between references, both references were evaluated on the same reads: those with parental truth labels that carried at least two benchmark heterozygous SNPs on T2T-CHM13, assigned to strata by their T2T-CHM13 alignments. Reads that could not be evaluated on GRCh38 (outside its benchmark regions, with fewer than two benchmark heterozygous SNPs or aligned elsewhere) therefore counted as unsuccessful on GRCh38.

### Computational resource evaluation

Computational efficiency was evaluated at 30× coverage using HG002 alignments to T2T-CHM13 and GIAB truth variants as input. All phasing methods were benchmarked individually on the same computing node, with no concurrent benchmark runs. Wall-clock time included input VCF loading, phasing, and output VCF, while peak memory was measured as the maximum resident memory usage. LongPhase, Margin, and HiPhase support multithreading, whereas WhatsHap and HapCUT2 were restricted to a single-thread configuration. For runtime evaluation, all methods were run separately and configured to use one thread for phasing chromosome 20. Both CPU and wall-clock times were therefore recorded (**Supplementary Table 18**).

## Code availability

The long-read phasing benchmarking framework is open source and available at https://github.com/HKU-BAL/lr-phasing-benchmark under the BSD 3-Clause License. Users can run the workflow with predefined settings or provide their own sequencing datasets and genome assemblies, with customizable parameters for comprehensive phasing evaluation.

## Data availability

The 1) links to the reference genomes, sequence alignments, truth variants, benchmarking materials, and ONT and PacBio datasets, and 2) the benchmarked commands and parameters used in this study are available in the **Supplementary Notes**. All analysis output is available at http://www.bio8.cs.hku.hk/lr-phasing-benchmark/analysis_result.

## Acknowledgements

R.L. was supported by Hong Kong Research Grants Council GRF (17212626), Hong Kong Innovation and Technology Commission MHKTCFS (GHP/547/25GD), China NSFC Excellent Young Scientist Fund (32622025), and the URC fund at HKU.

## Author contributions

R.L. conceived the study. Z.Z. and D.T. designed the algorithms, implemented the benchmarking workflow and benchmarked the methods, and wrote the paper. D.T. and M.H. contributed to data preparation and computational analyses. D.T., M.H., Z.Q., X.G., J.Z., X.Y., and L.C. contributed to result validation and manuscript revision. All authors reviewed and approved the final manuscript.

