## Supplementary Figures and Tables for "Comprehensive assessment of haplotype phasing with long-read sequencing in the era of complete reference genomes"

### Supplementary Materials

### Supplementary Tables

**Supplementary Table 1. Summary of datasets used for benchmarking.**

| | | | | T2T-CHM13 | | GRCh38 | | Read length (kb) | | |
|---|---|---|---|---|---|---|---|---|---|---|
| Sample | Platform | Chemistry / instrument | Data source | Aligner | Coverage (×) | Aligner | Coverage (×) | Mean | Median | N50 |
| HG001 | ONT 5 kHz | R10.4.1 E8.2, 5 kHz | ONT EPI2ME Labs | – | – | minimap2 2.24 | 77.9 | 11.9 | 5.5 | 25.8 |
| | PacBio Sequel II | HiFi, Sequel II | GIAB | – | – | minimap2 2.24 | 29.0 | 10.0 | 10.0 | 10.0 |
| | PacBio Revio | HiFi, Revio | PacBio | – | – | minimap2 2.24 | 46.5 | 17.0 | 16.9 | 18.4 |
| HG002 | ONT 4 kHz | R10.4.1 E8.2, 4 kHz | ONT EPI2ME Labs | minimap2 2.31 | 68.8 | minimap2 2.24 | 69.2 | 17.1 | 12.2 | 30.1 |
| | ONT 5 kHz | R10.4.1 E8.2, 5 kHz | ONT EPI2ME Labs | minimap2 2.31 | 89.2 | minimap2 2.24 | 90.1 | 16.8 | 11.3 | 30.8 |
| | PacBio Sequel II | HiFi, Sequel II | GIAB | minimap2 2.31 | 53.0 | minimap2 2.24 | 53.1 | 14.2 | 13.2 | 13.6 |
| | PacBio Revio | HiFi, Revio | PacBio | minimap2 2.31 | 89.7 | minimap2 2.24 | 89.9 | 15.3 | 15.2 | 16.9 |
| HG005 | ONT 5 kHz | R10.4.1 E8.2, 5 kHz | ONT EPI2ME Labs | – | – | minimap2 2.24 | 54.5 | 14.5 | 10.6 | 24.6 |
| | PacBio Sequel II | HiFi, Sequel II | GIAB | – | – | minimap2 2.24 | 31.5 | 10.4 | 10.4 | 10.4 |

**Supplementary Table 2. Phasing performance using GIAB truth variants for different GIAB samples.**
[†]Read precision and recall measured against whatshap haplotag with the phased GIAB truth (no Q100 assembly for HG001).

(a) T2T-CHM13

| | | | Phasing | | | | Haplotagged (%) | | Reads (%) | |
|---|---|---|---|---|---|---|---|---|---|---|
| Platform | Sample | Phaser | Switch (%) | NG50 (Mb) | Phased (%) | Hamming (%) | Reads | Bases | Precision | Recall |
| ONT 4 kHz | HG002 | WhatsHap | 0.222 | 1.59 | 99.94 | 1.20 | 69.3 | 82.5 | 98.86 | 98.67 |
| | | LongPhase | 0.0416 | 1.62 | 98.72 | 1.15 | 69.1 | 82.3 | 98.78 | 98.53 |
| | | Margin | 0.0228 | 0.796 | 99.19 | 0.150 | 69.0 | 82.1 | 99.82 | 99.63 |
| | | HapCUT2 | 0.223 | 1.61 | 99.96 | 1.36 | 69.3 | 82.5 | 98.72 | 98.53 |
| ONT 5 kHz | HG002 | WhatsHap | 0.166 | 0.749 | 99.92 | 0.830 | 62.7 | 83.8 | 99.20 | 98.99 |
| | | LongPhase | 0.0298 | 0.753 | 98.71 | 0.823 | 62.6 | 83.5 | 99.06 | 98.77 |
| | | Margin | 0.0149 | 0.463 | 99.20 | 0.106 | 62.4 | 83.1 | 99.86 | 99.63 |
| | | HapCUT2 | 0.177 | 0.758 | 99.93 | 0.852 | 62.7 | 83.7 | 99.12 | 98.89 |
| PacBio Sequel II | HG002 | WhatsHap | 0.0986 | 0.214 | 99.74 | 0.201 | 76.6 | 76.9 | 99.81 | 99.66 |
| | | LongPhase | 0.0184 | 0.215 | 99.45 | 0.146 | 76.5 | 76.8 | 99.80 | 99.62 |
| | | Margin | 0.00920 | 0.170 | 99.04 | 0.0314 | 75.9 | 76.2 | 99.94 | 99.76 |
| | | HapCUT2 | 0.136 | 0.215 | 99.76 | 0.217 | 76.6 | 76.9 | 99.80 | 99.65 |
| | | HiPhase | 0.0336 | 0.213 | 99.29 | 0.131 | 76.5 | 76.8 | 99.85 | 99.68 |
| PacBio Revio | HG002 | WhatsHap | 0.0971 | 0.324 | 99.83 | 0.135 | 76.9 | 78.4 | 99.87 | 99.72 |
| | | LongPhase | 0.0171 | 0.324 | 99.54 | 0.187 | 76.8 | 78.3 | 99.75 | 99.56 |
| | | Margin | 0.00880 | 0.252 | 99.16 | 0.0472 | 76.3 | 77.8 | 99.91 | 99.75 |
| | | HapCUT2 | 0.115 | 0.324 | 99.85 | 0.237 | 76.9 | 78.4 | 99.77 | 99.62 |
| | | HiPhase | 0.0323 | 0.322 | 99.37 | 0.181 | 76.8 | 78.3 | 99.83 | 99.67 |

(b) GRCh38

| | | | Phasing | | | | Haplotagged (%) | | Reads (%) | |
|---|---|---|---|---|---|---|---|---|---|---|
| Platform | Sample | Phaser | Switch (%) | NG50 (Mb) | Phased (%) | Hamming (%) | Reads | Bases | Precision | Recall |
| ONT 4 kHz | HG002 | WhatsHap | 0.231 | 1.55 | 99.93 | 1.13 | 69.7 | 83.1 | 98.88 | 97.99 |
| | | LongPhase | 0.0424 | 1.58 | 98.65 | 1.56 | 69.5 | 82.8 | 98.37 | 97.41 |
| | | Margin | 0.0239 | 0.773 | 99.17 | 0.0686 | 69.4 | 82.6 | 99.92 | 99.01 |
| | | HapCUT2 | 0.230 | 1.57 | 99.96 | 1.43 | 69.7 | 83.1 | 98.57 | 97.68 |
| ONT 5 kHz | HG001[†] | WhatsHap | 0.162 | 0.488 | 99.74 | 0.359 | 57.0 | 79.6 | 99.61 | 98.79 |
| | | LongPhase | 0.138 | 0.497 | 98.81 | 0.596 | 56.9 | 79.4 | 99.38 | 98.29 |
| | | Margin | 0.0215 | 0.278 | 99.01 | 0.0598 | 56.5 | 78.7 | 99.91 | 98.26 |
| | | HapCUT2 | 0.225 | 0.492 | 99.76 | 0.646 | 57.0 | 79.6 | 99.36 | 98.53 |
| | HG002 | WhatsHap | 0.193 | 0.736 | 99.91 | 0.995 | 62.1 | 83.3 | 99.04 | 98.16 |
| | | LongPhase | 0.0318 | 0.742 | 98.65 | 0.826 | 61.9 | 83.0 | 99.15 | 98.19 |
| | | Margin | 0.0178 | 0.454 | 99.19 | 0.0904 | 61.7 | 82.6 | 99.90 | 98.99 |
| | | HapCUT2 | 0.201 | 0.747 | 99.93 | 1.07 | 62.1 | 83.3 | 98.95 | 98.06 |
| | HG005 | WhatsHap | 0.0382 | 0.854 | 99.97 | 0.245 | 65.0 | 79.9 | 99.71 | 99.59 |
| | | LongPhase | 0.0365 | 0.850 | 99.74 | 0.248 | 64.9 | 79.8 | 99.72 | 99.57 |
| | | Margin | 0.0260 | 0.404 | 99.88 | 0.0514 | 64.5 | 79.1 | 99.95 | 99.81 |
| | | HapCUT2 | 0.0455 | 0.858 | 99.97 | 0.216 | 65.0 | 79.9 | 99.78 | 99.66 |
| PacBio Sequel II | HG001[†] | WhatsHap | 0.113 | 0.0530 | 98.94 | 0.152 | 69.1 | 69.2 | 99.86 | 93.64 |
| | | LongPhase | 0.130 | 0.0530 | 98.56 | 0.171 | 69.1 | 69.1 | 99.86 | 93.55 |
| | | Margin | 0.0163 | 0.0460 | 98.35 | 0.0432 | 68.7 | 68.7 | 99.94 | 93.10 |
| | | HapCUT2 | 0.185 | 0.0530 | 98.84 | 0.276 | 69.1 | 69.2 | 99.74 | 93.51 |
| | HG002 | WhatsHap | 0.131 | 0.210 | 99.69 | 0.275 | 77.1 | 77.4 | 99.76 | 98.87 |
| | | LongPhase | 0.0308 | 0.215 | 99.07 | 0.218 | 77.0 | 77.3 | 99.79 | 98.85 |
| | | Margin | 0.0138 | 0.168 | 98.99 | 0.167 | 76.4 | 76.7 | 99.84 | 98.92 |
| | | HapCUT2 | 0.164 | 0.212 | 99.71 | 0.388 | 77.1 | 77.4 | 99.69 | 98.80 |
| | | HiPhase | 0.0392 | 0.212 | 99.27 | 0.151 | 77.0 | 77.3 | 99.86 | 98.96 |
| | HG005 | WhatsHap | 0.00210 | 0.0388 | 99.18 | 0.00450 | 66.5 | 66.5 | 99.99 | 99.83 |
| | | LongPhase | 0.00260 | 0.0389 | 98.97 | 0.0272 | 66.5 | 66.5 | 99.96 | 99.78 |
| | | Margin | 0.000700 | 0.0322 | 99.09 | 0.00260 | 66.0 | 66.1 | 99.99 | 99.82 |
| | | HapCUT2 | 0.00580 | 0.0387 | 99.18 | 0.0127 | 66.5 | 66.5 | 99.98 | 99.82 |
| PacBio Revio | HG001[†] | WhatsHap | 0.108 | 0.268 | 99.68 | 0.199 | 78.2 | 79.7 | 99.76 | 97.64 |
| | | LongPhase | 0.115 | 0.268 | 99.37 | 0.265 | 78.0 | 79.5 | 99.68 | 97.40 |
| | | Margin | 0.0137 | 0.207 | 99.00 | 0.0396 | 77.6 | 79.0 | 99.91 | 97.02 |
| | | HapCUT2 | 0.175 | 0.268 | 99.69 | 0.339 | 78.2 | 79.6 | 99.64 | 97.51 |
| | | HiPhase | 0.0354 | 0.275 | 99.27 | 0.0909 | 78.1 | 79.6 | 99.87 | 97.66 |
| | HG002 | WhatsHap | 0.138 | 0.318 | 99.79 | 0.338 | 77.4 | 78.9 | 99.74 | 98.88 |
| | | LongPhase | 0.0283 | 0.321 | 99.15 | 0.399 | 77.3 | 78.8 | 99.57 | 98.67 |
| | | Margin | 0.0133 | 0.248 | 99.12 | 0.0908 | 76.8 | 78.3 | 99.90 | 99.02 |
| | | HapCUT2 | 0.146 | 0.319 | 99.81 | 0.299 | 77.4 | 78.9 | 99.79 | 98.93 |
| | | HiPhase | 0.0390 | 0.319 | 99.34 | 0.142 | 77.3 | 78.8 | 99.89 | 99.02 |

**Supplementary Table 3. Phasing performance across different sequencing coverages.**

(a) Phasing performance at different coverages on T2T-CHM13

| | | Switch error rate (%) | | | | | NG50 (Mb) | | | | | Phased (%) | | | | |
|---|---|---|---|---|---|---|---|---|---|---|---|---|---|---|---|---|
| Platform | Phaser | 10× | 20× | 30× | 40× | 50× | 10× | 20× | 30× | 40× | 50× | 10× | 20× | 30× | 40× | 50× |
| ONT 4 kHz | WhatsHap | 0.237 | 0.219 | 0.222 | 0.219 | 0.216 | 0.703 | 1.25 | 1.59 | 1.83 | 2.02 | 99.82 | 99.92 | 99.94 | 99.94 | 99.95 |
| | LongPhase | 0.0968 | 0.0465 | 0.0416 | 0.0349 | 0.0316 | 0.705 | 1.26 | 1.62 | 1.83 | 2.03 | 98.51 | 98.72 | 98.72 | 98.66 | 98.59 |
| | Margin | 0.0343 | 0.0263 | 0.0228 | 0.0213 | 0.0216 | 0.170 | 0.547 | 0.796 | 0.966 | 1.03 | 97.86 | 99.15 | 99.19 | 99.20 | 99.12 |
| | HapCUT2 | 0.276 | 0.238 | 0.223 | 0.212 | 0.203 | 0.714 | 1.27 | 1.61 | 1.85 | 2.05 | 99.87 | 99.94 | 99.96 | 99.97 | 99.98 |
| ONT 5 kHz | WhatsHap | 0.197 | 0.173 | 0.166 | 0.164 | 0.160 | 0.441 | 0.647 | 0.749 | 0.811 | 0.876 | 99.78 | 99.89 | 99.92 | 99.93 | 99.93 |
| | LongPhase | 0.0964 | 0.0432 | 0.0298 | 0.0246 | 0.0213 | 0.441 | 0.646 | 0.753 | 0.813 | 0.874 | 98.35 | 98.73 | 98.71 | 98.68 | 98.60 |
| | Margin | 0.0243 | 0.0163 | 0.0149 | 0.0140 | 0.0142 | 0.112 | 0.363 | 0.463 | 0.526 | 0.519 | 96.83 | 99.11 | 99.20 | 99.22 | 99.06 |
| | HapCUT2 | 0.233 | 0.197 | 0.177 | 0.174 | 0.167 | 0.444 | 0.652 | 0.758 | 0.818 | 0.888 | 99.81 | 99.91 | 99.93 | 99.94 | 99.95 |
| PacBio Sequel II | WhatsHap | 0.105 | 0.0988 | 0.0986 | 0.0945 | 0.0965 | 0.150 | 0.192 | 0.214 | 0.233 | 0.244 | 99.60 | 99.71 | 99.74 | 99.77 | 99.78 |
| | LongPhase | 0.0334 | 0.0199 | 0.0184 | 0.0158 | 0.0150 | 0.150 | 0.193 | 0.215 | 0.234 | 0.246 | 99.30 | 99.43 | 99.45 | 99.46 | 99.44 |
| | Margin | 0.0125 | 0.00970 | 0.00920 | 0.00920 | 0.0115 | 0.0907 | 0.147 | 0.170 | 0.161 | 0.0937 | 98.14 | 98.97 | 99.04 | 98.60 | 94.56 |
| | HapCUT2 | 0.163 | 0.140 | 0.136 | 0.129 | 0.120 | 0.150 | 0.193 | 0.215 | 0.234 | 0.246 | 99.62 | 99.72 | 99.76 | 99.78 | 99.79 |
| | HiPhase | 0.0531 | 0.0386 | 0.0336 | 0.0330 | 0.0321 | 0.150 | 0.192 | 0.213 | 0.233 | 0.243 | 99.25 | 99.28 | 99.29 | 99.29 | 99.29 |
| PacBio Revio | WhatsHap | 0.101 | 0.0981 | 0.0971 | 0.0977 | 0.100 | 0.209 | 0.286 | 0.324 | 0.350 | 0.371 | 99.70 | 99.80 | 99.83 | 99.85 | 99.86 |
| | LongPhase | 0.0278 | 0.0188 | 0.0171 | 0.0165 | 0.0162 | 0.209 | 0.286 | 0.324 | 0.351 | 0.371 | 99.38 | 99.50 | 99.54 | 99.55 | 99.55 |
| | Margin | 0.0139 | 0.00900 | 0.00880 | 0.00950 | 0.0103 | 0.121 | 0.209 | 0.252 | 0.252 | 0.142 | 98.19 | 99.10 | 99.16 | 98.90 | 96.16 |
| | HapCUT2 | 0.140 | 0.121 | 0.115 | 0.111 | 0.107 | 0.208 | 0.287 | 0.324 | 0.352 | 0.372 | 99.72 | 99.82 | 99.85 | 99.86 | 99.87 |
| | HiPhase | 0.0516 | 0.0353 | 0.0323 | 0.0316 | 0.0310 | 0.208 | 0.286 | 0.322 | 0.347 | 0.370 | 99.33 | 99.37 | 99.37 | 99.37 | 99.36 |

(b) Phasing performance at different coverages on GRCh38

| | | Switch error rate (%) | | | | | NG50 (Mb) | | | | | Phased (%) | | | | |
|---|---|---|---|---|---|---|---|---|---|---|---|---|---|---|---|---|
| Platform | Phaser | 10× | 20× | 30× | 40× | 50× | 10× | 20× | 30× | 40× | 50× | 10× | 20× | 30× | 40× | 50× |
| ONT 4 kHz | WhatsHap | 0.252 | 0.231 | 0.231 | 0.236 | 0.236 | 0.694 | 1.22 | 1.55 | 1.78 | 1.97 | 99.82 | 99.91 | 99.93 | 99.94 | 99.95 |
| | LongPhase | 0.0940 | 0.0516 | 0.0424 | 0.0382 | 0.0364 | 0.703 | 1.22 | 1.58 | 1.83 | 2.03 | 98.49 | 98.69 | 98.65 | 98.59 | 98.52 |
| | Margin | 0.0360 | 0.0265 | 0.0239 | 0.0245 | 0.0255 | 0.168 | 0.537 | 0.773 | 0.934 | 1.02 | 97.82 | 99.13 | 99.17 | 99.18 | 99.11 |
| | HapCUT2 | 0.292 | 0.244 | 0.230 | 0.223 | 0.217 | 0.703 | 1.23 | 1.57 | 1.80 | 1.99 | 99.87 | 99.94 | 99.96 | 99.97 | 99.97 |
| ONT 5 kHz | WhatsHap | 0.218 | 0.201 | 0.193 | 0.190 | 0.188 | 0.434 | 0.633 | 0.736 | 0.798 | 0.855 | 99.77 | 99.89 | 99.91 | 99.93 | 99.94 |
| | LongPhase | 0.0965 | 0.0442 | 0.0318 | 0.0268 | 0.0237 | 0.433 | 0.634 | 0.742 | 0.807 | 0.861 | 98.33 | 98.70 | 98.65 | 98.62 | 98.57 |
| | Margin | 0.0279 | 0.0190 | 0.0178 | 0.0160 | 0.0164 | 0.109 | 0.358 | 0.454 | 0.520 | 0.519 | 96.79 | 99.11 | 99.19 | 99.21 | 99.07 |
| | HapCUT2 | 0.264 | 0.222 | 0.201 | 0.198 | 0.189 | 0.440 | 0.639 | 0.747 | 0.810 | 0.863 | 99.80 | 99.91 | 99.93 | 99.95 | 99.95 |
| PacBio Sequel II | WhatsHap | 0.133 | 0.130 | 0.131 | 0.130 | 0.131 | 0.147 | 0.190 | 0.210 | 0.227 | 0.238 | 99.54 | 99.66 | 99.69 | 99.72 | 99.74 |
| | LongPhase | 0.0587 | 0.0373 | 0.0308 | 0.0267 | 0.0264 | 0.149 | 0.193 | 0.215 | 0.233 | 0.244 | 99.02 | 99.11 | 99.07 | 99.09 | 99.06 |
| | Margin | 0.0165 | 0.0146 | 0.0138 | 0.0141 | 0.0176 | 0.0897 | 0.144 | 0.168 | 0.159 | 0.0934 | 98.09 | 98.93 | 98.99 | 98.56 | 94.58 |
| | HapCUT2 | 0.190 | 0.173 | 0.164 | 0.158 | 0.154 | 0.148 | 0.191 | 0.212 | 0.229 | 0.240 | 99.57 | 99.68 | 99.71 | 99.73 | 99.75 |
| | HiPhase | 0.0552 | 0.0422 | 0.0392 | 0.0366 | 0.0350 | 0.149 | 0.192 | 0.212 | 0.230 | 0.241 | 99.22 | 99.26 | 99.27 | 99.27 | 99.27 |
| PacBio Revio | WhatsHap | 0.131 | 0.134 | 0.138 | 0.137 | 0.134 | 0.205 | 0.281 | 0.318 | 0.345 | 0.366 | 99.64 | 99.75 | 99.79 | 99.81 | 99.82 |
| | LongPhase | 0.0565 | 0.0331 | 0.0283 | 0.0247 | 0.0235 | 0.206 | 0.283 | 0.321 | 0.348 | 0.370 | 99.02 | 99.15 | 99.15 | 99.14 | 99.11 |
| | Margin | 0.0175 | 0.0126 | 0.0133 | 0.0133 | 0.0147 | 0.120 | 0.206 | 0.248 | 0.249 | 0.141 | 98.16 | 99.05 | 99.12 | 98.88 | 96.11 |
| | HapCUT2 | 0.168 | 0.156 | 0.146 | 0.144 | 0.138 | 0.206 | 0.282 | 0.319 | 0.346 | 0.368 | 99.67 | 99.78 | 99.81 | 99.83 | 99.84 |
| | HiPhase | 0.0574 | 0.0451 | 0.0390 | 0.0360 | 0.0346 | 0.207 | 0.283 | 0.319 | 0.346 | 0.369 | 99.30 | 99.35 | 99.34 | 99.33 | 99.33 |

(c) Haplotagging performance at different coverages on T2T-CHM13

| | | Haplotagged reads (%) | | | | | Read recall (%) | | | | |
|---|---|---|---|---|---|---|---|---|---|---|---|
| Platform | Phaser | 10× | 20× | 30× | 40× | 50× | 10× | 20× | 30× | 40× | 50× |
| ONT 4 kHz | WhatsHap | 69.0 | 69.2 | 69.3 | 69.3 | 69.3 | 98.98 | 98.72 | 98.67 | 98.85 | 98.95 |
| | LongPhase | 68.7 | 69.0 | 69.1 | 69.1 | 69.1 | 98.58 | 98.35 | 98.53 | 98.55 | 98.65 |
| | Margin | 67.7 | 68.8 | 69.0 | 69.1 | 69.1 | 99.56 | 99.70 | 99.63 | 99.71 | 99.53 |
| | HapCUT2 | 69.0 | 69.2 | 69.3 | 69.3 | 69.3 | 98.91 | 98.67 | 98.53 | 98.89 | 99.09 |
| ONT 5 kHz | WhatsHap | 62.4 | 62.7 | 62.7 | 62.8 | 62.8 | 98.97 | 99.13 | 98.99 | 98.93 | 99.03 |
| | LongPhase | 62.2 | 62.5 | 62.6 | 62.6 | 62.6 | 98.81 | 98.83 | 98.77 | 98.71 | 98.90 |
| | Margin | 61.1 | 62.1 | 62.4 | 62.4 | 62.4 | 99.41 | 99.66 | 99.63 | 99.64 | 99.64 |
| | HapCUT2 | 62.4 | 62.6 | 62.7 | 62.8 | 62.8 | 99.01 | 99.05 | 98.89 | 98.73 | 98.97 |
| PacBio Sequel II | WhatsHap | 75.7 | 76.3 | 76.6 | 76.7 | 76.9 | 99.63 | 99.64 | 99.66 | 99.64 | 99.67 |
| | LongPhase | 75.6 | 76.3 | 76.5 | 76.7 | 76.8 | 99.53 | 99.67 | 99.62 | 99.66 | 99.65 |
| | Margin | 74.4 | 75.5 | 75.9 | 75.9 | 75.6 | 99.62 | 99.72 | 99.76 | 99.74 | 99.59 |
| | HapCUT2 | 75.7 | 76.3 | 76.6 | 76.7 | 76.9 | 99.55 | 99.61 | 99.65 | 99.63 | 99.59 |
| | HiPhase | 75.6 | 76.2 | 76.5 | 76.6 | 76.8 | 99.61 | 99.68 | 99.68 | 99.66 | 99.67 |
| PacBio Revio | WhatsHap | 76.1 | 76.7 | 76.9 | 77.0 | 77.1 | 99.65 | 99.68 | 99.72 | 99.68 | 99.69 |
| | LongPhase | 76.0 | 76.5 | 76.8 | 76.9 | 77.0 | 99.45 | 99.47 | 99.56 | 99.56 | 99.53 |
| | Margin | 74.9 | 76.0 | 76.3 | 76.4 | 76.4 | 99.69 | 99.76 | 99.75 | 99.77 | 99.69 |
| | HapCUT2 | 76.1 | 76.6 | 76.9 | 77.0 | 77.1 | 99.64 | 99.62 | 99.62 | 99.59 | 99.57 |
| | HiPhase | 76.0 | 76.6 | 76.8 | 76.9 | 77.0 | 99.67 | 99.64 | 99.67 | 99.66 | 99.60 |

(d) Haplotagging performance at different coverages on GRCh38

| | | Haplotagged reads (%) | | | | | Read recall (%) | | | | |
|---|---|---|---|---|---|---|---|---|---|---|---|
| Platform | Phaser | 10× | 20× | 30× | 40× | 50× | 10× | 20× | 30× | 40× | 50× |
| ONT 4 kHz | WhatsHap | 69.4 | 69.6 | 69.7 | 69.7 | 69.7 | 98.33 | 98.01 | 97.99 | 98.18 | 97.97 |
| | LongPhase | 69.2 | 69.4 | 69.5 | 69.5 | 69.5 | 97.82 | 97.76 | 97.41 | 97.78 | 97.40 |
| | Margin | 68.1 | 69.2 | 69.4 | 69.5 | 69.5 | 98.85 | 98.94 | 99.01 | 99.03 | 99.05 |
| | HapCUT2 | 69.4 | 69.6 | 69.7 | 69.7 | 69.7 | 98.27 | 97.91 | 97.68 | 98.02 | 97.97 |
| ONT 5 kHz | WhatsHap | 61.8 | 62.0 | 62.1 | 62.1 | 62.1 | 98.37 | 98.25 | 98.16 | 98.08 | 98.19 |
| | LongPhase | 61.6 | 61.8 | 61.9 | 61.9 | 61.9 | 98.23 | 97.98 | 98.19 | 98.18 | 98.25 |
| | Margin | 60.4 | 61.5 | 61.7 | 61.8 | 61.8 | 98.71 | 98.92 | 98.99 | 98.99 | 99.00 |
| | HapCUT2 | 61.8 | 62.0 | 62.1 | 62.1 | 62.1 | 98.26 | 98.18 | 98.06 | 97.77 | 98.08 |
| PacBio Sequel II | WhatsHap | 76.2 | 76.9 | 77.1 | 77.3 | 77.4 | 98.88 | 98.90 | 98.87 | 98.96 | 98.93 |
| | LongPhase | 76.1 | 76.8 | 77.0 | 77.2 | 77.3 | 98.79 | 98.85 | 98.85 | 98.83 | 98.80 |
| | Margin | 74.9 | 76.0 | 76.4 | 76.4 | 76.2 | 98.89 | 99.00 | 98.92 | 99.00 | 98.88 |
| | HapCUT2 | 76.2 | 76.9 | 77.1 | 77.3 | 77.4 | 98.77 | 98.79 | 98.80 | 98.86 | 98.86 |
| | HiPhase | 76.2 | 76.8 | 77.0 | 77.2 | 77.3 | 98.94 | 99.03 | 98.96 | 98.93 | 98.97 |
| PacBio Revio | WhatsHap | 76.6 | 77.2 | 77.4 | 77.5 | 77.6 | 98.99 | 98.90 | 98.88 | 98.96 | 98.90 |
| | LongPhase | 76.5 | 77.1 | 77.3 | 77.4 | 77.5 | 98.79 | 98.73 | 98.67 | 98.70 | 98.67 |
| | Margin | 75.4 | 76.5 | 76.8 | 77.0 | 76.9 | 98.95 | 99.05 | 99.02 | 99.01 | 98.99 |
| | HapCUT2 | 76.6 | 77.2 | 77.4 | 77.5 | 77.6 | 98.92 | 98.88 | 98.93 | 98.86 | 98.82 |
| | HiPhase | 76.6 | 77.1 | 77.3 | 77.4 | 77.5 | 98.99 | 98.96 | 99.02 | 99.02 | 99.02 |

**Supplementary Table 4. Phasing performance comparison between T2T-CHM13 and GRCh38.**
T2T/GR, ratio of T2T-CHM13 to GRCh38.

| | | Switch error rate (%) | | NG50 (Mb) | | | Phased (%) | | | Read recall (%) | | |
|---|---|---|---|---|---|---|---|---|---|---|---|---|
| Platform | Phaser | T2T | GRCh38 | T2T | GRCh38 | T2T/GR | T2T | GRCh38 | T2T/GR | T2T | GRCh38 | T2T/GR |
| ONT 4 kHz | WhatsHap | 0.222 | 0.231 | 1.59 | 1.55 | 1.03 | 99.94 | 99.93 | 1.00 | 98.67 | 97.99 | 1.01 |
| | LongPhase | 0.0416 | 0.0424 | 1.62 | 1.58 | 1.02 | 98.72 | 98.65 | 1.00 | 98.53 | 97.41 | 1.01 |
| | Margin | 0.0228 | 0.0239 | 0.796 | 0.773 | 1.03 | 99.19 | 99.17 | 1.00 | 99.63 | 99.01 | 1.01 |
| | HapCUT2 | 0.223 | 0.230 | 1.61 | 1.57 | 1.03 | 99.96 | 99.96 | 1.00 | 98.53 | 97.68 | 1.01 |
| ONT 5 kHz | WhatsHap | 0.166 | 0.193 | 0.749 | 0.736 | 1.02 | 99.92 | 99.91 | 1.00 | 98.99 | 98.16 | 1.01 |
| | LongPhase | 0.0298 | 0.0318 | 0.753 | 0.742 | 1.01 | 98.71 | 98.65 | 1.00 | 98.77 | 98.19 | 1.01 |
| | Margin | 0.0149 | 0.0178 | 0.463 | 0.454 | 1.02 | 99.20 | 99.19 | 1.00 | 99.63 | 98.99 | 1.01 |
| | HapCUT2 | 0.177 | 0.201 | 0.758 | 0.747 | 1.02 | 99.93 | 99.93 | 1.00 | 98.89 | 98.06 | 1.01 |
| PacBio Sequel II | WhatsHap | 0.0986 | 0.131 | 0.214 | 0.210 | 1.02 | 99.74 | 99.69 | 1.00 | 99.66 | 98.87 | 1.01 |
| | LongPhase | 0.0184 | 0.0308 | 0.215 | 0.215 | 1.00 | 99.45 | 99.07 | 1.00 | 99.62 | 98.85 | 1.01 |
| | Margin | 0.00920 | 0.0138 | 0.170 | 0.168 | 1.01 | 99.04 | 98.99 | 1.00 | 99.76 | 98.92 | 1.01 |
| | HapCUT2 | 0.136 | 0.164 | 0.215 | 0.212 | 1.01 | 99.76 | 99.71 | 1.00 | 99.65 | 98.80 | 1.01 |
| | HiPhase | 0.0336 | 0.0392 | 0.213 | 0.212 | 1.00 | 99.29 | 99.27 | 1.00 | 99.68 | 98.96 | 1.01 |
| PacBio Revio | WhatsHap | 0.0971 | 0.138 | 0.324 | 0.318 | 1.02 | 99.83 | 99.79 | 1.00 | 99.72 | 98.88 | 1.01 |
| | LongPhase | 0.0171 | 0.0283 | 0.324 | 0.321 | 1.01 | 99.54 | 99.15 | 1.00 | 99.56 | 98.67 | 1.01 |
| | Margin | 0.00880 | 0.0133 | 0.252 | 0.248 | 1.02 | 99.16 | 99.12 | 1.00 | 99.75 | 99.02 | 1.01 |
| | HapCUT2 | 0.115 | 0.146 | 0.324 | 0.319 | 1.02 | 99.85 | 99.81 | 1.00 | 99.62 | 98.93 | 1.01 |
| | HiPhase | 0.0323 | 0.0390 | 0.322 | 0.319 | 1.01 | 99.37 | 99.34 | 1.00 | 99.67 | 99.02 | 1.01 |

**Supplementary Table 5. Effects of different variant callers on phasing and read haplotagging performance.**

(a) T2T-CHM13

| | | | Het SNPs (%) | | Haplotagged (%) | | Reads (%) | |
|---|---|---|---|---|---|---|---|---|
| Platform | Input | Phaser | Called | Correct | Reads | Bases | Precision | Recall |
| ONT 4 kHz | GIAB truth | WhatsHap | 100.00 | 98.73 | 69.3 | 82.5 | 98.86 | 98.67 |
| | | LongPhase | 100.00 | 97.59 | 69.1 | 82.3 | 98.78 | 98.53 |
| | | Margin | 100.00 | 99.04 | 69.0 | 82.1 | 99.82 | 99.63 |
| | | HapCUT2 | 100.00 | 98.60 | 69.3 | 82.5 | 98.72 | 98.53 |
| | Clair3 | WhatsHap | 96.44 | 95.66 | 67.9 | 81.1 | 99.14 | 98.56 |
| | | LongPhase | 96.44 | 95.04 | 67.8 | 81.0 | 98.92 | 98.29 |
| | | Margin | 96.44 | 96.16 | 67.6 | 80.6 | 99.81 | 99.17 |
| | | HapCUT2 | 96.44 | 95.62 | 67.9 | 81.1 | 99.10 | 98.52 |
| | DeepVariant | WhatsHap | 98.37 | 97.06 | 69.2 | 82.4 | 98.55 | 98.36 |
| | | LongPhase | 98.37 | 96.43 | 69.0 | 82.3 | 98.45 | 98.21 |
| | | Margin | 98.37 | 98.03 | 68.9 | 82.0 | 99.79 | 99.58 |
| | | HapCUT2 | 98.37 | 96.97 | 69.2 | 82.4 | 98.51 | 98.32 |
| | longcallD | WhatsHap | 98.29 | 91.86 | 69.8 | 83.2 | 92.73 | 92.52 |
| | | LongPhase | 98.29 | 92.80 | 69.2 | 82.5 | 94.86 | 94.52 |
| | | Margin | 98.29 | 97.56 | 69.2 | 82.3 | 99.37 | 99.15 |
| | | HapCUT2 | 98.29 | 91.86 | 69.8 | 83.1 | 92.92 | 92.70 |
| | hifiasm | WhatsHap | 96.99 | 96.11 | 66.7 | 79.4 | 99.14 | 97.33 |
| | | LongPhase | 96.99 | 95.75 | 66.6 | 79.3 | 99.55 | 97.69 |
| | | Margin | 96.99 | 96.44 | 66.5 | 79.1 | 99.90 | 98.05 |
| | | HapCUT2 | 96.99 | 96.47 | 66.7 | 79.4 | 99.54 | 97.72 |
| | hifiasm trio | WhatsHap | 97.45 | 96.87 | 67.0 | 79.7 | 99.41 | 97.96 |
| | | LongPhase | 97.45 | 96.20 | 66.9 | 79.6 | 99.53 | 98.04 |
| | | Margin | 97.45 | 96.90 | 66.8 | 79.4 | 99.90 | 98.42 |
| | | HapCUT2 | 97.45 | 97.13 | 67.0 | 79.7 | 99.71 | 98.25 |
| ONT 5 kHz | GIAB truth | WhatsHap | 100.00 | 99.09 | 62.7 | 83.8 | 99.20 | 98.99 |
| | | LongPhase | 100.00 | 97.90 | 62.6 | 83.5 | 99.06 | 98.77 |
| | | Margin | 100.00 | 99.10 | 62.4 | 83.1 | 99.86 | 99.63 |
| | | HapCUT2 | 100.00 | 99.08 | 62.7 | 83.7 | 99.12 | 98.89 |
| | Clair3 | WhatsHap | 97.90 | 96.83 | 62.3 | 83.1 | 98.84 | 98.37 |
| | | LongPhase | 97.90 | 96.60 | 62.0 | 82.8 | 99.17 | 98.59 |
| | | Margin | 97.90 | 97.41 | 61.8 | 82.3 | 99.68 | 99.15 |
| | | HapCUT2 | 97.90 | 96.68 | 62.2 | 83.1 | 98.64 | 98.16 |
| | DeepVariant | WhatsHap | 98.49 | 97.61 | 62.7 | 83.8 | 99.07 | 98.84 |
| | | LongPhase | 98.49 | 97.27 | 62.6 | 83.6 | 99.25 | 98.94 |
| | | Margin | 98.49 | 98.01 | 62.3 | 83.1 | 99.72 | 99.47 |
| | | HapCUT2 | 98.49 | 97.33 | 62.7 | 83.7 | 98.76 | 98.52 |

Supplementary Table 5a (continued)

| | | | Het SNPs (%) | | Haplotagged (%) | | Reads (%) | |
|---|---|---|---|---|---|---|---|---|
| Platform | Input | Phaser | Called | Correct | Reads | Bases | Precision | Recall |
| | longcallD | WhatsHap | 98.22 | 94.27 | 63.3 | 84.7 | 95.64 | 95.37 |
| | | LongPhase | 98.22 | 94.92 | 62.7 | 83.9 | 97.10 | 96.64 |
| | | Margin | 98.22 | 97.43 | 62.5 | 83.4 | 99.43 | 99.14 |
| | | HapCUT2 | 98.22 | 93.97 | 63.3 | 84.6 | 95.26 | 94.99 |
| | hifiasm | WhatsHap | 89.52 | 89.09 | 56.0 | 74.6 | 99.53 | 91.81 |
| | | LongPhase | 89.52 | 88.24 | 55.8 | 74.4 | 99.48 | 91.68 |
| | | Margin | 89.52 | 88.97 | 55.8 | 74.3 | 99.93 | 92.14 |
| | | HapCUT2 | 89.52 | 89.07 | 56.0 | 74.6 | 99.49 | 91.77 |
| PacBio Sequel II | GIAB truth | WhatsHap | 100.00 | 99.54 | 76.6 | 76.9 | 99.81 | 99.66 |
| | | LongPhase | 100.00 | 99.31 | 76.5 | 76.8 | 99.80 | 99.62 |
| | | Margin | 100.00 | 99.01 | 75.9 | 76.2 | 99.94 | 99.76 |
| | | HapCUT2 | 100.00 | 99.54 | 76.6 | 76.9 | 99.80 | 99.65 |
| | | HiPhase | 100.00 | 99.16 | 76.5 | 76.8 | 99.85 | 99.68 |
| | Clair3 | WhatsHap | 99.44 | 98.98 | 76.8 | 77.1 | 99.69 | 99.52 |
| | | LongPhase | 99.44 | 98.82 | 76.6 | 77.0 | 99.72 | 99.51 |
| | | Margin | 99.44 | 98.61 | 76.0 | 76.3 | 99.77 | 99.58 |
| | | HapCUT2 | 99.44 | 98.87 | 76.7 | 77.1 | 99.60 | 99.42 |
| | | HiPhase | 99.44 | 98.63 | 76.6 | 76.9 | 99.71 | 99.53 |
| | DeepVariant | WhatsHap | 99.44 | 99.03 | 76.7 | 77.0 | 99.75 | 99.59 |
| | | LongPhase | 99.44 | 98.85 | 76.6 | 76.9 | 99.76 | 99.55 |
| | | Margin | 99.44 | 98.71 | 76.0 | 76.3 | 99.89 | 99.70 |
| | | HapCUT2 | 99.44 | 98.95 | 76.7 | 77.0 | 99.66 | 99.49 |
| | | HiPhase | 99.44 | 98.72 | 76.6 | 76.9 | 99.79 | 99.61 |
| | longcallD | WhatsHap | 98.79 | 98.19 | 76.8 | 77.1 | 99.53 | 99.33 |
| | | LongPhase | 98.79 | 98.11 | 76.6 | 76.9 | 99.63 | 99.39 |
| | | Margin | 98.79 | 98.23 | 76.0 | 76.3 | 99.90 | 99.69 |
| | | HapCUT2 | 98.79 | 98.09 | 76.8 | 77.1 | 99.40 | 99.20 |
| | | HiPhase | 98.79 | 98.07 | 76.6 | 76.9 | 99.72 | 99.51 |
| | hifiasm | WhatsHap | 98.91 | 98.51 | 75.8 | 76.1 | 99.87 | 99.28 |
| | | LongPhase | 98.91 | 98.29 | 75.7 | 76.0 | 99.84 | 99.23 |
| | | Margin | 98.91 | 98.05 | 75.1 | 75.4 | 99.95 | 99.33 |
| | | HapCUT2 | 98.91 | 98.51 | 75.8 | 76.1 | 99.88 | 99.28 |
| | | HiPhase | 98.91 | 98.18 | 75.7 | 76.0 | 99.91 | 99.31 |
| | hifiasm trio | WhatsHap | 98.98 | 98.55 | 75.8 | 76.1 | 99.85 | 99.27 |
| | | LongPhase | 98.98 | 98.35 | 75.7 | 76.0 | 99.83 | 99.23 |
| | | Margin | 98.98 | 98.10 | 75.1 | 75.4 | 99.94 | 99.33 |
| | | HapCUT2 | 98.98 | 98.55 | 75.8 | 76.1 | 99.84 | 99.26 |
| | | HiPhase | 98.98 | 98.25 | 75.7 | 76.0 | 99.91 | 99.32 |
| | Verkko trio | WhatsHap | 96.80 | 96.46 | 71.9 | 72.2 | 99.85 | 96.29 |
| | | LongPhase | 96.80 | 96.27 | 71.8 | 72.1 | 99.86 | 96.27 |
| | | Margin | 96.80 | 96.01 | 71.4 | 71.6 | 99.94 | 96.36 |
| | | HapCUT2 | 96.80 | 96.44 | 71.9 | 72.2 | 99.83 | 96.27 |
| | | HiPhase | 96.80 | 96.17 | 71.8 | 72.1 | 99.93 | 96.35 |
| PacBio Revio | GIAB truth | WhatsHap | 100.00 | 99.69 | 76.9 | 78.4 | 99.87 | 99.72 |
| | | LongPhase | 100.00 | 99.35 | 76.8 | 78.3 | 99.75 | 99.56 |
| | | Margin | 100.00 | 99.11 | 76.3 | 77.8 | 99.91 | 99.75 |
| | | HapCUT2 | 100.00 | 99.61 | 76.9 | 78.4 | 99.77 | 99.62 |
| | | HiPhase | 100.00 | 99.19 | 76.8 | 78.3 | 99.83 | 99.67 |
| | Clair3 | WhatsHap | 98.56 | 98.25 | 76.8 | 78.4 | 99.75 | 99.56 |
| | | LongPhase | 98.56 | 98.09 | 76.7 | 78.3 | 99.73 | 99.50 |
| | | Margin | 98.56 | 97.96 | 76.3 | 77.7 | 99.84 | 99.62 |
| | | HapCUT2 | 98.56 | 98.05 | 76.8 | 78.4 | 99.55 | 99.35 |
| | | HiPhase | 98.56 | 97.81 | 76.7 | 78.2 | 99.68 | 99.47 |
| | DeepVariant | WhatsHap | 99.43 | 98.96 | 77.0 | 78.5 | 99.64 | 99.48 |
| | | LongPhase | 99.43 | 98.86 | 76.8 | 78.3 | 99.69 | 99.48 |
| | | Margin | 99.43 | 98.80 | 76.4 | 77.8 | 99.89 | 99.71 |
| | | HapCUT2 | 99.43 | 98.75 | 77.0 | 78.5 | 99.43 | 99.27 |
| | | HiPhase | 99.43 | 98.79 | 76.8 | 78.3 | 99.83 | 99.65 |
| | longcallD | WhatsHap | 98.76 | 98.21 | 77.1 | 78.6 | 99.42 | 99.22 |
| | | LongPhase | 98.76 | 98.12 | 76.9 | 78.4 | 99.55 | 99.30 |
| | | Margin | 98.76 | 98.29 | 76.4 | 77.8 | 99.89 | 99.68 |
| | | HapCUT2 | 98.76 | 98.00 | 77.1 | 78.6 | 99.20 | 99.00 |
| | | HiPhase | 98.76 | 98.23 | 76.9 | 78.4 | 99.83 | 99.63 |

Supplementary Table 5a (continued)

| | | | Het SNPs (%) | | Haplotagged (%) | | Reads (%) | |
|---|---|---|---|---|---|---|---|---|
| Platform | Input | Phaser | Called | Correct | Reads | Bases | Precision | Recall |
| | hifiasm | WhatsHap | 98.76 | 98.49 | 76.0 | 77.5 | 99.89 | 99.26 |
| | | LongPhase | 98.76 | 98.19 | 75.9 | 77.4 | 99.82 | 99.15 |
| | | Margin | 98.76 | 98.00 | 75.5 | 77.0 | 99.95 | 99.30 |
| | | HapCUT2 | 98.76 | 98.43 | 76.0 | 77.5 | 99.83 | 99.19 |
| | | HiPhase | 98.76 | 98.10 | 76.0 | 77.5 | 99.91 | 99.27 |
| | hifiasm trio | WhatsHap | 98.85 | 98.59 | 76.1 | 77.6 | 99.90 | 99.30 |
| | | LongPhase | 98.85 | 98.28 | 76.0 | 77.5 | 99.83 | 99.19 |
| | | Margin | 98.85 | 98.10 | 75.6 | 77.0 | 99.95 | 99.33 |
| | | HapCUT2 | 98.85 | 98.54 | 76.1 | 77.6 | 99.85 | 99.25 |
| | | HiPhase | 98.85 | 98.20 | 76.0 | 77.5 | 99.92 | 99.31 |
| | Verkko trio | WhatsHap | 97.46 | 97.06 | 74.2 | 75.6 | 99.73 | 97.56 |
| | | LongPhase | 97.46 | 96.88 | 74.1 | 75.4 | 99.75 | 97.53 |
| | | Margin | 97.46 | 96.73 | 73.7 | 75.0 | 99.94 | 97.74 |
| | | HapCUT2 | 97.46 | 97.03 | 74.2 | 75.6 | 99.70 | 97.52 |
| | | HiPhase | 97.46 | 96.81 | 74.1 | 75.5 | 99.89 | 97.70 |

(b) GRCh38

| | | | Het SNPs (%) | | Haplotagged (%) | | Reads (%) | |
|---|---|---|---|---|---|---|---|---|
| Platform | Input | Phaser | Called | Correct | Reads | Bases | Precision | Recall |
| ONT 4 kHz | GIAB truth | WhatsHap | 100.00 | 98.80 | 69.7 | 83.1 | 98.88 | 97.99 |
| | | LongPhase | 100.00 | 97.11 | 69.5 | 82.8 | 98.37 | 97.41 |
| | | Margin | 100.00 | 99.10 | 69.4 | 82.6 | 99.92 | 99.01 |
| | | HapCUT2 | 100.00 | 98.53 | 69.7 | 83.1 | 98.57 | 97.68 |
| | Clair3 | WhatsHap | 97.83 | 97.20 | 69.4 | 82.9 | 99.28 | 98.33 |
| | | LongPhase | 97.83 | 96.48 | 69.3 | 82.7 | 99.00 | 98.00 |
| | | Margin | 97.83 | 97.50 | 69.1 | 82.4 | 99.79 | 98.81 |
| | | HapCUT2 | 97.83 | 96.98 | 69.4 | 82.9 | 99.07 | 98.12 |
| | DeepVariant | WhatsHap | 98.39 | 97.36 | 69.6 | 83.0 | 98.87 | 97.98 |
| | | LongPhase | 98.39 | 96.86 | 69.4 | 82.8 | 98.85 | 97.91 |
| | | Margin | 98.39 | 97.99 | 69.3 | 82.5 | 99.75 | 98.83 |
| | | HapCUT2 | 98.39 | 97.43 | 69.6 | 83.0 | 99.01 | 98.12 |
| | longcallD | WhatsHap | 98.33 | 91.93 | 70.3 | 83.9 | 92.96 | 92.09 |
| | | LongPhase | 98.33 | 92.61 | 69.6 | 83.0 | 94.52 | 93.51 |
| | | Margin | 98.33 | 97.52 | 69.6 | 83.0 | 99.37 | 98.45 |
| | | HapCUT2 | 98.33 | 90.92 | 70.3 | 83.8 | 91.91 | 91.05 |
| | hifiasm | WhatsHap | 97.11 | 96.37 | 67.1 | 80.0 | 99.28 | 96.81 |
| | | LongPhase | 97.11 | 95.79 | 67.0 | 79.8 | 99.55 | 97.02 |
| | | Margin | 97.11 | 96.56 | 66.9 | 79.6 | 99.93 | 97.41 |
| | | HapCUT2 | 97.11 | 96.49 | 67.1 | 80.0 | 99.43 | 96.95 |
| | hifiasm trio | WhatsHap | 97.58 | 96.98 | 67.4 | 80.3 | 99.41 | 97.30 |
| | | LongPhase | 97.58 | 96.29 | 67.3 | 80.1 | 99.58 | 97.41 |
| | | Margin | 97.58 | 97.02 | 67.2 | 79.9 | 99.93 | 97.78 |
| | | HapCUT2 | 97.58 | 97.14 | 67.4 | 80.2 | 99.61 | 97.49 |
| ONT 5 kHz | GIAB truth | WhatsHap | 100.00 | 98.92 | 62.1 | 83.3 | 99.04 | 98.16 |
| | | LongPhase | 100.00 | 97.83 | 61.9 | 83.0 | 99.15 | 98.19 |
| | | Margin | 100.00 | 99.10 | 61.7 | 82.6 | 99.90 | 98.99 |
| | | HapCUT2 | 100.00 | 98.86 | 62.1 | 83.3 | 98.95 | 98.06 |
| | Clair3 | WhatsHap | 98.46 | 97.44 | 62.3 | 83.6 | 98.78 | 97.89 |
| | | LongPhase | 98.46 | 96.99 | 62.0 | 83.3 | 98.95 | 97.97 |
| | | Margin | 98.46 | 97.99 | 61.8 | 82.8 | 99.72 | 98.79 |
| | | HapCUT2 | 98.46 | 97.21 | 62.2 | 83.6 | 98.57 | 97.67 |
| | DeepVariant | WhatsHap | 98.54 | 97.65 | 62.1 | 83.3 | 99.09 | 98.19 |
| | | LongPhase | 98.54 | 97.40 | 61.9 | 83.1 | 99.39 | 98.42 |
| | | Margin | 98.54 | 98.11 | 61.7 | 82.6 | 99.79 | 98.86 |
| | | HapCUT2 | 98.54 | 97.70 | 62.0 | 83.3 | 99.09 | 98.19 |
| | longcallD | WhatsHap | 98.30 | 94.13 | 62.8 | 84.4 | 95.33 | 94.43 |
| | | LongPhase | 98.30 | 94.36 | 62.1 | 83.5 | 96.63 | 95.51 |
| | | Margin | 98.30 | 97.44 | 61.9 | 83.0 | 99.35 | 98.40 |
| | | HapCUT2 | 98.30 | 94.18 | 62.7 | 84.3 | 95.30 | 94.40 |
| | hifiasm | WhatsHap | 89.78 | 89.29 | 55.5 | 74.3 | 99.45 | 91.25 |

Supplementary Table 5b (continued)

| | | | Het SNPs (%) | | Haplotagged (%) | | Reads (%) | |
|---|---|---|---|---|---|---|---|---|
| Platform | Input | Phaser | Called | Correct | Reads | Bases | Precision | Recall |
| | | LongPhase | 89.78 | 88.46 | 55.3 | 74.1 | 99.46 | 91.17 |
| | | Margin | 89.78 | 89.21 | 55.3 | 73.9 | 99.91 | 91.61 |
| | | HapCUT2 | 89.78 | 89.33 | 55.5 | 74.2 | 99.49 | 91.27 |
| PacBio Sequel II | GIAB truth | WhatsHap | 100.00 | 99.42 | 77.1 | 77.4 | 99.76 | 98.87 |
| | | LongPhase | 100.00 | 98.85 | 77.0 | 77.3 | 99.79 | 98.85 |
| | | Margin | 100.00 | 98.83 | 76.4 | 76.7 | 99.84 | 98.92 |
| | | HapCUT2 | 100.00 | 99.33 | 77.1 | 77.4 | 99.69 | 98.80 |
| | | HiPhase | 100.00 | 99.12 | 77.0 | 77.3 | 99.86 | 98.96 |
| | Clair3 | WhatsHap | 99.04 | 98.47 | 77.3 | 77.6 | 99.59 | 98.71 |
| | | LongPhase | 99.04 | 98.28 | 77.2 | 77.5 | 99.72 | 98.78 |
| | | Margin | 99.04 | 98.26 | 76.5 | 76.8 | 99.74 | 98.83 |
| | | HapCUT2 | 99.04 | 98.27 | 77.3 | 77.6 | 99.43 | 98.54 |
| | | HiPhase | 99.04 | 98.28 | 77.1 | 77.4 | 99.70 | 98.80 |
| | DeepVariant | WhatsHap | 99.09 | 98.55 | 77.2 | 77.5 | 99.68 | 98.79 |
| | | LongPhase | 99.09 | 98.29 | 77.1 | 77.4 | 99.72 | 98.79 |
| | | Margin | 99.09 | 98.39 | 76.4 | 76.7 | 99.89 | 98.97 |
| | | HapCUT2 | 99.09 | 98.45 | 77.2 | 77.5 | 99.60 | 98.70 |
| | | HiPhase | 99.09 | 98.47 | 77.1 | 77.4 | 99.87 | 98.96 |
| | longcallD | WhatsHap | 98.77 | 98.14 | 77.4 | 77.7 | 99.56 | 98.65 |
| | | LongPhase | 98.77 | 97.88 | 77.2 | 77.5 | 99.68 | 98.71 |
| | | Margin | 98.77 | 98.09 | 76.5 | 76.8 | 99.84 | 98.90 |
| | | HapCUT2 | 98.77 | 98.09 | 77.4 | 77.7 | 99.44 | 98.53 |
| | | HiPhase | 98.77 | 98.14 | 77.1 | 77.4 | 99.88 | 98.95 |
| | hifiasm | WhatsHap | 99.06 | 98.61 | 76.3 | 76.7 | 99.85 | 98.61 |
| | | LongPhase | 99.06 | 98.11 | 76.2 | 76.6 | 99.88 | 98.60 |
| | | Margin | 99.06 | 98.01 | 75.7 | 76.0 | 99.85 | 98.58 |
| | | HapCUT2 | 99.06 | 98.59 | 76.3 | 76.6 | 99.85 | 98.61 |
| | | HiPhase | 99.06 | 98.28 | 76.3 | 76.6 | 99.89 | 98.64 |
| | hifiasm trio | WhatsHap | 99.10 | 98.64 | 76.3 | 76.6 | 99.84 | 98.59 |
| | | LongPhase | 99.10 | 98.12 | 76.2 | 76.6 | 99.86 | 98.57 |
| | | Margin | 99.10 | 98.05 | 75.6 | 75.9 | 99.86 | 98.57 |
| | | HapCUT2 | 99.10 | 98.63 | 76.3 | 76.6 | 99.86 | 98.60 |
| | | HiPhase | 99.10 | 98.32 | 76.3 | 76.6 | 99.89 | 98.63 |
| | Verkko trio | WhatsHap | 96.89 | 96.51 | 72.5 | 72.7 | 99.83 | 95.64 |
| | | LongPhase | 96.89 | 95.95 | 72.4 | 72.6 | 99.82 | 95.58 |
| | | Margin | 96.89 | 95.96 | 71.9 | 72.2 | 99.86 | 95.64 |
| | | HapCUT2 | 96.89 | 96.48 | 72.4 | 72.7 | 99.81 | 95.61 |
| | | HiPhase | 96.89 | 96.20 | 72.4 | 72.6 | 99.89 | 95.69 |
| PacBio Revio | GIAB truth | WhatsHap | 100.00 | 99.45 | 77.4 | 78.9 | 99.74 | 98.88 |
| | | LongPhase | 100.00 | 98.75 | 77.3 | 78.8 | 99.57 | 98.67 |
| | | Margin | 100.00 | 99.03 | 76.8 | 78.3 | 99.90 | 99.02 |
| | | HapCUT2 | 100.00 | 99.51 | 77.4 | 78.9 | 99.79 | 98.93 |
| | | HiPhase | 100.00 | 99.20 | 77.3 | 78.8 | 99.89 | 99.02 |
| | Clair3 | WhatsHap | 98.80 | 98.34 | 77.4 | 78.9 | 99.66 | 98.79 |
| | | LongPhase | 98.80 | 98.04 | 77.3 | 78.8 | 99.61 | 98.69 |
| | | Margin | 98.80 | 98.18 | 76.9 | 78.3 | 99.78 | 98.88 |
| | | HapCUT2 | 98.80 | 98.27 | 77.4 | 78.9 | 99.55 | 98.68 |
| | | HiPhase | 98.80 | 98.23 | 77.3 | 78.8 | 99.75 | 98.87 |
| | DeepVariant | WhatsHap | 99.12 | 98.59 | 77.5 | 79.0 | 99.62 | 98.76 |
| | | LongPhase | 99.12 | 98.29 | 77.4 | 78.9 | 99.60 | 98.69 |
| | | Margin | 99.12 | 98.45 | 76.9 | 78.3 | 99.84 | 98.95 |
| | | HapCUT2 | 99.12 | 98.57 | 77.5 | 79.0 | 99.57 | 98.71 |
| | | HiPhase | 99.12 | 98.49 | 77.3 | 78.9 | 99.80 | 98.93 |
| | longcallD | WhatsHap | 98.79 | 98.05 | 77.7 | 79.2 | 99.30 | 98.42 |
| | | LongPhase | 98.79 | 97.68 | 77.4 | 79.0 | 99.33 | 98.39 |
| | | Margin | 98.79 | 98.16 | 76.9 | 78.4 | 99.76 | 98.86 |
| | | HapCUT2 | 98.79 | 97.99 | 77.7 | 79.2 | 99.19 | 98.31 |
| | | HiPhase | 98.79 | 98.08 | 77.4 | 78.9 | 99.72 | 98.83 |
| | hifiasm | WhatsHap | 98.89 | 98.52 | 76.6 | 78.1 | 99.86 | 98.59 |
| | | LongPhase | 98.89 | 97.91 | 76.5 | 78.0 | 99.73 | 98.42 |
| | | Margin | 98.89 | 98.08 | 76.1 | 77.5 | 99.97 | 98.67 |
| | | HapCUT2 | 98.89 | 98.50 | 76.6 | 78.1 | 99.84 | 98.57 |
| | | HiPhase | 98.89 | 98.25 | 76.5 | 78.0 | 99.96 | 98.68 |
| | hifiasm trio | WhatsHap | 98.99 | 98.55 | 76.6 | 78.1 | 99.80 | 98.57 |

Supplementary Table 5b (continued)

| | | | Het SNPs (%) | | Haplotagged (%) | | Reads (%) | |
|---|---|---|---|---|---|---|---|---|
| Platform | Input | Phaser | Called | Correct | Reads | Bases | Precision | Recall |
| | | LongPhase | 98.99 | 98.00 | 76.5 | 78.0 | 99.73 | 98.44 |
| | | Margin | 98.99 | 98.15 | 76.1 | 77.6 | 99.95 | 98.69 |
| | | HapCUT2 | 98.99 | 98.53 | 76.6 | 78.1 | 99.77 | 98.53 |
| | | HiPhase | 98.99 | 98.34 | 76.6 | 78.1 | 99.96 | 98.71 |
| | Verkko trio | WhatsHap | 97.59 | 97.04 | 74.7 | 76.1 | 99.63 | 96.82 |
| | | LongPhase | 97.59 | 96.45 | 74.6 | 76.0 | 99.53 | 96.67 |
| | | Margin | 97.59 | 96.80 | 74.2 | 75.6 | 99.94 | 97.11 |
| | | HapCUT2 | 97.59 | 97.03 | 74.7 | 76.1 | 99.59 | 96.79 |
| | | HiPhase | 97.59 | 96.99 | 74.6 | 76.0 | 99.94 | 97.11 |

#### Supplementary Table 6. General statistics of different genomic regions.

| | T2T-CHM13 | | | | GRCh38 | | | |
|---|---|---|---|---|---|---|---|---|
| | Size (Mb) | | Het SNPs | | Size (Mb) | | Het SNPs | |
| Region | Raw | In benchmark | Number | Per Mb | Raw | In benchmark | Number | Per Mb |
| Easy regions | 2,187 | 2,171 | 1,735,843 | 800 | 2,185 | 2,163 | 1,727,891 | 799 |
| All difficult regions | 714 | 428 | 465,066 | 1,087 | 572 | 416 | 452,885 | 1,088 |
| Segmental duplications | 190 | 74.3 | 74,882 | 1,008 | 143 | 67.2 | 68,162 | 1,015 |
| Low mappability | 356 | 104 | 133,038 | 1,279 | 220 | 96.9 | 126,613 | 1,307 |
| Tandem repeats and homopolymers | 366 | 154 | 195,391 | 1,272 | 235 | 150 | 190,537 | 1,274 |
| Satellites | 196 | 1.15 | 859 | 745 | 69.8 | 2.21 | 2,494 | 1,127 |
| MHC | 4.92 | 4.72 | 10,770 | 2,281 | 4.97 | 4.68 | 10,200 | 2,181 |
| Homopolymers 4–6 bp | 764 | 703 | 543,688 | 774 | 740 | 698 | 538,744 | 772 |
| Homopolymers 7–11 bp | 47.7 | 45.0 | 56,746 | 1,262 | 46.7 | 44.6 | 56,577 | 1,267 |
| Homopolymers ≥12 bp | 17.6 | 16.8 | 29,947 | 1,787 | 17.4 | 16.6 | 29,411 | 1,773 |
| Homopolymers ≥21 bp | 4.86 | 4.56 | 8,267 | 1,814 | 4.79 | 4.49 | 8,134 | 1,813 |
| Tandem repeats ≤50 bp | 27.6 | 26.6 | 27,244 | 1,023 | 27.4 | 26.3 | 27,138 | 1,030 |
| Tandem repeats 51–200 bp | 25.3 | 23.8 | 35,566 | 1,492 | 24.3 | 22.7 | 34,428 | 1,519 |
| Tandem repeats 201 bp–10 kb | 37.4 | 26.1 | 34,849 | 1,336 | 36.8 | 24.5 | 32,250 | 1,319 |
| Tandem repeats >10 kb | 195 | 1.02 | 681 | 665 | 67.8 | 0.675 | 541 | 802 |
| GC <25% or >65% | 204 | 172 | 152,464 | 886 | 182 | 170 | 149,998 | 882 |
| RefSeq CDS | 32.9 | 32.0 | 13,502 | 422 | 32.8 | 31.7 | 13,215 | 417 |
| Difficult promoters | – | – | – | – | 0.191 | 0.183 | 129 | 704 |
| L1H >500 bp | – | – | – | – | 2.93 | 2.35 | 3,986 | 1,698 |
| Segmental duplications >10 kb | 178 | 64.8 | 65,751 | 1,015 | 130 | 55.7 | 56,543 | 1,015 |
| Non-unique 100-mers | 356 | 104 | 133,038 | 1,279 | 220 | 96.9 | 126,613 | 1,307 |
| Imperfect homopolymers ≥11 bp | 42.6 | 40.5 | 55,979 | 1,382 | 42.0 | 40.1 | 55,177 | 1,375 |
| GC <15% | 5.90 | 3.65 | 5,407 | 1,481 | 4.83 | 3.43 | 4,951 | 1,445 |
| GC >85% | 1.16 | 0.490 | 349 | 713 | 0.533 | 0.465 | 313 | 673 |
| Contigs <500 kb | – | – | – | – | 26.1 | 0.646 | 649 | 1,005 |
| Low mappability or segmental duplications | 408 | 140 | 171,438 | 1,222 | 271 | 132 | 163,646 | 1,236 |

**Supplementary Table 7. Performance comparison between T2T-CHM13 and GRCh38 across different genomic regions.** Seg. dup., segmental duplications; Low mapp., low mappability; TR and homopol., tandem repeats and homopolymers; MHC, major histocompatibility complex; –, not available.

| | | Switch error rate (%) | | | | | | | |
|---|---|---|---|---|---|---|---|---|---|
| | | Whole genome | | Easy | | All difficult | | Seg. dup. | |
| Platform | Phaser | T2T | GRCh38 | T2T | GRCh38 | T2T | GRCh38 | T2T | GRCh38 |
| ONT 4 kHz | WhatsHap | 0.222 | 0.231 | 0.00800 | 0.00850 | 1.03 | 1.08 | 0.594 | 0.536 |
| | LongPhase | 0.0416 | 0.0424 | 0.00580 | 0.00610 | 0.187 | 0.196 | 0.232 | 0.237 |
| | Margin | 0.0228 | 0.0239 | 0.00120 | 0.00100 | 0.104 | 0.112 | 0.0496 | 0.0672 |
| | HapCUT2 | 0.223 | 0.230 | 0.00540 | 0.00710 | 1.03 | 1.08 | 0.712 | 0.549 |
| ONT 5 kHz | WhatsHap | 0.166 | 0.193 | 0.00830 | 0.00930 | 0.759 | 0.901 | 0.522 | 0.565 |
| | LongPhase | 0.0298 | 0.0318 | 0.00780 | 0.00580 | 0.124 | 0.142 | 0.208 | 0.213 |
| | Margin | 0.0149 | 0.0178 | 0.000600 | 0.00100 | 0.0675 | 0.0813 | 0.0818 | 0.0834 |
| | HapCUT2 | 0.177 | 0.201 | 0.00600 | 0.00840 | 0.816 | 0.940 | 0.550 | 0.676 |
| PacBio Sequel II | WhatsHap | 0.0986 | 0.131 | 0.00480 | 0.00890 | 0.449 | 0.603 | 0.659 | 0.551 |
| | LongPhase | 0.0184 | 0.0308 | 0.00230 | 0.00460 | 0.0808 | 0.136 | 0.331 | 0.336 |
| | Margin | 0.00920 | 0.0138 | 0.000600 | 0.00130 | 0.0410 | 0.0628 | 0.0651 | 0.0799 |
| | HapCUT2 | 0.136 | 0.164 | 0.00550 | 0.00810 | 0.617 | 0.753 | 0.740 | 0.582 |
| | HiPhase | 0.0336 | 0.0392 | 0.00130 | 0.00170 | 0.154 | 0.183 | 0.108 | 0.141 |
| PacBio Revio | WhatsHap | 0.0971 | 0.138 | 0.00660 | 0.00790 | 0.437 | 0.631 | 0.548 | 0.581 |
| | LongPhase | 0.0171 | 0.0283 | 0.00370 | 0.00490 | 0.0734 | 0.126 | 0.262 | 0.259 |
| | Margin | 0.00880 | 0.0133 | 0.000900 | 0.00150 | 0.0393 | 0.0585 | 0.0660 | 0.0594 |
| | HapCUT2 | 0.115 | 0.146 | 0.00500 | 0.00690 | 0.526 | 0.673 | 0.641 | 0.570 |
| | HiPhase | 0.0323 | 0.0390 | 0.00170 | 0.00220 | 0.149 | 0.179 | 0.127 | 0.149 |
| | | Low mapp. | | TR and homopol. | | Satellites | | MHC | |
| Platform | Phaser | T2T | GRCh38 | T2T | GRCh38 | T2T | GRCh38 | T2T | GRCh38 |
| ONT 4 kHz | WhatsHap | 0.379 | 0.355 | 2.32 | 2.49 | 0.479 | 2.00 | 0.112 | 0.196 |
| | LongPhase | 0.150 | 0.154 | 0.411 | 0.444 | 0 | 1.16 | 0 | 0 |
| | Margin | 0.0308 | 0.0456 | 0.247 | 0.263 | 0 | 0.0940 | 0.0187 | 0.0198 |
| | HapCUT2 | 0.423 | 0.359 | 2.29 | 2.48 | 0.958 | 2.08 | 0.130 | 0.118 |
| ONT 5 kHz | WhatsHap | 0.341 | 0.389 | 1.68 | 2.04 | 0.360 | 2.32 | 0.0372 | 0.216 |
| | LongPhase | 0.139 | 0.151 | 0.254 | 0.306 | 0 | 1.05 | 0.0189 | 0.0416 |
| | Margin | 0.0425 | 0.0580 | 0.149 | 0.181 | 0 | 0.190 | 0 | 0.0198 |
| | HapCUT2 | 0.331 | 0.419 | 1.82 | 2.11 | 0.120 | 3.39 | 0.149 | 0.118 |
| PacBio Sequel II | WhatsHap | 0.399 | 0.351 | 0.875 | 1.32 | 0.244 | 2.09 | 0.0559 | 0.148 |
| | LongPhase | 0.195 | 0.186 | 0.0884 | 0.251 | 0 | 1.87 | 0 | 0 |
| | Margin | 0.0316 | 0.0480 | 0.0824 | 0.142 | 0 | 0.141 | 0 | 0.0198 |
| | HapCUT2 | 0.426 | 0.360 | 1.27 | 1.66 | 0.244 | 1.95 | 0.0745 | 0.108 |
| | HiPhase | 0.0680 | 0.0909 | 0.351 | 0.418 | 0.124 | 0.138 | 0.0187 | 0.0197 |
| PacBio Revio | WhatsHap | 0.348 | 0.370 | 0.883 | 1.38 | 0.365 | 3.24 | 0.0186 | 0.256 |
| | LongPhase | 0.156 | 0.172 | 0.103 | 0.243 | 1.11 | 1.41 | 0 | 0 |
| | Margin | 0.0385 | 0.0404 | 0.0768 | 0.127 | 0 | 0.136 | 0 | 0.0198 |
| | HapCUT2 | 0.392 | 0.354 | 1.09 | 1.48 | 0.971 | 2.32 | 0.0745 | 0.0983 |
| | HiPhase | 0.0783 | 0.0943 | 0.332 | 0.404 | 0.124 | 0.180 | 0 | 0.0592 |

**Supplementary Table 8. Read haplotagging performance across different genomic regions.**
Seg. dup., segmental duplications; Low mapp., low mappability; TR and homopol., tandem repeats and homopolymers; MHC, major histocompatibility complex; R, recall (%); P, precision (%); –, fewer than 100 labelled reads. Reads, reads with parental truth labels covering at least two benchmark heterozygous SNPs on T2T-CHM13; the same reads are evaluated on both references, and reads that cannot be evaluated on GRCh38 count as not recalled.

(a) Haplotagged reads and read recall, T2T-CHM13

| | | Reads haplotagged (%) | | | | | | | | Read recall (%) | | | | | | | |
|---|---|---|---|---|---|---|---|---|---|---|---|---|---|---|---|---|---|
| Platform | Phaser | Whole genome | Easy | All difficult | Seg. dup. | Low mapp. | TR and homopol. | Satellites | MHC | Whole genome | Easy | All difficult | Seg. dup. | Low mapp. | TR and homopol. | Satellites | MHC |
| ONT 4 kHz | WhatsHap | 69.3 | 76.8 | 63.9 | 69.1 | 62.4 | 48.1 | 76.2 | 78.9 | 98.67 | 98.82 | 95.00 | 93.10 | 89.76 | 97.19 | 97.60 | 99.84 |
| | LongPhase | 69.1 | 76.6 | 63.6 | 68.6 | 62.0 | 47.9 | 76.2 | 78.8 | 98.53 | 98.70 | 94.70 | 92.89 | 89.57 | 96.29 | 97.60 | 99.74 |
| | Margin | 69.0 | 76.5 | 63.7 | 68.7 | 62.1 | 48.0 | 76.7 | 78.9 | 99.63 | 99.79 | 95.88 | 94.17 | 91.12 | 97.84 | 98.70 | 99.83 |
| | HapCUT2 | 69.3 | 76.8 | 63.9 | 69.1 | 62.4 | 48.2 | 76.5 | 78.9 | 98.53 | 98.68 | 94.87 | 93.05 | 89.45 | 97.41 | 98.40 | 99.84 |
| ONT 5 kHz | WhatsHap | 62.7 | 68.2 | 49.1 | 59.6 | 51.0 | 37.7 | 67.4 | 71.6 | 98.99 | 99.21 | 93.24 | 91.06 | 86.44 | 97.11 | 98.26 | 99.79 |
| | LongPhase | 62.6 | 68.0 | 48.9 | 59.2 | 50.8 | 37.2 | 67.4 | 71.4 | 98.77 | 99.00 | 92.78 | 90.43 | 87.02 | 96.93 | 98.66 | 99.72 |
| | Margin | 62.4 | 67.8 | 48.8 | 59.0 | 50.6 | 37.5 | 67.6 | 71.6 | 99.63 | 99.82 | 94.90 | 93.16 | 88.62 | 97.70 | 98.53 | 99.81 |
| | HapCUT2 | 62.7 | 68.2 | 49.2 | 59.6 | 51.0 | 37.7 | 67.4 | 71.6 | 98.89 | 99.07 | 94.38 | 92.73 | 88.39 | 97.18 | 98.26 | 99.79 |
| PacBio Sequel II | WhatsHap | 76.6 | 83.6 | 79.1 | 77.0 | 72.4 | 85.4 | 87.7 | 87.3 | 99.66 | 99.84 | 94.58 | 92.73 | 86.74 | 98.96 | 99.03 | 99.99 |
| | LongPhase | 76.5 | 83.5 | 78.8 | 76.7 | 71.9 | 84.2 | 86.2 | 87.3 | 99.62 | 99.78 | 94.99 | 93.35 | 88.01 | 98.74 | 98.64 | 99.98 |
| | Margin | 75.9 | 82.8 | 78.4 | 76.3 | 71.7 | 85.0 | 87.7 | 87.0 | 99.76 | 99.93 | 95.05 | 93.38 | 87.86 | 98.74 | 99.03 | 99.99 |
| | HapCUT2 | 76.6 | 83.6 | 79.1 | 77.0 | 72.4 | 85.4 | 87.7 | 87.3 | 99.65 | 99.82 | 94.65 | 92.82 | 86.92 | 98.96 | 99.03 | 99.99 |
| | HiPhase | 76.5 | 83.5 | 78.9 | 76.8 | 72.0 | 85.4 | 87.7 | 87.3 | 99.68 | 99.86 | 94.59 | 92.78 | 87.62 | 98.81 | 98.84 | 99.99 |
| PacBio Revio | WhatsHap | 76.9 | 84.5 | 79.5 | 78.0 | 73.8 | 86.4 | 88.9 | 88.1 | 99.72 | 99.88 | 94.87 | 93.34 | 89.14 | 98.57 | 98.14 | 99.94 |
| | LongPhase | 76.8 | 84.4 | 79.1 | 77.6 | 73.1 | 86.4 | 88.8 | 88.1 | 99.56 | 99.74 | 94.17 | 92.48 | 87.93 | 98.45 | 98.14 | 99.94 |
| | Margin | 76.3 | 83.9 | 78.7 | 77.2 | 73.0 | 85.4 | 87.1 | 88.1 | 99.75 | 99.92 | 94.68 | 93.11 | 88.65 | 98.33 | 97.77 | 99.94 |
| | HapCUT2 | 76.9 | 84.5 | 79.6 | 78.1 | 73.9 | 86.4 | 88.9 | 88.1 | 99.62 | 99.77 | 95.13 | 93.76 | 89.40 | 99.06 | 98.81 | 99.94 |
| | HiPhase | 76.8 | 84.4 | 79.4 | 77.9 | 73.6 | 86.4 | 88.9 | 88.0 | 99.67 | 99.85 | 94.23 | 92.53 | 87.35 | 98.41 | 97.84 | 99.94 |

(b) Haplotagged reads and read recall, GRCh38

| | | Reads haplotagged (%) | | | | | | | | Read recall (%) | | | | | | | |
|---|---|---|---|---|---|---|---|---|---|---|---|---|---|---|---|---|---|
| Platform | Phaser | Whole genome | Easy | All difficult | Seg. dup. | Low mapp. | TR and homopol. | Satellites | MHC | Whole genome | Easy | All difficult | Seg. dup. | Low mapp. | TR and homopol. | Satellites | MHC |
| ONT 4 kHz | WhatsHap | 69.7 | 76.7 | 64.2 | 70.0 | 62.6 | 48.3 | 70.8 | 78.8 | 97.99 | 98.62 | 83.06 | 75.99 | 72.08 | 78.33 | 70.30 | 98.55 |
| | LongPhase | 69.5 | 76.5 | 63.8 | 69.4 | 62.1 | 48.0 | 70.8 | 78.7 | 97.41 | 98.06 | 81.79 | 74.53 | 71.72 | 77.18 | 70.30 | 98.57 |
| | Margin | 69.4 | 76.4 | 63.9 | 69.6 | 62.3 | 48.1 | 70.7 | 78.7 | 99.01 | 99.66 | 83.49 | 76.32 | 72.67 | 78.73 | 70.30 | 98.57 |
| | HapCUT2 | 69.7 | 76.7 | 64.2 | 70.0 | 62.6 | 48.2 | 70.8 | 78.8 | 97.68 | 98.28 | 83.18 | 76.27 | 72.22 | 77.83 | 70.30 | 98.55 |
| ONT 5 kHz | WhatsHap | 62.1 | 68.2 | 48.9 | 60.5 | 50.6 | 35.9 | 49.3 | 71.3 | 98.16 | 98.80 | 81.74 | 75.46 | 69.75 | 81.50 | 73.86 | 98.73 |
| | LongPhase | 61.9 | 68.0 | 48.5 | 59.8 | 50.1 | 35.6 | 49.3 | 71.2 | 98.19 | 98.84 | 81.49 | 74.98 | 68.98 | 81.28 | 73.86 | 98.73 |
| | Margin | 61.7 | 67.8 | 48.6 | 59.9 | 50.2 | 35.6 | 49.1 | 71.3 | 98.99 | 99.62 | 82.74 | 76.31 | 70.09 | 81.75 | 73.86 | 98.73 |
| | HapCUT2 | 62.1 | 68.2 | 48.9 | 60.5 | 50.7 | 35.9 | 49.3 | 71.3 | 98.06 | 98.70 | 81.76 | 75.17 | 68.99 | 81.50 | 73.86 | 98.73 |
| PacBio Sequel II | WhatsHap | 77.1 | 83.5 | 78.3 | 75.9 | 68.5 | 85.9 | 86.2 | 86.9 | 98.87 | 99.50 | 80.75 | 75.03 | 63.80 | 74.67 | 73.01 | 98.17 |
| | LongPhase | 77.0 | 83.4 | 78.1 | 75.7 | 68.3 | 85.8 | 86.0 | 86.8 | 98.85 | 99.48 | 80.75 | 75.00 | 63.76 | 74.67 | 73.01 | 98.59 |
| | Margin | 76.4 | 82.8 | 77.6 | 75.3 | 67.9 | 85.0 | 85.5 | 86.5 | 98.92 | 99.56 | 80.35 | 74.47 | 62.93 | 74.85 | 73.01 | 98.62 |
| | HapCUT2 | 77.1 | 83.5 | 78.3 | 75.9 | 68.5 | 85.9 | 86.2 | 86.9 | 98.80 | 99.42 | 80.74 | 75.02 | 63.84 | 74.48 | 73.01 | 98.17 |
| | HiPhase | 77.0 | 83.4 | 78.2 | 75.8 | 68.3 | 85.9 | 86.2 | 86.8 | 98.96 | 99.58 | 80.86 | 75.13 | 63.81 | 74.96 | 73.01 | 98.62 |
| PacBio Revio | WhatsHap | 77.4 | 84.4 | 78.7 | 77.0 | 70.5 | 84.7 | 85.0 | 87.8 | 98.88 | 99.51 | 79.87 | 74.49 | 65.20 | 74.66 | 68.82 | 98.76 |
| | LongPhase | 77.3 | 84.3 | 78.4 | 76.7 | 70.2 | 84.7 | 85.0 | 87.8 | 98.67 | 99.30 | 79.41 | 73.94 | 66.21 | 73.72 | 67.63 | 98.76 |
| | Margin | 76.8 | 83.8 | 78.0 | 76.2 | 69.7 | 84.0 | 84.3 | 87.8 | 99.02 | 99.64 | 80.48 | 75.21 | 66.33 | 74.50 | 68.75 | 98.76 |
| | HapCUT2 | 77.4 | 84.4 | 78.7 | 77.0 | 70.6 | 84.7 | 85.0 | 87.8 | 98.93 | 99.54 | 80.36 | 75.10 | 66.47 | 74.66 | 68.82 | 98.76 |
| | HiPhase | 77.3 | 84.3 | 78.7 | 76.9 | 70.5 | 84.7 | 85.0 | 87.8 | 99.02 | 99.64 | 80.29 | 75.02 | 66.20 | 74.66 | 68.82 | 98.76 |

(c) Read haplotagging recall and precision per region (mean of WhatsHap, LongPhase, Margin and HapCUT2), T2T-CHM13

| | ONT 4 kHz | | | ONT 5 kHz | | | PacBio Sequel II | | | PacBio Revio | | |
|---|---|---|---|---|---|---|---|---|---|---|---|---|
| Region | Reads | R | P | Reads | R | P | Reads | R | P | Reads | R | P |
| Whole genome | 2,761,906 | 98.84 | 99.04 | 2,446,136 | 99.07 | 99.31 | 4,132,569 | 99.67 | 99.84 | 3,791,252 | 99.66 | 99.83 |
| Easy regions | 2,649,169 | 99.00 | 99.07 | 2,352,774 | 99.27 | 99.36 | 3,992,180 | 99.84 | 99.88 | 3,667,527 | 99.83 | 99.87 |
| All difficult regions | 102,068 | 95.11 | 98.43 | 85,453 | 93.83 | 97.78 | 129,466 | 94.82 | 98.62 | 114,584 | 94.71 | 98.57 |
| Segmental duplications | 65,967 | 93.30 | 97.96 | 57,584 | 91.84 | 97.02 | 94,459 | 93.07 | 98.13 | 85,880 | 93.17 | 98.14 |
| Low mappability | 44,259 | 89.97 | 97.29 | 36,152 | 87.62 | 96.43 | 51,281 | 87.38 | 96.65 | 49,941 | 88.78 | 97.36 |
| Tandem repeats and homopolymers | 2,778 | 97.18 | 98.58 | 2,735 | 97.23 | 98.93 | 2,700 | 98.85 | 99.62 | 2,451 | 98.60 | 98.86 |
| Satellites | 1,000 | 98.07 | 98.84 | 746 | 98.42 | 99.16 | 1,549 | 98.93 | 99.34 | 1,344 | 98.21 | 98.45 |
| MHC | 5,728 | 99.81 | 99.96 | 5,275 | 99.78 | 99.91 | 8,101 | 99.98 | 100.00 | 7,205 | 99.94 | 100.00 |

(d) Read haplotagging recall and precision per region (mean of WhatsHap, LongPhase, Margin and HapCUT2), GRCh38

| | ONT 4 kHz | | | ONT 5 kHz | | | PacBio Sequel II | | | PacBio Revio | | |
|---|---|---|---|---|---|---|---|---|---|---|---|---|
| Region | Reads | R | P | Reads | R | P | Reads | R | P | Reads | R | P |
| Whole genome | 2,761,906 | 98.02 | 98.94 | 2,446,136 | 98.35 | 99.26 | 4,132,569 | 98.86 | 99.77 | 3,791,252 | 98.88 | 99.75 |
| Easy regions | 2,649,169 | 98.65 | 98.95 | 2,352,774 | 98.99 | 99.29 | 3,992,180 | 99.49 | 99.78 | 3,667,527 | 99.50 | 99.78 |
| All difficult regions | 102,068 | 82.88 | 98.63 | 85,453 | 81.93 | 98.28 | 129,466 | 80.65 | 99.29 | 114,584 | 80.03 | 98.84 |
| Segmental duplications | 65,967 | 75.78 | 98.29 | 57,584 | 75.48 | 97.83 | 94,459 | 74.88 | 99.13 | 85,880 | 74.69 | 98.55 |
| Low mappability | 44,259 | 72.17 | 98.14 | 36,152 | 69.45 | 97.34 | 51,281 | 63.58 | 98.58 | 49,941 | 66.05 | 98.31 |
| Tandem repeats and homopolymers | 2,778 | 78.01 | 98.99 | 2,735 | 81.51 | 99.33 | 2,700 | 74.67 | 99.81 | 2,451 | 74.39 | 99.71 |
| Satellites | 1,000 | 70.30 | 100.00 | 746 | 73.86 | 100.00 | 1,549 | 73.01 | 100.00 | 1,344 | 68.51 | 99.57 |
| MHC | 5,728 | 98.56 | 99.98 | 5,275 | 98.73 | 99.97 | 8,101 | 98.39 | 99.77 | 7,205 | 98.76 | 100.00 |

**Supplementary Table 9. Comparison of read haplotype labels: alignment to the parental assembly, parental k-mers and their consensus.**

| | | Whole genome | | | | | | | | | All difficult regions | | |
|---|---|---|---|---|---|---|---|---|---|---|---|---|---|
| | | Labelled reads (M) | | | Read precision (%) | | | Read recall (%) | | | Read recall (%) | | |
| Reference | Platform | matpat | k-mer | Cons. | matpat | k-mer | Cons. | matpat | k-mer | Cons. | matpat | k-mer | Cons. |
| T2T-CHM13 | ONT 4 kHz | 3.08 | 2.57 | 2.76 | 98.75 | 95.95 | 98.86 | 98.48 | 95.66 | 98.67 | 94.16 | 90.62 | 95.00 |
| | ONT 5 kHz | 2.75 | 2.31 | 2.45 | 99.15 | 96.25 | 99.20 | 98.84 | 95.95 | 98.99 | 92.29 | 88.92 | 93.24 |
| | PacBio Sequel II | 4.36 | 3.68 | 4.13 | 99.79 | 97.88 | 99.81 | 99.60 | 97.71 | 99.66 | 93.97 | 90.98 | 94.58 |
| | PacBio Revio | 4.01 | 3.40 | 3.79 | 99.84 | 98.05 | 99.87 | 99.65 | 97.87 | 99.72 | 94.28 | 91.54 | 94.87 |
| GRCh38 | ONT 4 kHz | 3.08 | 2.57 | 2.76 | 98.79 | 95.97 | 98.88 | 97.77 | 94.99 | 97.99 | 82.38 | 79.00 | 83.06 |
| | ONT 5 kHz | 2.75 | 2.31 | 2.45 | 98.98 | 96.12 | 99.04 | 97.94 | 95.16 | 98.16 | 81.23 | 78.00 | 81.74 |
| | PacBio Sequel II | 4.36 | 3.68 | 4.13 | 99.74 | 97.85 | 99.76 | 98.71 | 96.90 | 98.87 | 79.61 | 77.61 | 80.75 |
| | PacBio Revio | 4.01 | 3.40 | 3.79 | 99.73 | 97.95 | 99.74 | 98.74 | 97.05 | 98.88 | 78.82 | 76.91 | 79.87 |

**Supplementary Table 10. Analysis of unhaplotagged reads across sequencing platforms.**
MAPQ, mapping quality; OB, outside benchmark regions; NH, no heterozygous SNP on the read; NUP, no usable phased SNP; PNA, phased, not assigned to a haplotype.

(a) T2T-CHM13

| | | Reads (%) | | | | | | |
|---|---|---|---|---|---|---|---|---|
| Platform | Phaser | Tagged | MAPQ $<20$ | OB | NH | NUP | PNA | Tagged bases (%) |
| ONT 4 kHz | WhatsHap | 69.3 | 5.0 | 4.3 | 20.9 | 0.30 | 0.27 | 82.5 |
| | LongPhase | 69.1 | 5.0 | 4.3 | 20.9 | 0.53 | 0.23 | 82.3 |
| | Margin | 69.0 | 5.0 | 4.3 | 20.9 | 0.61 | 0.24 | 82.1 |
| | HapCUT2 | 69.3 | 5.0 | 4.3 | 20.9 | 0.30 | 0.28 | 82.5 |
| ONT 5 kHz | WhatsHap | 62.7 | 3.7 | 3.3 | 29.5 | 0.53 | 0.26 | 83.8 |
| | LongPhase | 62.6 | 3.7 | 3.3 | 29.5 | 0.73 | 0.24 | 83.5 |
| | Margin | 62.4 | 3.7 | 3.3 | 29.5 | 0.92 | 0.24 | 83.1 |
| | HapCUT2 | 62.7 | 3.7 | 3.3 | 29.5 | 0.53 | 0.27 | 83.7 |
| PacBio Sequel II | WhatsHap | 76.6 | 4.1 | 4.2 | 12.8 | 2.18 | 0.10 | 76.9 |
| | LongPhase | 76.5 | 4.1 | 4.2 | 12.8 | 2.25 | 0.10 | 76.8 |
| | Margin | 75.9 | 4.1 | 4.2 | 12.8 | 2.88 | 0.09 | 76.2 |
| | HapCUT2 | 76.6 | 4.1 | 4.2 | 12.8 | 2.18 | 0.11 | 76.9 |
| | HiPhase | 76.5 | 4.1 | 4.2 | 12.8 | 2.29 | 0.08 | 76.8 |
| PacBio Revio | WhatsHap | 76.9 | 4.6 | 4.3 | 12.7 | 1.41 | 0.10 | 78.4 |
| | LongPhase | 76.8 | 4.6 | 4.3 | 12.7 | 1.51 | 0.10 | 78.3 |
| | Margin | 76.3 | 4.6 | 4.3 | 12.7 | 1.97 | 0.09 | 77.8 |
| | HapCUT2 | 76.9 | 4.6 | 4.3 | 12.7 | 1.40 | 0.11 | 78.4 |
| | HiPhase | 76.8 | 4.6 | 4.3 | 12.7 | 1.52 | 0.08 | 78.3 |

(b) GRCh38

| | | Reads (%) | | | | | | |
|---|---|---|---|---|---|---|---|---|
| Platform | Phaser | Tagged | MAPQ <20 | OB | NH | NUP | PNA | Tagged bases (%) |
| ONT 4 kHz | WhatsHap | 69.7 | 4.5 | 4.1 | 21.1 | 0.30 | 0.28 | 83.1 |
| | LongPhase | 69.5 | 4.5 | 4.1 | 21.1 | 0.57 | 0.24 | 82.8 |
| | Margin | 69.4 | 4.5 | 4.1 | 21.1 | 0.64 | 0.24 | 82.6 |
| | HapCUT2 | 69.7 | 4.5 | 4.1 | 21.1 | 0.30 | 0.29 | 83.1 |
| ONT 5 kHz | WhatsHap | 62.1 | 4.2 | 3.6 | 29.3 | 0.54 | 0.27 | 83.3 |
| | LongPhase | 61.9 | 4.2 | 3.6 | 29.3 | 0.76 | 0.24 | 83.0 |
| | Margin | 61.7 | 4.2 | 3.6 | 29.3 | 0.95 | 0.24 | 82.6 |
| | HapCUT2 | 62.1 | 4.2 | 3.6 | 29.3 | 0.54 | 0.28 | 83.3 |
| PacBio Sequel II | WhatsHap | 77.1 | 4.1 | 3.5 | 12.9 | 2.21 | 0.11 | 77.4 |
| | LongPhase | 77.0 | 4.1 | 3.5 | 12.9 | 2.31 | 0.11 | 77.3 |
| | Margin | 76.4 | 4.1 | 3.5 | 12.9 | 2.95 | 0.09 | 76.7 |
| | HapCUT2 | 77.1 | 4.1 | 3.5 | 12.9 | 2.21 | 0.13 | 77.4 |
| | HiPhase | 77.0 | 4.1 | 3.5 | 12.9 | 2.34 | 0.09 | 77.3 |
| PacBio Revio | WhatsHap | 77.4 | 4.5 | 3.7 | 12.8 | 1.44 | 0.12 | 78.9 |
| | LongPhase | 77.3 | 4.5 | 3.7 | 12.8 | 1.58 | 0.11 | 78.8 |
| | Margin | 76.8 | 4.5 | 3.7 | 12.8 | 2.03 | 0.09 | 78.3 |
| | HapCUT2 | 77.4 | 4.5 | 3.7 | 12.8 | 1.43 | 0.12 | 78.9 |
| | HiPhase | 77.3 | 4.5 | 3.7 | 12.8 | 1.57 | 0.09 | 78.8 |

**Supplementary Table 11. Phasing metrics statistics across different genomic regions.**
*203 of the 224 CMRG genes whose CMRG v1.00 benchmark coverage differed by $\leq 1$ percentage point between references, with $\geq 2$ heterozygous SNPs on each, evaluated against the CMRG v1.00 benchmark (on T2T-CHM13 v1.0 in panel a).

(a) T2T-CHM13, WhatsHap

| | ONT 4 kHz | | | | ONT 5 kHz | | | |
|---|---|---|---|---|---|---|---|---|
| Stratum | Switch | Hamming | Phased | Correct | Switch | Hamming | Phased | Correct |
| Easy regions | 0.00800 | 1.04 | 99.98 | 98.94 | 0.00830 | 0.658 | 99.95 | 99.29 |
| All difficult regions | 1.03 | 1.66 | 99.69 | 98.04 | 0.759 | 1.37 | 99.60 | 98.24 |
| Segmental duplications | 0.594 | 1.27 | 99.50 | 98.24 | 0.522 | 2.01 | 99.09 | 97.10 |
| Low mappability | 0.379 | 1.39 | 99.68 | 98.30 | 0.341 | 1.36 | 99.28 | 97.93 |
| Tandem repeats and homopolymers | 2.32 | 2.45 | 99.37 | 96.93 | 1.68 | 1.82 | 99.29 | 97.49 |
| Satellites | 0.479 | 0.234 | 99.65 | 99.42 | 0.360 | 1.17 | 99.77 | 98.60 |
| MHC | 0.112 | 0.0929 | 99.95 | 99.86 | 0.0372 | 0.0372 | 99.95 | 99.92 |
| CMRG genes* | 0.045 | 0.033 | 99.98 | 99.94 | 0.068 | 0.044 | 99.96 | 99.91 |
| | PacBio Sequel II | | | | PacBio Revio | | | |
| Stratum | Switch | Hamming | Phased | Correct | Switch | Hamming | Phased | Correct |
| Easy regions | 0.00480 | 0.0949 | 99.74 | 99.65 | 0.00660 | 0.0544 | 99.84 | 99.79 |
| All difficult regions | 0.449 | 0.497 | 99.03 | 98.54 | 0.437 | 0.410 | 99.28 | 98.87 |
| Segmental duplications | 0.659 | 1.10 | 98.01 | 96.94 | 0.548 | 0.820 | 98.38 | 97.57 |
| Low mappability | 0.399 | 0.660 | 97.94 | 97.29 | 0.348 | 0.448 | 98.46 | 98.01 |
| Tandem repeats and homopolymers | 0.875 | 0.682 | 98.47 | 97.79 | 0.883 | 0.662 | 98.82 | 98.17 |
| Satellites | 0.244 | 0.117 | 99.30 | 99.19 | 0.365 | 1.29 | 99.07 | 97.79 |
| MHC | 0.0559 | 0.0372 | 99.92 | 99.88 | 0.0186 | 0.00930 | 99.90 | 99.89 |
| CMRG genes* | 0.045 | 0.022 | 99.75 | 99.72 | 0 | 0 | 99.88 | 99.88 |

(b) GRCh38, WhatsHap

| | ONT 4 kHz | | | | ONT 5 kHz | | | |
|---|---|---|---|---|---|---|---|---|
| Stratum | Switch | Hamming | Phased | Correct | Switch | Hamming | Phased | Correct |
| Easy regions | 0.00850 | 0.999 | 99.98 | 98.98 | 0.00930 | 0.795 | 99.95 | 99.16 |
| All difficult regions | 1.08 | 1.62 | 99.66 | 98.05 | 0.901 | 1.52 | 99.59 | 98.08 |
| Segmental duplications | 0.536 | 0.814 | 99.47 | 98.66 | 0.565 | 1.14 | 99.17 | 98.04 |
| Low mappability | 0.355 | 0.970 | 99.68 | 98.71 | 0.389 | 1.05 | 99.33 | 98.29 |
| Tandem repeats and homopolymers | 2.49 | 2.53 | 99.29 | 96.77 | 2.04 | 2.21 | 99.20 | 97.00 |
| Satellites | 2.00 | 1.79 | 98.44 | 96.67 | 2.32 | 2.37 | 98.04 | 95.71 |
| MHC | 0.196 | 0.128 | 99.88 | 99.75 | 0.216 | 0.157 | 99.95 | 99.79 |
| CMRG genes[*] | 0.158 | 0.088 | 99.92 | 99.83 | 0.260 | 0.155 | 99.82 | 99.67 |
| | PacBio Sequel II | | | | PacBio Revio | | | |
| Stratum | Switch | Hamming | Phased | Correct | Switch | Hamming | Phased | Correct |
| Easy regions | 0.00890 | 0.170 | 99.74 | 99.57 | 0.00790 | 0.203 | 99.84 | 99.64 |
| All difficult regions | 0.603 | 0.615 | 98.78 | 98.17 | 0.631 | 0.846 | 99.09 | 98.25 |
| Segmental duplications | 0.551 | 0.679 | 96.59 | 95.93 | 0.581 | 1.70 | 97.25 | 95.59 |
| Low mappability | 0.351 | 0.436 | 97.20 | 96.78 | 0.370 | 0.918 | 97.86 | 96.97 |
| Tandem repeats and homopolymers | 1.32 | 1.09 | 98.27 | 97.19 | 1.38 | 1.16 | 98.68 | 97.53 |
| Satellites | 2.09 | 1.85 | 95.55 | 93.79 | 3.24 | 5.51 | 96.79 | 91.46 |
| MHC | 0.148 | 0.177 | 99.89 | 99.72 | 0.256 | 0.177 | 99.93 | 99.75 |
| CMRG genes[*] | 0.160 | 0.156 | 99.17 | 99.02 | 0.194 | 0.111 | 99.40 | 99.29 |

**Supplementary Table 12. Variant calling and read haplotagging performance across different genomic regions.** P, precision; R, recall; F1, F1 score; Ph, heterozygous SNPs phased in blocks of $\geq 2$ SNPs; HR, read haplotagging recall.

(a) T2T-CHM13

| | ONT 4 kHz | | | | | ONT 5 kHz | | | | | PacBio Sequel II | | | | | PacBio Revio | | | | |
|---|---|---|---|---|---|---|---|---|---|---|---|---|---|---|---|---|---|---|---|---|
| Region / input | P | R | F1 | Ph | HR | P | R | F1 | Ph | HR | P | R | F1 | Ph | HR | P | R | F1 | Ph | HR |
| Whole genome | | | | | | | | | | | | | | | | | | | | |
| GIAB truth | – | – | – | 99.9 | 98.7 | – | – | – | 99.9 | 99.0 | – | – | – | 99.7 | 99.7 | – | – | – | 99.8 | 99.7 |
| Clair3 | 99.2 | 96.4 | 97.8 | 96.4 | 98.6 | 98.7 | 97.9 | 98.3 | 97.9 | 98.4 | 98.6 | 99.4 | 99.0 | 99.2 | 99.5 | 98.8 | 98.6 | 98.7 | 98.4 | 99.6 |
| DeepVariant | 99.2 | 98.4 | 98.8 | 98.4 | 98.4 | 99.2 | 98.5 | 98.8 | 98.4 | 98.8 | 99.0 | 99.4 | 99.2 | 99.2 | 99.6 | 99.0 | 99.4 | 99.2 | 99.3 | 99.5 |
| longcallD | 98.0 | 98.3 | 98.2 | 98.3 | 92.5 | 98.0 | 98.2 | 98.1 | 98.2 | 95.4 | 98.6 | 98.8 | 98.7 | 98.6 | 99.3 | 98.7 | 98.8 | 98.7 | 98.6 | 99.2 |
| Easy regions | | | | | | | | | | | | | | | | | | | | |
| GIAB truth | – | – | – | 100.0 | 98.8 | – | – | – | 100.0 | 99.2 | – | – | – | 99.7 | 99.8 | – | – | – | 99.8 | 99.9 |
| Clair3 | 99.8 | 98.0 | 98.9 | 98.0 | 98.8 | 99.8 | 99.2 | 99.5 | 99.1 | 98.6 | 99.7 | 100.0 | 99.8 | 99.7 | 99.7 | 99.7 | 99.2 | 99.5 | 99.1 | 99.8 |
| DeepVariant | 99.8 | 99.8 | 99.8 | 99.8 | 98.6 | 99.8 | 99.8 | 99.8 | 99.7 | 99.1 | 99.8 | 100.0 | 99.9 | 99.7 | 99.8 | 99.8 | 100.0 | 99.9 | 99.8 | 99.7 |
| longcallD | 99.6 | 99.6 | 99.6 | 99.6 | 92.8 | 99.5 | 99.4 | 99.5 | 99.3 | 95.6 | 99.7 | 99.7 | 99.7 | 99.5 | 99.5 | 99.7 | 99.7 | 99.7 | 99.6 | 99.4 |
| All difficult | | | | | | | | | | | | | | | | | | | | |
| GIAB truth | – | – | – | 99.7 | 95.0 | – | – | – | 99.6 | 93.2 | – | – | – | 99.0 | 94.6 | – | – | – | 99.3 | 94.9 |
| Clair3 | 96.6 | 90.5 | 93.4 | 90.4 | 93.3 | 94.5 | 93.2 | 93.8 | 92.9 | 91.8 | 94.6 | 97.5 | 96.1 | 96.7 | 93.9 | 95.3 | 96.1 | 95.7 | 95.5 | 93.2 |
| DeepVariant | 96.8 | 93.0 | 94.9 | 93.0 | 93.2 | 96.8 | 93.7 | 95.2 | 93.5 | 93.4 | 96.0 | 97.5 | 96.8 | 96.7 | 94.2 | 96.1 | 97.4 | 96.8 | 96.9 | 93.1 |
| longcallD | 91.9 | 93.5 | 92.7 | 93.4 | 85.6 | 91.8 | 93.9 | 92.8 | 93.7 | 88.8 | 94.3 | 95.3 | 94.8 | 94.6 | 93.2 | 94.5 | 95.2 | 94.8 | 94.7 | 93.2 |
| Segmental dup. | | | | | | | | | | | | | | | | | | | | |
| GIAB truth | – | – | – | 99.5 | 93.1 | – | – | – | 99.1 | 91.1 | – | – | – | 98.0 | 92.7 | – | – | – | 98.4 | 93.3 |
| Clair3 | 95.0 | 90.1 | 92.5 | 89.7 | 90.8 | 91.5 | 92.0 | 91.7 | 91.4 | 89.4 | 90.3 | 91.1 | 90.7 | 90.1 | 91.9 | 89.8 | 89.5 | 89.7 | 88.6 | 91.4 |
| DeepVariant | 94.6 | 92.7 | 93.7 | 92.4 | 90.5 | 94.3 | 91.6 | 92.9 | 91.0 | 91.3 | 93.0 | 91.5 | 92.2 | 90.4 | 92.3 | 93.3 | 91.0 | 92.2 | 90.1 | 91.3 |
| longcallD | 90.5 | 91.9 | 91.2 | 91.7 | 83.6 | 90.3 | 90.3 | 90.3 | 89.9 | 86.1 | 92.6 | 89.3 | 90.9 | 88.5 | 91.0 | 93.3 | 88.6 | 90.9 | 87.9 | 91.2 |
| Low mappability | | | | | | | | | | | | | | | | | | | | |
| GIAB truth | – | – | – | 99.7 | 89.8 | – | – | – | 99.3 | 86.4 | – | – | – | 97.9 | 86.7 | – | – | – | 98.5 | 89.1 |
| Clair3 | 97.4 | 91.6 | 94.4 | 91.3 | 87.0 | 95.7 | 94.5 | 95.1 | 94.0 | 84.9 | 95.3 | 95.4 | 95.3 | 93.9 | 85.7 | 95.7 | 93.6 | 94.6 | 92.4 | 85.7 |
| DeepVariant | 97.3 | 95.8 | 96.5 | 95.6 | 87.4 | 97.1 | 95.5 | 96.3 | 95.0 | 86.8 | 96.8 | 95.6 | 96.2 | 94.1 | 86.3 | 97.1 | 95.5 | 96.3 | 94.4 | 85.9 |
| longcallD | 94.8 | 95.4 | 95.1 | 95.2 | 81.6 | 95.0 | 94.4 | 94.7 | 94.1 | 82.4 | 96.1 | 94.2 | 95.1 | 92.8 | 84.7 | 96.4 | 94.2 | 95.3 | 93.2 | 85.6 |
| TR and homopol. | | | | | | | | | | | | | | | | | | | | |
| GIAB truth | – | – | – | 99.4 | 97.2 | – | – | – | 99.3 | 97.1 | – | – | – | 98.5 | 99.0 | – | – | – | 98.8 | 98.6 |
| Clair3 | 93.4 | 83.7 | 88.3 | 83.5 | 94.7 | 90.0 | 87.5 | 88.7 | 87.1 | 96.9 | 91.3 | 97.2 | 94.2 | 95.8 | 97.8 | 92.7 | 95.5 | 94.1 | 94.4 | 93.9 |
| DeepVariant | 94.4 | 85.8 | 89.9 | 85.7 | 97.4 | 94.3 | 88.0 | 91.1 | 87.6 | 97.2 | 93.3 | 96.9 | 95.1 | 95.5 | 97.8 | 93.3 | 97.0 | 95.1 | 96.0 | 98.2 |
| longcallD | 84.8 | 87.5 | 86.1 | 87.3 | 91.2 | 84.9 | 89.2 | 87.0 | 88.8 | 93.3 | 89.5 | 92.7 | 91.1 | 91.4 | 98.2 | 89.6 | 92.7 | 91.2 | 91.7 | 98.9 |
| Satellites | | | | | | | | | | | | | | | | | | | | |
| GIAB truth | – | – | – | 99.7 | 97.6 | – | – | – | 99.8 | 98.3 | – | – | – | 99.3 | 99.0 | – | – | – | 99.1 | 98.1 |
| Clair3 | 99.6 | 86.4 | 92.5 | 85.9 | 92.1 | 99.0 | 92.8 | 95.8 | 92.4 | 97.7 | 96.7 | 98.7 | 97.7 | 98.0 | 98.3 | 97.2 | 95.6 | 96.4 | 94.9 | 91.0 |
| DeepVariant | 97.6 | 98.5 | 98.0 | 98.1 | 98.4 | 98.6 | 98.4 | 98.5 | 98.0 | 98.3 | 97.1 | 99.0 | 98.0 | 98.3 | 98.4 | 99.0 | 99.1 | 99.0 | 98.4 | 97.9 |
| longcallD | 94.2 | 96.6 | 95.4 | 96.3 | 93.1 | 96.4 | 97.3 | 96.9 | 97.1 | 96.6 | 94.2 | 97.6 | 95.8 | 96.9 | 98.2 | 94.7 | 97.4 | 96.0 | 96.7 | 99.0 |
| MHC | | | | | | | | | | | | | | | | | | | | |
| GIAB truth | – | – | – | 100.0 | 99.8 | – | – | – | 100.0 | 99.8 | – | – | – | 99.9 | 100.0 | – | – | – | 99.9 | 99.9 |
| Clair3 | 99.4 | 95.8 | 97.6 | 95.8 | 99.3 | 99.2 | 98.0 | 98.6 | 98.0 | 99.5 | 99.1 | 99.2 | 99.1 | 99.1 | 100.0 | 99.3 | 98.9 | 99.1 | 98.8 | 99.9 |
| DeepVariant | 99.6 | 98.2 | 98.9 | 98.2 | 99.8 | 99.5 | 98.1 | 98.8 | 98.0 | 99.8 | 99.5 | 99.4 | 99.5 | 99.3 | 100.0 | 99.5 | 99.6 | 99.6 | 99.5 | 99.9 |
| longcallD | 98.5 | 96.8 | 97.6 | 96.8 | 97.1 | 98.6 | 96.3 | 97.4 | 96.3 | 98.9 | 98.9 | 94.3 | 96.5 | 94.2 | 99.6 | 98.8 | 95.3 | 97.0 | 95.3 | 99.4 |

(b) GRCh38

| | ONT 4 kHz | | | | | ONT 5 kHz | | | | | PacBio Sequel II | | | | | PacBio Revio | | | | |
|---|---|---|---|---|---|---|---|---|---|---|---|---|---|---|---|---|---|---|---|---|
| Region / input | P | R | F1 | Ph | HR | P | R | F1 | Ph | HR | P | R | F1 | Ph | HR | P | R | F1 | Ph | HR |
| Whole genome | | | | | | | | | | | | | | | | | | | | |
| GIAB truth | – | – | – | 99.9 | 98.0 | – | – | – | 99.9 | 98.2 | – | – | – | 99.7 | 98.9 | – | – | – | 99.8 | 98.9 |
| Clair3 | 99.0 | 97.8 | 98.4 | 97.8 | 98.3 | 98.4 | 98.5 | 98.5 | 98.4 | 97.9 | 98.3 | 99.0 | 98.7 | 98.8 | 98.7 | 98.4 | 98.8 | 98.6 | 98.7 | 98.8 |
| DeepVariant | 99.3 | 98.4 | 98.8 | 98.4 | 98.0 | 99.2 | 98.5 | 98.9 | 98.5 | 98.2 | 99.1 | 99.1 | 99.1 | 98.9 | 98.8 | 99.1 | 99.1 | 99.1 | 99.0 | 98.8 |
| longcallD | 97.8 | 98.3 | 98.1 | 98.3 | 92.1 | 97.8 | 98.3 | 98.0 | 98.3 | 94.4 | 98.6 | 98.8 | 98.7 | 98.6 | 98.6 | 98.6 | 98.8 | 98.7 | 98.7 | 98.4 |
| Easy regions | | | | | | | | | | | | | | | | | | | | |
| GIAB truth | – | – | – | 100.0 | 98.6 | – | – | – | 99.9 | 98.8 | – | – | – | 99.7 | 99.5 | – | – | – | 99.8 | 99.5 |
| Clair3 | 99.8 | 99.3 | 99.5 | 99.3 | 99.0 | 99.7 | 99.7 | 99.7 | 99.6 | 98.6 | 99.6 | 99.9 | 99.7 | 99.6 | 99.4 | 99.6 | 99.7 | 99.6 | 99.5 | 99.4 |
| DeepVariant | 99.8 | 99.8 | 99.8 | 99.8 | 98.6 | 99.9 | 99.8 | 99.8 | 99.7 | 98.9 | 99.8 | 99.9 | 99.9 | 99.6 | 99.4 | 99.8 | 99.9 | 99.9 | 99.7 | 99.4 |
| longcallD | 99.5 | 99.6 | 99.5 | 99.6 | 92.7 | 99.4 | 99.4 | 99.4 | 99.4 | 95.1 | 99.8 | 99.7 | 99.7 | 99.4 | 99.3 | 99.8 | 99.7 | 99.7 | 99.5 | 99.1 |
| All difficult | | | | | | | | | | | | | | | | | | | | |
| GIAB truth | – | – | – | 99.7 | 83.1 | – | – | – | 99.6 | 81.7 | – | – | – | 98.8 | 80.8 | – | – | – | 99.1 | 79.9 |
| Clair3 | 95.8 | 92.3 | 94.0 | 92.2 | 82.3 | 93.8 | 93.9 | 93.8 | 93.7 | 80.3 | 93.4 | 95.9 | 94.6 | 95.1 | 79.8 | 94.1 | 95.4 | 94.7 | 94.8 | 79.3 |
| DeepVariant | 96.9 | 93.0 | 94.9 | 92.9 | 82.8 | 96.7 | 93.8 | 95.3 | 93.7 | 80.3 | 96.4 | 96.1 | 96.2 | 95.3 | 80.1 | 96.4 | 96.3 | 96.3 | 95.7 | 79.7 |
| longcallD | 91.1 | 93.6 | 92.4 | 93.5 | 77.9 | 91.0 | 94.1 | 92.5 | 93.9 | 77.5 | 93.7 | 95.3 | 94.5 | 94.6 | 79.7 | 93.7 | 95.4 | 94.5 | 94.9 | 78.5 |
| Segmental dup. | | | | | | | | | | | | | | | | | | | | |
| GIAB truth | – | – | – | 99.5 | 76.0 | – | – | – | 99.2 | 75.5 | – | – | – | 96.6 | 75.0 | – | – | – | 97.2 | 74.5 |
| Clair3 | 91.4 | 91.8 | 91.6 | 91.5 | 74.7 | 89.8 | 93.2 | 91.5 | 92.7 | 73.2 | 87.6 | 91.4 | 89.4 | 90.0 | 73.9 | 87.5 | 90.9 | 89.2 | 89.7 | 73.8 |
| DeepVariant | 94.4 | 92.9 | 93.6 | 92.6 | 75.7 | 93.6 | 93.1 | 93.4 | 92.6 | 73.3 | 94.6 | 92.3 | 93.4 | 90.7 | 74.1 | 95.2 | 92.9 | 94.0 | 91.6 | 74.2 |
| longcallD | 89.5 | 92.3 | 90.9 | 92.1 | 71.8 | 89.0 | 91.7 | 90.3 | 91.2 | 70.6 | 91.7 | 89.1 | 90.4 | 88.2 | 73.8 | 90.8 | 89.7 | 90.2 | 89.0 | 72.7 |
| Low mappability | | | | | | | | | | | | | | | | | | | | |
| GIAB truth | – | – | – | 99.7 | 72.1 | – | – | – | 99.3 | 69.7 | – | – | – | 97.2 | 63.8 | – | – | – | 97.9 | 65.2 |
| Clair3 | 96.5 | 95.3 | 95.9 | 95.1 | 71.1 | 95.8 | 96.3 | 96.0 | 95.8 | 68.0 | 94.4 | 95.6 | 95.0 | 93.9 | 62.0 | 94.7 | 95.3 | 95.0 | 94.0 | 65.0 |
| DeepVariant | 97.2 | 96.1 | 96.7 | 96.0 | 71.4 | 96.8 | 96.3 | 96.5 | 95.8 | 67.9 | 97.4 | 96.2 | 96.8 | 94.3 | 62.8 | 97.6 | 96.4 | 97.0 | 95.0 | 65.3 |
| longcallD | 94.9 | 96.0 | 95.4 | 95.8 | 68.5 | 94.6 | 95.5 | 95.0 | 95.1 | 66.4 | 96.1 | 94.4 | 95.3 | 93.0 | 61.6 | 95.7 | 94.7 | 95.2 | 93.7 | 63.3 |
| TR and homopol. | | | | | | | | | | | | | | | | | | | | |
| GIAB truth | – | – | – | 99.3 | 78.3 | – | – | – | 99.2 | 81.5 | – | – | – | 98.3 | 74.7 | – | – | – | 98.7 | 74.7 |
| Clair3 | 92.9 | 84.9 | 88.7 | 84.7 | 78.1 | 88.9 | 87.8 | 88.3 | 87.4 | 81.4 | 89.4 | 93.0 | 91.2 | 91.6 | 74.3 | 90.8 | 92.1 | 91.5 | 91.1 | 73.8 |
| DeepVariant | 94.5 | 85.4 | 89.8 | 85.3 | 78.0 | 94.3 | 87.6 | 90.8 | 87.2 | 81.5 | 93.2 | 93.2 | 93.2 | 91.8 | 74.8 | 93.1 | 93.4 | 93.2 | 92.4 | 74.5 |
| longcallD | 83.3 | 87.4 | 85.3 | 87.1 | 72.0 | 83.4 | 89.0 | 86.1 | 88.6 | 78.0 | 88.4 | 92.6 | 90.4 | 91.2 | 74.0 | 88.6 | 92.6 | 90.5 | 91.6 | 73.6 |
| Satellites | | | | | | | | | | | | | | | | | | | | |
| GIAB truth | – | – | – | 98.4 | 70.3 | – | – | – | 98.0 | 73.9 | – | – | – | 95.5 | 73.0 | – | – | – | 96.8 | 68.8 |
| Clair3 | 96.8 | 87.3 | 91.8 | 85.8 | 70.3 | 81.8 | 89.2 | 85.3 | 87.4 | 73.6 | 97.5 | 90.7 | 94.0 | 88.7 | 73.0 | 96.5 | 88.7 | 92.4 | 86.4 | 68.8 |
| DeepVariant | 97.2 | 86.8 | 91.7 | 85.3 | 70.3 | 98.0 | 88.0 | 92.7 | 86.2 | 73.9 | 97.1 | 91.7 | 94.3 | 89.1 | 73.0 | 97.3 | 93.7 | 95.5 | 91.2 | 68.8 |
| longcallD | 95.6 | 86.6 | 90.9 | 85.1 | 64.9 | 96.0 | 87.3 | 91.5 | 85.6 | 71.0 | 97.1 | 92.6 | 94.8 | 90.5 | 73.0 | 97.7 | 91.7 | 94.6 | 89.7 | 68.8 |
| MHC | | | | | | | | | | | | | | | | | | | | |
| GIAB truth | – | – | – | 99.9 | 98.6 | – | – | – | 100.0 | 98.7 | – | – | – | 99.9 | 98.2 | – | – | – | 99.9 | 98.8 |
| Clair3 | 99.4 | 98.1 | 98.8 | 98.1 | 98.5 | 99.1 | 98.7 | 98.9 | 98.7 | 98.8 | 99.1 | 99.2 | 99.2 | 99.1 | 98.6 | 99.3 | 99.1 | 99.2 | 99.1 | 98.8 |
| DeepVariant | 99.6 | 98.6 | 99.1 | 98.6 | 98.6 | 99.6 | 98.3 | 99.0 | 98.3 | 98.8 | 99.5 | 99.2 | 99.3 | 99.2 | 98.6 | 99.5 | 99.3 | 99.4 | 99.2 | 98.8 |
| longcallD | 97.9 | 95.3 | 96.6 | 95.3 | 98.4 | 98.1 | 98.0 | 98.0 | 97.9 | 98.6 | 98.3 | 92.1 | 95.1 | 92.0 | 98.5 | 98.3 | 91.5 | 94.8 | 91.5 | 97.8 |

**Supplementary Table 13. Phasing performance across challenging medically relevant genes.**
Read recall, reads in all 269 genes placed on both references; CMRG benchmark, percentage of the gene covered by the CMRG v1.00 benchmark regions.

(a) 224 genes placed on both references with $\geq$2 SNPs on each

| | | Genes correctly phased (%) | | Phased SNPs (%) | | Switches | | Read recall (%) | |
|---|---|---|---|---|---|---|---|---|---|
| Platform | Phaser | T2T | GRCh38 | T2T | GRCh38 | T2T | GRCh38 | T2T | GRCh38 |
| ONT 4 kHz | WhatsHap | 98.2 | 95.1 | 99.98 | 99.93 | 4 | 18 | 99.27 | 98.54 |
| | LongPhase | 94.2 | 93.8 | 97.43 | 97.26 | 2 | 5 | 98.91 | 98.36 |
| | Margin | 96.4 | 96.4 | 99.71 | 99.44 | 4 | 4 | 99.27 | 98.63 |
| | HapCUT2 | 96.4 | 94.6 | 99.99 | 99.96 | 12 | 20 | 99.27 | 98.59 |
| ONT 5 kHz | WhatsHap | 96.4 | 92.9 | 99.96 | 99.85 | 6 | 25 | 99.25 | 98.69 |
| | LongPhase | 93.3 | 92.9 | 97.32 | 97.05 | 2 | 7 | 98.87 | 98.40 |
| | Margin | 92.0 | 92.4 | 99.72 | 99.31 | 2 | 6 | 99.25 | 98.69 |
| | HapCUT2 | 95.5 | 92.4 | 99.94 | 99.85 | 10 | 25 | 99.25 | 98.69 |
| PacBio Sequel II | WhatsHap | 88.4 | 85.7 | 99.74 | 99.25 | 6 | 22 | 99.38 | 98.59 |
| | LongPhase | 87.5 | 85.7 | 97.98 | 97.33 | 0 | 5 | 98.76 | 97.90 |
| | Margin | 81.7 | 80.4 | 99.70 | 99.22 | 2 | 2 | 99.37 | 98.58 |
| | HapCUT2 | 87.1 | 84.8 | 99.74 | 99.24 | 11 | 20 | 99.34 | 98.19 |
| | HiPhase | 88.4 | 87.5 | 99.48 | 99.20 | 5 | 6 | 99.38 | 98.62 |
| PacBio Revio | WhatsHap | 90.6 | 87.1 | 99.86 | 99.43 | 0 | 21 | 99.46 | 98.74 |
| | LongPhase | 87.9 | 87.5 | 98.02 | 97.55 | 0 | 5 | 99.01 | 98.17 |
| | Margin | 87.1 | 84.8 | 99.70 | 99.21 | 0 | 2 | 99.44 | 98.79 |
| | HapCUT2 | 89.7 | 88.4 | 99.87 | 99.43 | 6 | 15 | 99.46 | 98.70 |
| | HiPhase | 90.2 | 90.2 | 99.64 | 99.24 | 3 | 4 | 99.47 | 98.71 |

(b) Selected genes, WhatsHap

| | CMRG benchmark (%) | | SNPs | | Phased (%) | | Blocks | | Switches | | | Read recall (%) | |
|---|---|---|---|---|---|---|---|---|---|---|---|---|---|
| Platform / gene | T2T | GRCh38 | T2T | GRCh38 | T2T | GRCh38 | T2T | GRCh38 | T2T | GRCh38 | Reads | T2T | GRCh38 |
| ONT 4 kHz, WhatsHap | | | | | | | | | | | | | |
| *CBS* | 99.38 | 99.38 | 43 | 43 | 100.0 | 100.0 | 1 | 1 | 0 | 0 | 31 | 100.0 | 3.2 |
| *KCNE1* | 99.80 | 99.80 | 32 | 32 | 100.0 | 93.8 | 1 | 2 | 0 | 0 | 78 | 100.0 | 46.2 |
| *KMT2C* | 98.49 | 98.33 | 18 | 18 | 100.0 | 100.0 | 2 | 2 | 2 | 2 | 88 | 100.0 | 100.0 |
| *DNMT3L* | 99.36 | 99.36 | 17 | 17 | 100.0 | 100.0 | 1 | 1 | 2 | 2 | 19 | 100.0 | 78.9 |
| ONT 5 kHz, WhatsHap | | | | | | | | | | | | | |
| *CBS* | 99.38 | 99.38 | 43 | 43 | 100.0 | 100.0 | 1 | 1 | 0 | 2 | 32 | 100.0 | 25.0 |
| *KCNE1* | 99.80 | 99.80 | 32 | 32 | 100.0 | 75.0 | 1 | 1 | 0 | 0 | 64 | 100.0 | 51.6 |
| *KMT2C* | 98.49 | 98.33 | 18 | 18 | 100.0 | 100.0 | 3 | 3 | 2 | 2 | 107 | 99.1 | 99.1 |
| *DNMT3L* | 99.36 | 99.36 | 17 | 17 | 100.0 | 100.0 | 1 | 1 | 2 | 2 | 18 | 100.0 | 88.9 |
| PacBio Sequel II, WhatsHap | | | | | | | | | | | | | |
| *CBS* | 99.38 | 99.38 | 43 | 43 | 100.0 | 9.3 | 1 | 1 | 2 | 0 | 49 | 100.0 | 0.0 |
| *KCNE1* | 99.80 | 99.80 | 32 | 32 | 100.0 | 75.0 | 1 | 1 | 0 | 0 | 121 | 100.0 | 38.0 |
| *KMT2C* | 98.49 | 98.33 | 18 | 18 | 83.3 | 83.3 | 5 | 5 | 0 | 0 | 93 | 91.4 | 91.4 |
| *DNMT3L* | 99.36 | 99.36 | 17 | 17 | 100.0 | 100.0 | 1 | 1 | 2 | 2 | 18 | 100.0 | 88.9 |
| PacBio Revio, WhatsHap | | | | | | | | | | | | | |
| *CBS* | 99.38 | 99.38 | 43 | 43 | 100.0 | 44.2 | 1 | 1 | 0 | 0 | 36 | 100.0 | 0.0 |
| *KCNE1* | 99.80 | 99.80 | 32 | 32 | 100.0 | 68.8 | 1 | 1 | 0 | 0 | 92 | 100.0 | 40.2 |
| *KMT2C* | 98.49 | 98.33 | 18 | 18 | 100.0 | 100.0 | 6 | 6 | 0 | 0 | 101 | 95.0 | 95.0 |
| *DNMT3L* | 99.36 | 99.36 | 17 | 17 | 94.1 | 100.0 | 1 | 1 | 0 | 2 | 20 | 100.0 | 100.0 |

**Supplementary Table 14. Effects of additional variant types on phasing performance.**

(a) SNPs only and with heterozygous indels added, T2T-CHM13

| | | SNPs only | | | | | + het indels | | | | | | |
|---|---|---|---|---|---|---|---|---|---|---|---|---|---|
| | | Metrics on the SNPs | | | | | Metrics on the SNPs | | | | | Added indels (%) | |
| Platform | Phaser | Switch (%) | Hamming (%) | NG50 (Mb) | Phased (%) | Read recall (%) | Switch (%) | Hamming (%) | NG50 (Mb) | Phased (%) | Read recall (%) | Phased | Wrong |
| ONT 4 kHz | WhatsHap | 0.222 | 1.20 | 1.59 | 99.94 | 98.67 | 0.252 | 9.54 | 2.52 | 99.94 | 89.75 | 98.4 | 15.83 |
| | LongPhase | 0.0416 | 1.15 | 1.62 | 98.72 | 98.53 | 0.0464 | 3.10 | 2.17 | 98.61 | 96.28 | 61.3 | 3.40 |
| | Margin | 0.0228 | 0.150 | 0.796 | 99.19 | 99.63 | 0.0321 | 1.78 | 1.06 | 99.20 | 97.79 | 99.9 | 7.32 |
| | HapCUT2 | 0.223 | 1.36 | 1.61 | 99.96 | 98.53 | 0.192 | 7.20 | 2.52 | 99.97 | 92.29 | 97.9 | 13.11 |
| ONT 5 kHz | WhatsHap | 0.166 | 0.830 | 0.749 | 99.92 | 98.99 | 0.200 | 6.00 | 1.13 | 99.93 | 93.11 | 98.3 | 12.30 |
| | LongPhase | 0.0298 | 0.823 | 0.753 | 98.71 | 98.77 | 0.0393 | 2.83 | 1.01 | 98.59 | 96.53 | 62.4 | 2.96 |
| | Margin | 0.0149 | 0.106 | 0.463 | 99.20 | 99.63 | 0.0365 | 1.83 | 0.641 | 99.23 | 97.55 | 99.9 | 7.36 |
| | HapCUT2 | 0.177 | 0.852 | 0.758 | 99.93 | 98.89 | 0.150 | 4.50 | 1.14 | 99.95 | 94.80 | 97.8 | 10.29 |
| PacBio Sequel II | WhatsHap | 0.0986 | 0.201 | 0.214 | 99.74 | 99.66 | 0.124 | 1.35 | 0.312 | 99.80 | 98.35 | 99.6 | 2.57 |
| | LongPhase | 0.0184 | 0.146 | 0.215 | 99.45 | 99.62 | 0.0308 | 0.997 | 0.289 | 99.39 | 98.66 | 90.6 | 1.12 |
| | Margin | 0.00920 | 0.0314 | 0.170 | 99.04 | 99.76 | 0.0152 | 0.226 | 0.215 | 99.09 | 99.56 | 78.0 | 0.42 |
| | HapCUT2 | 0.136 | 0.217 | 0.215 | 99.76 | 99.65 | 0.127 | 0.910 | 0.312 | 99.81 | 98.82 | 99.7 | 1.65 |
| | HiPhase | 0.0336 | 0.131 | 0.213 | 99.29 | 99.68 | 0.0233 | 0.701 | 0.305 | 99.58 | 99.07 | 97.6 | 0.82 |
| PacBio Revio | WhatsHap | 0.0971 | 0.135 | 0.324 | 99.83 | 99.72 | 0.122 | 1.59 | 0.467 | 99.87 | 98.09 | 99.6 | 2.94 |
| | LongPhase | 0.0171 | 0.187 | 0.324 | 99.54 | 99.56 | 0.0310 | 1.23 | 0.433 | 99.49 | 98.27 | 89.3 | 1.40 |
| | Margin | 0.00880 | 0.0472 | 0.252 | 99.16 | 99.75 | 0.0174 | 0.489 | 0.345 | 99.20 | 99.20 | 88.4 | 0.72 |
| | HapCUT2 | 0.115 | 0.237 | 0.324 | 99.85 | 99.62 | 0.111 | 1.52 | 0.468 | 99.89 | 98.16 | 99.8 | 2.22 |
| | HiPhase | 0.0323 | 0.181 | 0.322 | 99.37 | 99.67 | 0.0227 | 1.01 | 0.459 | 99.66 | 98.75 | 97.2 | 1.14 |

(b) SNPs only and with heterozygous indels added, GRCh38

| | | SNPs only | | | | | + het indels | | | | | | |
|---|---|---|---|---|---|---|---|---|---|---|---|---|---|
| | | Metrics on the SNPs | | | | | Metrics on the SNPs | | | | | Added indels (%) | |
| Platform | Phaser | Switch (%) | Hamming (%) | NG50 (Mb) | Phased (%) | Read recall (%) | Switch (%) | Hamming (%) | NG50 (Mb) | Phased (%) | Read recall (%) | Phased | Wrong |
| ONT 4 kHz | WhatsHap | 0.231 | 1.13 | 1.55 | 99.93 | 97.99 | 0.256 | 7.57 | 2.44 | 99.94 | 91.05 | 98.3 | 14.45 |
| | LongPhase | 0.0424 | 1.56 | 1.58 | 98.65 | 97.41 | 0.0503 | 4.07 | 2.08 | 98.55 | 94.82 | 61.6 | 4.29 |
| | Margin | 0.0239 | 0.0686 | 0.773 | 99.17 | 99.01 | 0.0330 | 1.47 | 1.02 | 99.18 | 97.45 | 99.9 | 7.13 |
| | HapCUT2 | 0.230 | 1.43 | 1.57 | 99.96 | 97.68 | 0.197 | 6.86 | 2.44 | 99.97 | 91.88 | 97.8 | 12.94 |
| ONT 5 kHz | WhatsHap | 0.193 | 0.995 | 0.736 | 99.91 | 98.16 | 0.223 | 4.66 | 1.07 | 99.93 | 94.00 | 98.3 | 11.03 |
| | LongPhase | 0.0318 | 0.826 | 0.742 | 98.65 | 98.19 | 0.0415 | 2.44 | 0.963 | 98.52 | 96.27 | 62.6 | 2.73 |
| | Margin | 0.0178 | 0.0904 | 0.454 | 99.19 | 98.99 | 0.0382 | 1.85 | 0.606 | 99.21 | 96.88 | 99.9 | 7.59 |
| | HapCUT2 | 0.201 | 1.07 | 0.747 | 99.93 | 98.06 | 0.168 | 3.79 | 1.08 | 99.95 | 94.87 | 97.8 | 9.74 |
| PacBio Sequel II | WhatsHap | 0.131 | 0.275 | 0.210 | 99.69 | 98.87 | 0.157 | 1.15 | 0.295 | 99.75 | 97.91 | 99.5 | 2.69 |
| | LongPhase | 0.0308 | 0.218 | 0.215 | 99.07 | 98.85 | 0.0454 | 1.07 | 0.285 | 99.00 | 97.81 | 89.5 | 1.21 |
| | Margin | 0.0138 | 0.167 | 0.168 | 98.99 | 98.92 | 0.0184 | 0.326 | 0.210 | 99.04 | 98.78 | 77.4 | 0.54 |
| | HapCUT2 | 0.164 | 0.388 | 0.212 | 99.71 | 98.80 | 0.151 | 1.13 | 0.295 | 99.77 | 97.92 | 99.6 | 1.99 |
| | HiPhase | 0.0392 | 0.151 | 0.212 | 99.27 | 98.96 | 0.0254 | 0.642 | 0.295 | 99.56 | 98.44 | 97.3 | 0.80 |
| PacBio Revio | WhatsHap | 0.138 | 0.338 | 0.318 | 99.79 | 98.88 | 0.164 | 1.72 | 0.448 | 99.83 | 97.25 | 99.5 | 3.44 |
| | LongPhase | 0.0283 | 0.399 | 0.321 | 99.15 | 98.67 | 0.0424 | 1.19 | 0.420 | 99.08 | 97.67 | 88.2 | 1.44 |
| | Margin | 0.0133 | 0.0908 | 0.248 | 99.12 | 99.02 | 0.0207 | 0.356 | 0.336 | 99.16 | 98.74 | 87.8 | 0.59 |
| | HapCUT2 | 0.146 | 0.299 | 0.319 | 99.81 | 98.93 | 0.133 | 1.03 | 0.448 | 99.85 | 98.00 | 99.7 | 1.87 |
| | HiPhase | 0.0390 | 0.142 | 0.319 | 99.34 | 99.02 | 0.0263 | 0.601 | 0.443 | 99.62 | 98.49 | 96.9 | 0.80 |

(c) With all heterozygous variants added, T2T-CHM13

| | | + all het variants | | | | | | | | |
|---|---|---|---|---|---|---|---|---|---|---|
| | | Metrics on the SNPs | | | | | Added indels (%) | | Other (%) | |
| Platform | Phaser | Switch (%) | Hamming (%) | NG50 (Mb) | Phased (%) | Read recall (%) | Phased | Wrong | Phased | Wrong |
| ONT 4 kHz | WhatsHap | 0.269 | 14.4 | 3.29 | 99.94 | 84.59 | 86.1 | 24.23 | 73.3 | 25.98 |
| | LongPhase | 0.0497 | 5.15 | 2.36 | 98.56 | 94.15 | 51.1 | 9.68 | 59.1 | 38.26 |
| | Margin | 0.0355 | 2.76 | 1.18 | 99.21 | 96.73 | 99.9 | 14.41 | 43.6 | 8.89 |
| | HapCUT2 | 0.242 | 11.3 | 3.30 | 99.96 | 87.67 | 96.9 | 20.49 | 85.6 | 34.79 |
| ONT 5 kHz | WhatsHap | 0.225 | 9.70 | 1.40 | 99.94 | 89.06 | 86.0 | 20.12 | 75.6 | 21.41 |
| | LongPhase | 0.0428 | 3.10 | 1.06 | 98.52 | 96.10 | 52.3 | 8.03 | 63.1 | 34.83 |
| | Margin | 0.0437 | 2.74 | 0.706 | 99.23 | 96.42 | 99.8 | 14.22 | 46.0 | 7.66 |
| | HapCUT2 | 0.207 | 8.30 | 1.40 | 99.94 | 90.67 | 96.8 | 17.00 | 85.0 | 33.36 |
| PacBio Sequel II | WhatsHap | 0.172 | 3.56 | 0.356 | 99.82 | 95.78 | 87.0 | 10.27 | 77.0 | 13.39 |
| | LongPhase | 0.0430 | 1.52 | 0.302 | 99.29 | 97.88 | 75.9 | 6.65 | 81.1 | 30.18 |
| | Margin | 0.0195 | 0.411 | 0.232 | 99.10 | 99.37 | 70.2 | 3.42 | 46.5 | 3.66 |
| | HapCUT2 | 0.187 | 2.33 | 0.357 | 99.82 | 97.20 | 99.5 | 7.38 | 86.8 | 28.59 |
| | HiPhase | 0.0243 | 1.10 | 0.341 | 99.71 | 98.57 | 91.1 | 1.94 | 76.5 | 1.70 |
| PacBio Revio | WhatsHap | 0.163 | 4.30 | 0.545 | 99.88 | 94.90 | 87.0 | 10.88 | 77.1 | 13.43 |
| | LongPhase | 0.0412 | 2.03 | 0.460 | 99.40 | 97.28 | 74.9 | 7.12 | 81.7 | 30.05 |
| | Margin | 0.0225 | 0.829 | 0.371 | 99.21 | 98.83 | 78.5 | 2.35 | 46.9 | 3.62 |
| | HapCUT2 | 0.170 | 3.05 | 0.544 | 99.89 | 96.41 | 99.4 | 7.00 | 87.7 | 29.11 |
| | HiPhase | 0.0235 | 1.41 | 0.518 | 99.79 | 98.31 | 90.6 | 2.09 | 78.7 | 2.21 |

(d) With all heterozygous variants added, GRCh38

| | | + all het variants | | | | | | | | |
|---|---|---|---|---|---|---|---|---|---|---|
| | | Metrics on the SNPs | | | | | Added indels (%) | | Other (%) | |
| Platform | Phaser | Switch (%) | Hamming (%) | NG50 (Mb) | Phased (%) | Read recall (%) | Phased | Wrong | Phased | Wrong |
| ONT 4 kHz | WhatsHap | 0.285 | 13.9 | 3.05 | 99.94 | 84.47 | 84.7 | 24.53 | 73.1 | 25.90 |
| | LongPhase | 0.0542 | 5.59 | 2.30 | 98.50 | 93.19 | 50.2 | 10.72 | 60.3 | 37.35 |
| | Margin | 0.0365 | 2.07 | 1.17 | 99.18 | 96.76 | 99.9 | 14.77 | 42.0 | 7.54 |
| | HapCUT2 | 0.258 | 13.1 | 3.03 | 99.96 | 85.38 | 96.8 | 22.41 | 85.5 | 35.13 |
| ONT 5 kHz | WhatsHap | 0.256 | 9.64 | 1.33 | 99.94 | 88.62 | 84.6 | 20.61 | 75.0 | 21.93 |
| | LongPhase | 0.0453 | 3.31 | 1.04 | 98.45 | 95.24 | 51.4 | 8.95 | 63.5 | 34.69 |
| | Margin | 0.0466 | 2.98 | 0.684 | 99.22 | 95.67 | 99.8 | 15.25 | 44.4 | 7.07 |
| | HapCUT2 | 0.235 | 7.85 | 1.33 | 99.94 | 90.45 | 96.8 | 17.08 | 85.2 | 33.55 |
| PacBio Sequel II | WhatsHap | 0.206 | 3.16 | 0.341 | 99.77 | 95.43 | 85.5 | 10.90 | 75.9 | 14.15 |
| | LongPhase | 0.0574 | 1.38 | 0.297 | 98.88 | 97.22 | 73.3 | 7.23 | 77.6 | 31.35 |
| | Margin | 0.0226 | 0.529 | 0.226 | 99.05 | 98.57 | 68.5 | 3.57 | 44.8 | 4.14 |
| | HapCUT2 | 0.220 | 2.57 | 0.341 | 99.78 | 96.24 | 99.4 | 8.00 | 87.4 | 29.19 |
| | HiPhase | 0.0258 | 1.01 | 0.331 | 99.71 | 98.01 | 89.8 | 1.66 | 75.5 | 1.41 |
| PacBio Revio | WhatsHap | 0.208 | 4.11 | 0.527 | 99.84 | 94.46 | 85.5 | 11.89 | 76.1 | 15.08 |
| | LongPhase | 0.0530 | 1.93 | 0.442 | 98.98 | 96.72 | 72.6 | 7.89 | 78.6 | 31.06 |
| | Margin | 0.0265 | 0.658 | 0.359 | 99.17 | 98.42 | 76.5 | 2.23 | 44.6 | 4.10 |
| | HapCUT2 | 0.203 | 3.50 | 0.524 | 99.85 | 95.30 | 99.2 | 7.51 | 87.6 | 29.81 |
| | HiPhase | 0.0256 | 1.38 | 0.504 | 99.77 | 97.63 | 89.5 | 2.24 | 78.0 | 2.03 |

**Supplementary Table 15. Effects of allele-specific methylation on phasing performance.**
5mC, 5-methylcytosine.

(a) Performance comparison with and without MethPhaser, T2T-CHM13

| | | Phaser alone | | | + MethPhaser | | |
|---|---|---|---|---|---|---|---|
| Platform | Phaser | Switch (%) | NG50 (Mb) | Phased (%) | Switch (%) | NG50 (Mb) | Phased (%) |
| ONT 4 kHz | WhatsHap | 0.222 | 1.59 | 99.94 | 0.226 | 2.07 | 99.94 |
| | LongPhase | 0.0416 | 1.62 | 98.72 | 0.0458 | 2.07 | 98.72 |
| | Margin | 0.0228 | 0.796 | 99.19 | 0.0248 | 0.893 | 99.19 |
| | HapCUT2 | 0.223 | 1.61 | 99.96 | 0.227 | 2.09 | 99.96 |
| ONT 5 kHz | WhatsHap | 0.166 | 0.749 | 99.92 | 0.173 | 1.02 | 99.92 |
| | LongPhase | 0.0298 | 0.753 | 98.71 | 0.0364 | 1.02 | 98.71 |
| | Margin | 0.0149 | 0.463 | 99.20 | 0.0173 | 0.518 | 99.20 |
| | HapCUT2 | 0.177 | 0.758 | 99.93 | 0.183 | 1.02 | 99.93 |
| PacBio Revio | WhatsHap | 0.0971 | 0.324 | 99.83 | 0.110 | 0.362 | 99.83 |
| | LongPhase | 0.0171 | 0.324 | 99.54 | 0.0299 | 0.361 | 99.54 |
| | Margin | 0.00880 | 0.252 | 99.16 | 0.0104 | 0.257 | 99.16 |
| | HapCUT2 | 0.115 | 0.324 | 99.85 | 0.128 | 0.364 | 99.85 |
| | HiPhase | 0.0323 | 0.322 | 99.37 | 0.0450 | 0.361 | 99.37 |

(b) Performance comparison with and without MethPhaser, GRCh38

| | | Phaser alone | | | + MethPhaser | | |
|---|---|---|---|---|---|---|---|
| Platform | Phaser | Switch (%) | NG50 (Mb) | Phased (%) | Switch (%) | NG50 (Mb) | Phased (%) |
| ONT 4 kHz | WhatsHap | 0.231 | 1.55 | 99.93 | 0.237 | 2.62 | 99.93 |
| | LongPhase | 0.0424 | 1.58 | 98.65 | 0.0483 | 2.63 | 98.65 |
| | Margin | 0.0239 | 0.773 | 99.17 | 0.0282 | 0.976 | 99.17 |
| | HapCUT2 | 0.230 | 1.57 | 99.96 | 0.236 | 2.62 | 99.96 |
| ONT 5 kHz | WhatsHap | 0.193 | 0.736 | 99.91 | 0.204 | 1.39 | 99.91 |
| | LongPhase | 0.0318 | 0.742 | 98.65 | 0.0428 | 1.39 | 98.65 |
| | Margin | 0.0178 | 0.454 | 99.19 | 0.0233 | 0.624 | 99.19 |
| | HapCUT2 | 0.201 | 0.747 | 99.93 | 0.212 | 1.41 | 99.93 |
| PacBio Revio | WhatsHap | 0.138 | 0.318 | 99.79 | 0.169 | 0.417 | 99.79 |
| | LongPhase | 0.0283 | 0.321 | 99.15 | 0.0589 | 0.420 | 99.15 |
| | Margin | 0.0133 | 0.248 | 99.12 | 0.0206 | 0.268 | 99.12 |
| | HapCUT2 | 0.146 | 0.319 | 99.81 | 0.176 | 0.419 | 99.81 |
| | HiPhase | 0.0390 | 0.319 | 99.34 | 0.0691 | 0.420 | 99.34 |

(c) Performance comparison with and without modcall, T2T-CHM13

| | | Phaser alone | | | + 5mC | | | Allele-specific 5mC sites | | | |
|---|---|---|---|---|---|---|---|---|---|---|---|
| Platform | Phaser | Switch (%) | NG50 (Mb) | Phased (%) | Switch (%) | NG50 (Mb) | Phased (%) | Sites | Phased | Phased (%) | Unphased |
| ONT 4 kHz | LongPhase | 0.0416 | 1.62 | 98.72 | 0.0431 | 2.76 | 98.71 | 396,598 | 349,030 | 88.0 | 47,568 |
| ONT 5 kHz | LongPhase | 0.0298 | 0.753 | 98.71 | 0.0315 | 1.11 | 98.69 | 385,054 | 331,518 | 86.1 | 53,536 |
| PacBio Revio | LongPhase | 0.0171 | 0.324 | 99.54 | 0.0167 | 0.329 | 99.54 | 32,608 | 22,122 | 67.8 | 10,486 |

(d) Performance comparison with and without modcall, GRCh38

| | | Phaser alone | | | + 5mC | | | Allele-specific 5mC sites | | | |
|---|---|---|---|---|---|---|---|---|---|---|---|
| Platform | Phaser | Switch (%) | NG50 (Mb) | Phased (%) | Switch (%) | NG50 (Mb) | Phased (%) | Sites | Phased | Phased (%) | Unphased |
| ONT 4 kHz | LongPhase | 0.0424 | 1.58 | 98.65 | 0.0421 | 2.57 | 98.65 | 385,880 | 346,278 | 89.7 | 39,602 |
| ONT 5 kHz | LongPhase | 0.0318 | 0.742 | 98.65 | 0.0342 | 1.07 | 98.64 | 369,526 | 327,790 | 88.7 | 41,736 |
| PacBio Revio | LongPhase | 0.0283 | 0.321 | 99.15 | 0.0284 | 0.326 | 99.14 | 30,012 | 21,918 | 73.0 | 8,094 |

**Supplementary Table 16. Performance comparison between alignment-based and assembly-based phasing methods.** hifiasm, assembly without parental data.

(a) T2T-CHM13

| Platform | Method | Switch (%) | Hamming (%) | NG50 (Mb) | Correct (%) | Haplotagged reads (%) | Read recall (%) |
| --- | --- | --- | --- | --- | --- | --- | --- |
| ONT 4 kHz | hifiasm + WhatsHap | 0.0893 | 0.878 | 0.875 | 96.11 | 66.7 | 97.33 |
| | hifiasm + LongPhase | 0.0153 | 0.414 | 0.875 | 95.75 | 66.6 | 97.69 |
| | hifiasm + Margin | 0.00810 | 0.0843 | 0.525 | 96.44 | 66.5 | 98.05 |
| | hifiasm + HapCUT2 | 0.103 | 0.511 | 0.876 | 96.47 | 66.7 | 97.72 |
| | hifiasm (dipcall) | 0.163 | 30.7 | 10.2 | 67.18 | 66.9 | 66.46 |
| | hifiasm trio (dipcall) | 0.0234 | 0.0183 | 150 | 97.44 | 67.2 | 98.51 |
| | DeepVariant + WhatsHap | 0.0266 | 1.31 | 1.55 | 97.06 | 69.2 | 98.36 |
| | DeepVariant + LongPhase | 0.0100 | 1.49 | 1.56 | 96.43 | 69.0 | 98.21 |
| | DeepVariant + Margin | 0.00640 | 0.140 | 0.772 | 98.03 | 68.9 | 99.58 |
| | DeepVariant + HapCUT2 | 0.0621 | 1.41 | 1.55 | 96.97 | 69.2 | 98.32 |
| ONT 5 kHz | hifiasm + WhatsHap | 0.101 | 0.425 | 0.296 | 89.09 | 56.0 | 91.81 |
| | hifiasm + LongPhase | 0.0203 | 0.403 | 0.297 | 88.24 | 55.8 | 91.68 |
| | hifiasm + Margin | 0.00860 | 0.0588 | 0.211 | 88.97 | 55.8 | 92.14 |
| | hifiasm + HapCUT2 | 0.122 | 0.457 | 0.298 | 89.07 | 56.0 | 91.77 |
| | hifiasm (dipcall) | 0.228 | 19.7 | 1.09 | 71.92 | 56.3 | 71.79 |
| | DeepVariant + WhatsHap | 0.0339 | 0.840 | 0.741 | 97.61 | 62.7 | 98.84 |
| | DeepVariant + LongPhase | 0.00870 | 0.648 | 0.739 | 97.27 | 62.6 | 98.94 |
| | DeepVariant + Margin | 0.00800 | 0.217 | 0.459 | 98.01 | 62.3 | 99.47 |
| | DeepVariant + HapCUT2 | 0.0722 | 1.12 | 0.750 | 97.33 | 62.7 | 98.52 |
| PacBio Sequel II | hifiasm + WhatsHap | 0.0772 | 0.150 | 0.199 | 98.51 | 75.8 | 99.28 |
| | hifiasm + LongPhase | 0.0138 | 0.126 | 0.200 | 98.29 | 75.7 | 99.23 |
| | hifiasm + Margin | 0.00690 | 0.0324 | 0.158 | 98.05 | 75.1 | 99.33 |
| | hifiasm + HapCUT2 | 0.112 | 0.163 | 0.200 | 98.51 | 75.8 | 99.28 |
| | hifiasm + HiPhase | 0.0269 | 0.0848 | 0.199 | 98.18 | 75.7 | 99.31 |
| | hifiasm (dipcall) | 0.442 | 42.6 | 33.3 | 56.75 | 77.9 | 56.25 |
| | hifiasm trio (dipcall) | 0.0645 | 0.0587 | 150 | 98.92 | 78.0 | 99.39 |
| | Verkko trio (dipcall) | 0.0616 | 0.0549 | 150 | 96.74 | 73.5 | 96.37 |
| | DeepVariant + WhatsHap | 0.0598 | 0.193 | 0.216 | 99.03 | 76.7 | 99.59 |
| | DeepVariant + LongPhase | 0.0106 | 0.166 | 0.216 | 98.85 | 76.6 | 99.55 |
| | DeepVariant + Margin | 0.00930 | 0.0589 | 0.170 | 98.71 | 76.0 | 99.70 |
| | DeepVariant + HapCUT2 | 0.110 | 0.288 | 0.217 | 98.95 | 76.7 | 99.49 |
| | DeepVariant + HiPhase | 0.0293 | 0.153 | 0.214 | 98.72 | 76.6 | 99.61 |
| PacBio Revio | hifiasm + WhatsHap | 0.0743 | 0.107 | 0.296 | 98.49 | 76.0 | 99.26 |
| | hifiasm + LongPhase | 0.0124 | 0.160 | 0.296 | 98.19 | 75.9 | 99.15 |
| | hifiasm + Margin | 0.00670 | 0.0396 | 0.232 | 98.00 | 75.5 | 99.30 |
| | hifiasm + HapCUT2 | 0.0947 | 0.184 | 0.296 | 98.43 | 76.0 | 99.19 |
| | hifiasm + HiPhase | 0.0275 | 0.0958 | 0.296 | 98.10 | 76.0 | 99.27 |
| | hifiasm (dipcall) | 0.323 | 41.5 | 33.9 | 57.77 | 77.4 | 56.77 |
| | hifiasm trio (dipcall) | 0.0385 | 0.0318 | 150 | 98.81 | 77.5 | 99.37 |
| | Verkko trio (dipcall) | 0.0442 | 0.0371 | 150 | 97.42 | 75.3 | 97.78 |
| | DeepVariant + WhatsHap | 0.0595 | 0.332 | 0.328 | 98.96 | 77.0 | 99.48 |
| | DeepVariant + LongPhase | 0.0130 | 0.213 | 0.326 | 98.86 | 76.8 | 99.48 |
| | DeepVariant + Margin | 0.00940 | 0.0581 | 0.253 | 98.80 | 76.4 | 99.71 |
| | DeepVariant + HapCUT2 | 0.0981 | 0.550 | 0.329 | 98.75 | 77.0 | 99.27 |
| | DeepVariant + HiPhase | 0.0286 | 0.141 | 0.323 | 98.79 | 76.8 | 99.65 |

(b) GRCh38

| Platform | Method | Switch (%) | Hamming (%) | NG50 (Mb) | Correct (%) | Haplotagged reads (%) | Read recall (%) |
|---|---|---|---|---|---|---|---|
| ONT 4 kHz | hifiasm + WhatsHap | 0.0933 | 0.723 | 0.866 | 96.37 | 67.1 | 96.81 |
| | hifiasm + LongPhase | 0.0150 | 0.434 | 0.878 | 95.79 | 67.0 | 97.02 |
| | hifiasm + Margin | 0.00910 | 0.0557 | 0.523 | 96.56 | 66.9 | 97.41 |
| | hifiasm + HapCUT2 | 0.110 | 0.617 | 0.869 | 96.49 | 67.1 | 96.95 |
| | hifiasm (dipcall) | 0.164 | 30.8 | 10.3 | 67.05 | 67.3 | 65.96 |
| | hifiasm trio (dipcall) | 0.0234 | 0.0182 | 145 | 97.56 | 67.6 | 97.85 |
| | DeepVariant + WhatsHap | 0.0215 | 1.03 | 1.49 | 97.36 | 69.6 | 97.98 |
| | DeepVariant + LongPhase | 0.00650 | 1.04 | 1.52 | 96.86 | 69.4 | 97.91 |
| | DeepVariant + Margin | 0.00590 | 0.207 | 0.755 | 97.99 | 69.3 | 98.83 |
| | DeepVariant + HapCUT2 | 0.0538 | 0.959 | 1.50 | 97.43 | 69.6 | 98.12 |
| ONT 5 kHz | hifiasm + WhatsHap | 0.116 | 0.471 | 0.299 | 89.29 | 55.5 | 91.25 |
| | hifiasm + LongPhase | 0.0172 | 0.414 | 0.299 | 88.46 | 55.3 | 91.17 |
| | hifiasm + Margin | 0.0103 | 0.0539 | 0.211 | 89.21 | 55.3 | 91.61 |
| | hifiasm + HapCUT2 | 0.138 | 0.448 | 0.301 | 89.33 | 55.5 | 91.27 |
| | hifiasm (dipcall) | 0.229 | 19.7 | 1.10 | 71.96 | 55.8 | 71.45 |
| | DeepVariant + WhatsHap | 0.0293 | 0.860 | 0.723 | 97.65 | 62.1 | 98.19 |
| | DeepVariant + LongPhase | 0.00830 | 0.544 | 0.729 | 97.40 | 61.9 | 98.42 |
| | DeepVariant + Margin | 0.00650 | 0.170 | 0.448 | 98.11 | 61.7 | 98.86 |
| | DeepVariant + HapCUT2 | 0.0711 | 0.802 | 0.730 | 97.70 | 62.0 | 98.19 |
| PacBio Sequel II | hifiasm + WhatsHap | 0.107 | 0.161 | 0.197 | 98.61 | 76.3 | 98.61 |
| | hifiasm + LongPhase | 0.0218 | 0.115 | 0.199 | 98.11 | 76.2 | 98.60 |
| | hifiasm + Margin | 0.0115 | 0.144 | 0.156 | 98.01 | 75.7 | 98.58 |
| | hifiasm + HapCUT2 | 0.141 | 0.202 | 0.198 | 98.59 | 76.3 | 98.61 |
| | hifiasm + HiPhase | 0.0335 | 0.115 | 0.199 | 98.28 | 76.3 | 98.64 |
| | hifiasm (dipcall) | 0.441 | 42.7 | 33.2 | 56.63 | 78.5 | 55.83 |
| | hifiasm trio (dipcall) | 0.0633 | 0.0578 | 145 | 99.04 | 78.5 | 98.77 |
| | Verkko trio (dipcall) | 0.0606 | 0.0549 | 145 | 96.84 | 74.1 | 95.77 |
| | DeepVariant + WhatsHap | 0.0554 | 0.315 | 0.212 | 98.55 | 77.2 | 98.79 |
| | DeepVariant + LongPhase | 0.0109 | 0.262 | 0.215 | 98.29 | 77.1 | 98.79 |
| | DeepVariant + Margin | 0.00810 | 0.0883 | 0.168 | 98.39 | 76.4 | 98.97 |
| | DeepVariant + HapCUT2 | 0.0992 | 0.420 | 0.212 | 98.45 | 77.2 | 98.70 |
| | DeepVariant + HiPhase | 0.0181 | 0.115 | 0.212 | 98.47 | 77.1 | 98.96 |
| PacBio Revio | hifiasm + WhatsHap | 0.110 | 0.180 | 0.292 | 98.52 | 76.6 | 98.59 |
| | hifiasm + LongPhase | 0.0180 | 0.226 | 0.294 | 97.91 | 76.5 | 98.42 |
| | hifiasm + Margin | 0.0100 | 0.0279 | 0.230 | 98.08 | 76.1 | 98.67 |
| | hifiasm + HapCUT2 | 0.125 | 0.214 | 0.293 | 98.50 | 76.6 | 98.57 |
| | hifiasm + HiPhase | 0.0332 | 0.0600 | 0.294 | 98.25 | 76.5 | 98.68 |
| | hifiasm (dipcall) | 0.323 | 41.6 | 33.8 | 57.65 | 78.0 | 56.39 |
| | hifiasm trio (dipcall) | 0.0381 | 0.0310 | 145 | 98.96 | 78.0 | 98.77 |
| | Verkko trio (dipcall) | 0.0444 | 0.0368 | 145 | 97.56 | 75.9 | 97.18 |
| | DeepVariant + WhatsHap | 0.0563 | 0.384 | 0.322 | 98.59 | 77.5 | 98.76 |
| | DeepVariant + LongPhase | 0.0127 | 0.365 | 0.323 | 98.29 | 77.4 | 98.69 |
| | DeepVariant + Margin | 0.00960 | 0.159 | 0.249 | 98.45 | 76.9 | 98.95 |
| | DeepVariant + HapCUT2 | 0.0879 | 0.413 | 0.324 | 98.57 | 77.5 | 98.71 |
| | DeepVariant + HiPhase | 0.0194 | 0.201 | 0.320 | 98.49 | 77.3 | 98.93 |

(c) The same SNPs, T2T-CHM13

| | | | | Switch error rate (%) | | | Hamming error rate (%) | | |
|---|---|---|---|---|---|---|---|---|---|
| Platform | Assembly | Read-based method | Common SNPs | Assembly | In read-based blocks | Read-based | Assembly | In read-based blocks | Read-based |
| ONT 4 kHz | hifiasm trio | WhatsHap | 2,159,055 | 0.0206 | 0.0171 | 0.0885 | 0.0166 | 0.0128 | 0.5619 |
| | | LongPhase | 2,131,831 | 0.0092 | 0.0059 | 0.0157 | 0.0092 | 0.0056 | 0.4127 |
| | | Margin | 2,141,511 | 0.0133 | 0.0058 | 0.0081 | 0.0113 | 0.0042 | 0.0841 |
| | | HapCUT2 | 2,159,458 | 0.0209 | 0.0174 | 0.1020 | 0.0167 | 0.0130 | 0.2989 |
| | | DeepVariant + LongPhase | 2,117,521 | 0.0082 | 0.0053 | 0.0050 | 0.0083 | 0.0070 | 1.4849 |
| PacBio Sequel II | hifiasm trio | WhatsHap | 2,174,974 | 0.0205 | 0.0041 | 0.0800 | 0.0352 | 0.0123 | 0.1848 |
| | | LongPhase | 2,168,925 | 0.0197 | 0.0033 | 0.0131 | 0.0348 | 0.0116 | 0.1358 |
| | | Margin | 2,166,749 | 0.0641 | 0.0025 | 0.0071 | 0.0581 | 0.0108 | 0.0519 |
| | | HapCUT2 | 2,175,209 | 0.0205 | 0.0041 | 0.1142 | 0.0352 | 0.0123 | 0.1968 |
| | | HiPhase | 2,165,583 | 0.0201 | 0.0035 | 0.0269 | 0.0347 | 0.0118 | 0.0848 |
| | | DeepVariant + LongPhase | 2,162,048 | 0.0237 | 0.0047 | 0.0064 | 0.0358 | 0.0136 | 0.1559 |
| | Verkko trio | WhatsHap | 2,129,177 | 0.0319 | 0.0140 | 0.0810 | 0.0388 | 0.0247 | 0.1520 |
| | | LongPhase | 2,122,873 | 0.0309 | 0.0133 | 0.0127 | 0.0381 | 0.0239 | 0.0967 |
| | | Margin | 2,119,133 | 0.0612 | 0.0077 | 0.0073 | 0.0535 | 0.0179 | 0.0412 |
| | | HapCUT2 | 2,129,438 | 0.0317 | 0.0138 | 0.1161 | 0.0388 | 0.0245 | 0.1843 |
| | | HiPhase | 2,119,557 | 0.0314 | 0.0133 | 0.0275 | 0.0378 | 0.0239 | 0.0523 |
| | | DeepVariant + LongPhase | 2,115,634 | 0.0353 | 0.0143 | 0.0057 | 0.0399 | 0.0250 | 0.1500 |
| PacBio Revio | hifiasm trio | WhatsHap | 2,173,573 | 0.0142 | 0.0030 | 0.0744 | 0.0189 | 0.0042 | 0.1034 |
| | | LongPhase | 2,167,477 | 0.0138 | 0.0026 | 0.0123 | 0.0185 | 0.0038 | 0.1542 |
| | | Margin | 2,164,028 | 0.0377 | 0.0015 | 0.0066 | 0.0306 | 0.0021 | 0.0253 |
| | | HapCUT2 | 2,173,873 | 0.0144 | 0.0031 | 0.0954 | 0.0190 | 0.0045 | 0.1651 |
| | | HiPhase | 2,164,227 | 0.0139 | 0.0026 | 0.0271 | 0.0184 | 0.0039 | 0.0877 |
| | | DeepVariant + LongPhase | 2,160,636 | 0.0163 | 0.0036 | 0.0077 | 0.0194 | 0.0059 | 0.1967 |
| | Verkko trio | WhatsHap | 2,145,204 | 0.0261 | 0.0130 | 0.0759 | 0.0272 | 0.0178 | 0.2649 |
| | | LongPhase | 2,138,690 | 0.0247 | 0.0116 | 0.0115 | 0.0256 | 0.0164 | 0.2008 |
| | | Margin | 2,134,061 | 0.0428 | 0.0063 | 0.0070 | 0.0350 | 0.0111 | 0.0378 |
| | | HapCUT2 | 2,145,514 | 0.0265 | 0.0132 | 0.0979 | 0.0274 | 0.0180 | 0.3158 |
| | | HiPhase | 2,135,262 | 0.0254 | 0.0119 | 0.0281 | 0.0262 | 0.0166 | 0.1176 |
| | | DeepVariant + LongPhase | 2,130,805 | 0.0276 | 0.0127 | 0.0072 | 0.0269 | 0.0174 | 0.1957 |

**Supplementary Table 17. Detailed software versions and model configurations.**

| Tool | Version | Used for |
|---|---|---|
| WhatsHap | 2.8 | phasing, haplotagging, evaluation (compare, stats) |
| LongPhase | 2.1 | phasing |
| Margin | v2.3.1-25-gbb1e16a | phasing; parameter files allParams.phase_vcf.ont.json, allParams.phase_vcf.pb-hifi.json |
| HapCUT2 | 1.3.4 | phasing |
| HiPhase | 1.7.0 | phasing (PacBio) |
| MethPhaser | 0.0.4 | methylation-based extension of phase blocks |
| modkit | 0.6.4 | 5mC calls for MethPhaser |
| Clair3 | 2.0.4 | variant calling; models r1041_e82_400bps_sup_v410 (ONT 4 kHz), r1041_e82_400bps_sup_v500 (ONT 5 kHz), hifi_sequel2, hifi_revio |
| DeepVariant | 1.10.0 | variant calling; models ONT_R104, PACBIO |
| longcallD | 0.0.11 | variant calling; presets --ont, --hifi |
| minimap2 | 2.31 | alignment to T2T-CHM13 (v2.0 and v1.0), the Q100 parental assemblies and the masked GRCh38 |
| SAMtools | 1.15.1 | downsampling, BAM processing |
| BCFtools | 1.24 | VCF processing, truth preparation |
| hifiasm | 0.25.0 | assembly |
| Verkko | 2.3.2 | trio assembly |
| yak | 0.1 | parental k-mers for hifiasm trio |
| Meryl | 1.4.2 | parental k-mers for Verkko |
| Merqury | 1.4.1 | hap-mers |
| dipcall | 0.3 | variants from assemblies |

**Supplementary Table 18. Runtime and memory usage comparison across phasing methods.**

| | ONT 5 kHz | | | PacBio Revio | | |
|---|---|---|---|---|---|---|
| Phaser | Wall (s) | CPU (s) | Memory (MB) | Wall (s) | CPU (s) | Memory (MB) |
| LongPhase | 20.1 | 32.5 | 535 | 12.4 | 22.5 | 433 |
| HapCUT2 | 118.2 | 110.1 | 497 | 81.3 | 87.8 | 497 |
| HiPhase | – | – | – | 177.7 | 180.8 | 3,066 |
| WhatsHap | 227.8 | 226.9 | 418 | 221.7 | 221.3 | 445 |
| Margin | 478.1 | 485.6 | 252 | 510.8 | 517.6 | 271 |

#### Supplementary Table 19. Read haplotagging with WhatsHap and LongPhase.

(a) T2T-CHM13

| | | Read haplotagged by both | | Read haplotagged by one | | |
|---|---|---|---|---|---|---|
| Platform | Phased VCF | Same | Different | WhatsHap only | LongPhase only | Neither |
| ONT 4 kHz | WhatsHap | 66.17 | 0.038 | 0.165 | 0.210 | 33.42 |
| | LongPhase | 65.97 | 0.021 | 0.115 | 0.169 | 33.72 |
| | Margin | 66.24 | 0.034 | 0.211 | 0.201 | 33.31 |
| | HapCUT2 | 66.15 | 0.038 | 0.170 | 0.222 | 33.42 |
| ONT 5 kHz | WhatsHap | 59.30 | 0.034 | 0.163 | 0.282 | 40.22 |
| | LongPhase | 59.16 | 0.026 | 0.127 | 0.280 | 40.40 |
| | Margin | 59.53 | 0.038 | 0.227 | 0.274 | 39.93 |
| | HapCUT2 | 59.21 | 0.036 | 0.181 | 0.282 | 40.29 |
| PacBio Sequel II | WhatsHap | 73.78 | 0.011 | 0.058 | 0.099 | 26.05 |
| | LongPhase | 73.78 | 0.006 | 0.052 | 0.106 | 26.05 |
| | Margin | 75.88 | 0.011 | 0.111 | 0.099 | 23.90 |
| | HapCUT2 | 73.80 | 0.008 | 0.059 | 0.105 | 26.03 |
| | HiPhase | 73.74 | 0.012 | 0.045 | 0.068 | 26.13 |
| PacBio Revio | WhatsHap | 73.46 | 0.021 | 0.068 | 0.103 | 26.35 |
| | LongPhase | 73.40 | 0.021 | 0.067 | 0.092 | 26.42 |
| | Margin | 74.61 | 0.023 | 0.106 | 0.088 | 25.17 |
| | HapCUT2 | 73.50 | 0.024 | 0.075 | 0.097 | 26.31 |
| | HiPhase | 73.42 | 0.024 | 0.049 | 0.082 | 26.42 |

(b) GRCh38

| | | Read haplotagged by both | | Read haplotagged by one | | |
|---|---|---|---|---|---|---|
| Platform | Phased VCF | Same | Different | WhatsHap only | LongPhase only | Neither |
| ONT 4 kHz | WhatsHap | 63.66 | 0.035 | 0.168 | 0.205 | 35.93 |
| | LongPhase | 63.64 | 0.030 | 0.115 | 0.194 | 36.02 |
| | Margin | 63.74 | 0.037 | 0.221 | 0.208 | 35.80 |
| | HapCUT2 | 63.66 | 0.036 | 0.164 | 0.208 | 35.93 |
| ONT 5 kHz | WhatsHap | 56.26 | 0.026 | 0.148 | 0.253 | 43.31 |
| | LongPhase | 56.09 | 0.023 | 0.112 | 0.246 | 43.52 |
| | Margin | 56.49 | 0.031 | 0.223 | 0.247 | 43.01 |
| | HapCUT2 | 56.20 | 0.025 | 0.149 | 0.256 | 43.37 |
| PacBio Sequel II | WhatsHap | 70.63 | 0.004 | 0.090 | 0.092 | 29.18 |
| | LongPhase | 70.62 | 0.004 | 0.074 | 0.085 | 29.22 |
| | Margin | 72.67 | 0.006 | 0.120 | 0.111 | 27.09 |
| | HapCUT2 | 70.66 | 0.004 | 0.095 | 0.086 | 29.15 |
| | HiPhase | 70.68 | 0.012 | 0.069 | 0.058 | 29.18 |
| PacBio Revio | WhatsHap | 70.12 | 0.014 | 0.083 | 0.108 | 29.67 |
| | LongPhase | 69.94 | 0.012 | 0.060 | 0.097 | 29.89 |
| | Margin | 71.33 | 0.017 | 0.097 | 0.111 | 28.45 |
| | HapCUT2 | 70.09 | 0.014 | 0.094 | 0.105 | 29.70 |
| | HiPhase | 70.09 | 0.019 | 0.057 | 0.076 | 29.76 |

### Supplementary Figures

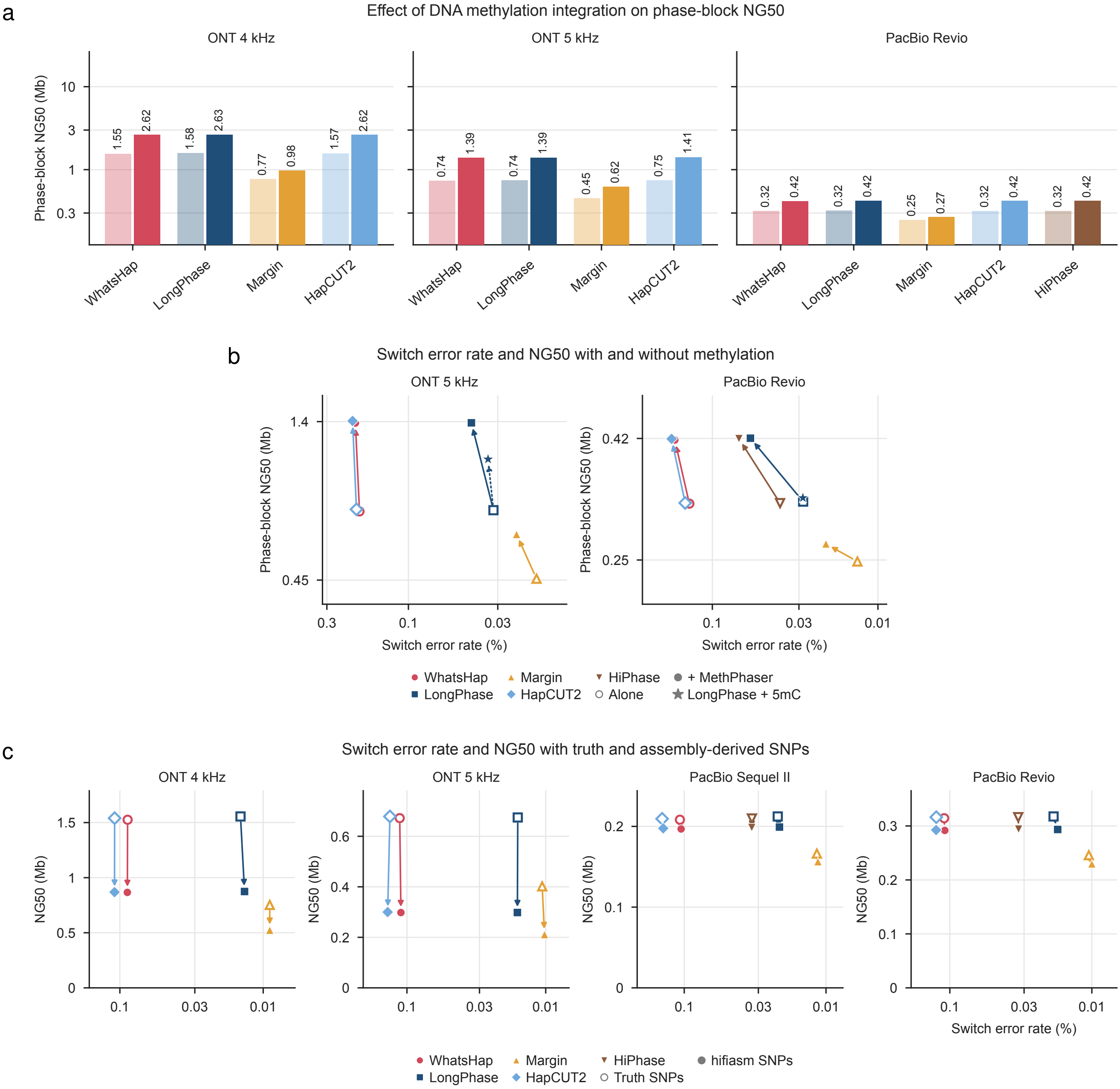

**Supplementary Figure 1. Methylation-assisted phasing and assembly-derived SNPs on GRCh38.**
(a) Phase-block NG50 before and after MethPhaser-based phase-block extension across phasing methods and sequencing platforms at 30× on GRCh38. (b) Switch error rates and phase-block NG50 with and without methylation-assisted phasing on ONT 5 kHz and PacBio Revio at 30× on GRCh38. (c) Switch error rates and phase-block NG50 with GIAB truth SNPs and hifiasm-derived SNPs at 30× on GRCh38.

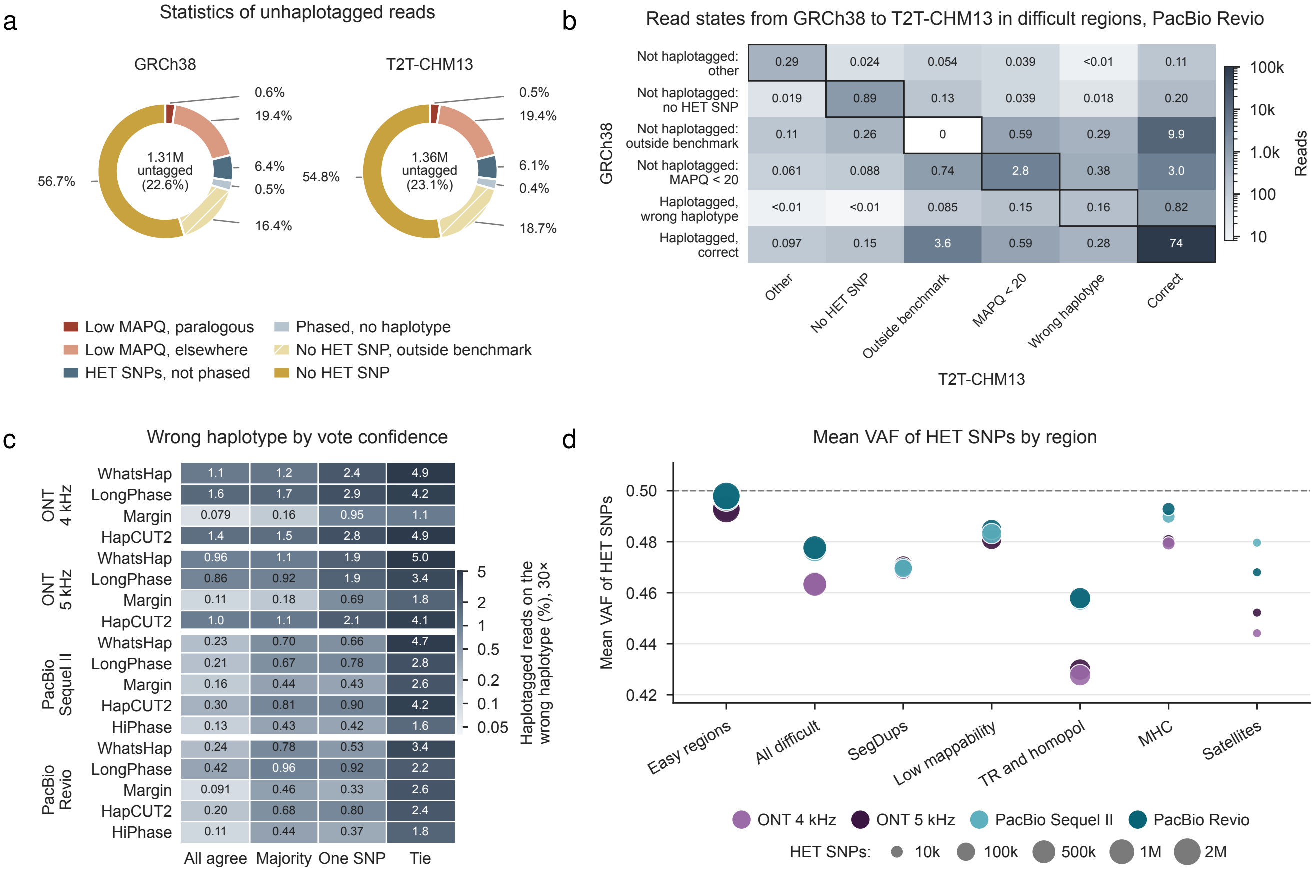

**Supplementary Figure 2. Read haplotagging on PacBio Revio and GRCh38.**

(a) Distribution of reasons for unhaplotagged reads in PacBio Revio data using GRCh38 and T2T-CHM13. (b) Comparison of read haplotagging states between GRCh38 (rows) and T2T-CHM13 (columns) in difficult genomic regions using PacBio Revio data. (c) Percentage of incorrectly haplotagged reads across phasing methods and sequencing platforms at 30× on GRCh38, grouped by allele-support confidence. (d) Mean VAFs of heterozygous SNPs across genomic regions and sequencing platforms at 30× on GRCh38.

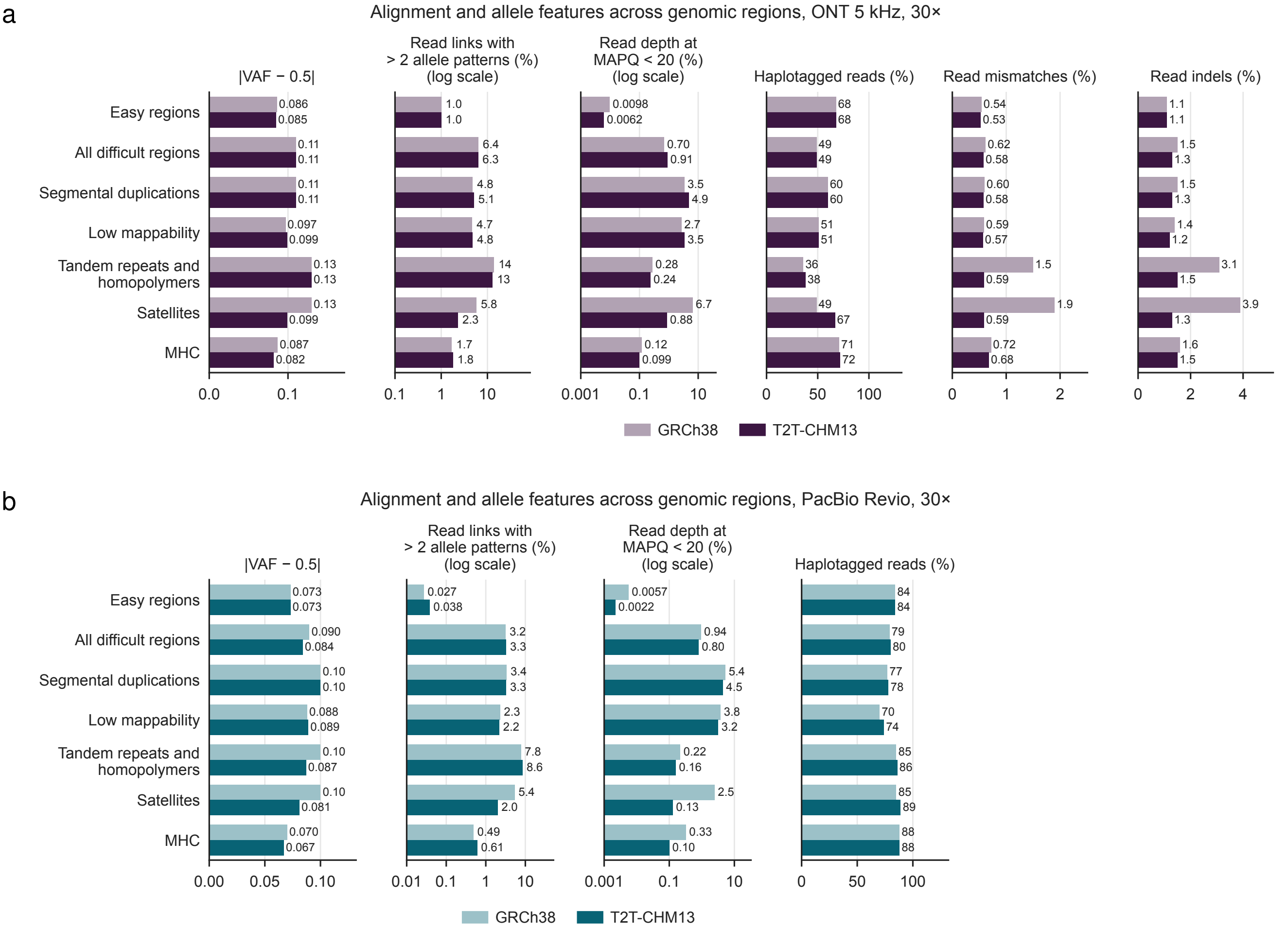

**Supplementary Figure 3. Alignment and allele features across genomic regions.**

(a, b) Comparison of read alignment and allele features between GRCh38 and T2T-CHM13 across genomic regions using WhatsHap with GIAB truth variants at 30× on ONT 5 kHz (a) and PacBio Revio (b) data. Read mismatch and indel rates are not available for PacBio Revio on GRCh38.

### Supplementary Notes

#### Supplementary Note 1. Command lines used

##### Read alignment to T2T-CHM13 v2.0

```
minimap2 -ax <lr:hq | map-hifi> -y -R '<read group>' -t <threads> chm13v2.0.fa <reads.fastq>
```

##### Coverage and downsampling (fixed seed 1)

```
mosdepth -n -t <threads> <prefix> <aligned.bam>
samtools view -b -x HP -x PS -x PC -s 1.<fraction> -o <cell.bam> <aligned.bam>
```

##### Variant calling

```
run_clair3.sh --bam_fn=<cell.bam> --ref_fn=<ref.fa> --threads=<threads> \
  --platform=<ont | hifi> --model_path=<model> --sample_name=<sample> \
  --bed_fn=<benchmark.bed> --output=<dir> --remove_intermediate_dir --use_gpu

run_deepvariant --model_type=<ONT_R104 | PACBIO> --ref=<ref.fa> --reads=<cell.bam> \
  --regions=<benchmark.bed> --sample_name=<sample> --output_vcf=<calls.vcf.gz> \
  --num_shards=<threads> --intermediate_results_dir=<dir>

longcallD call -t <threads> <--ont | --hifi> --region-file <benchmark.bed> <ref.fa> <cell.bam>
```

##### Phasing

```
whatshap phase --output <phased.vcf.gz> --reference <ref.fa> --sample <sample> \
  --ignore-read-groups --internal-downsampling 15 <input.vcf.gz> <cell.bam>

longphase phase -s <input.vcf> -b <cell.bam> -r <ref.fa> -t <threads> -o <prefix> \
  <--ont | --pb> [--indels]

margin phase <cell.bam> <ref.fa> <input.vcf> \
  <allParams.phase_vcf.ont.json | allParams.phase_vcf.pb-hifi.json> -t <threads> -o <prefix> -M

# HapCUT2: read fragments, then phasing
extractHAIRS <--ont 1 | --pacbio 1> [--indels 1] --bam <cell.bam> --VCF <input.vcf> \
  --ref <ref.fa> --out <fragments>
HAPCUT2 --fragments <fragments> --VCF <input.vcf> --output <prefix> --outvcf 1

hiphase --bam <cell.bam> --vcf <input.vcf.gz> --reference <ref.fa> --sample-name <sample> \
  --ignore-read-groups --threads <threads> --output-vcf <phased.vcf.gz>
```

##### Read haplotagging

```
whatshap haplotag --reference <ref.fa> --sample <sample> --ignore-read-groups \
  --skip-missing-contigs --output-haplotag-list <tags.tsv> -o /dev/null <phased.vcf.gz> <cell.bam>

longphase haplotag -r <ref.fa> -s <phased.vcf.gz> -b <cell.bam> -t <threads> -o <prefix>
```

##### Evaluation of phasing

```
whatshap stats --tsv <stats.tsv> --chr-lengths <autosome_lengths.tsv> <phased.vcf.gz>
whatshap compare --sample <sample> --names truth,<phaser> --tsv-pairwise <compare.tsv> \
  --only-snvs <truth.phased.vcf.gz> <phased.vcf.gz>
```

##### Parental truth labels of reads

```
# 1) alignment to the parental assembly
minimap2 -c --secondary=yes -N 10 -p 0.5 -x <lr:hq | map-hifi> -t <threads> hg002v1.1.fasta.gz <reads.fastq>

# 2) parental k-mers
yak count -k31 -b37 -t <threads> -o pat.yak <paternal reads> <paternal reads>
yak count -k31 -b37 -t <threads> -o mat.yak <maternal reads> <maternal reads>
yak triobin -t <threads> pat.yak mat.yak <reads.fastq>

# 3) informative SNPs between the two haplotypes of the Q100 assembly
minimap2 -cx asm5 --cs -t <threads> maternal.fa paternal.fa | sort -k6,6 -k8,8n > pat_to_mat.paf
paftools.js call pat_to_mat.paf > pat_to_mat.variants.txt
minimap2 -ax <lr:hq | map-hifi> --secondary=no -t <threads> maternal.fa <reads.fastq>
```

#### Methylation-assisted phasing

```
# LongPhase with 5mC
longphase modcall -b <cell.bam> -r <ref.fa> -t <threads> -o <modcall>
longphase phase -s <input.vcf> -b <cell.bam> -r <ref.fa> --mod-file <modcall.vcf> \
  -t <threads> -o <prefix> <--ont | --pb>

# MethPhaser on the output of each phasing method
modkit adjust-mods <cell.bam> <5mC_only.bam> --ignore <code>
whatshap haplotag --reference <ref.fa> --sample <sample> --ignore-read-groups \
  -o <tagged.bam> <phased.vcf.gz> <5mC_only.bam>
whatshap stats --sample <sample> --gtf <blocks.gtf> <phased.vcf.gz>
meth_phaser_parallel -b <tagged.bam> -r <ref.fa> -g <blocks.gtf> -vc <phased.vcf.gz> \
  -t <threads> -o <dir>
meth_phaser_post_processing -ib <tagged.bam> -if <dir> -ov <out.vcf> -ob <out> \
  -vc <phased.vcf.gz> -t <threads>
```

#### Assembly-based phasing

```
hifiasm -o asm -t <threads> [--ont] [-1 pat.yak -2 mat.yak] <reads.fastq>

# Verkko
meryl count compress k=30 threads=<threads> memory=<GB> <paternal reads> output pat.k30.meryl
meryl count compress k=30 threads=<threads> memory=<GB> <maternal reads> output mat.k30.meryl
hapmers.sh mat.k30.meryl pat.k30.meryl
verkko -d <dir> --hifi <reads.fastq> --hap-kmers pat.k30.only.meryl mat.k30.only.meryl trio \
  --local-cpus <threads> --local-memory <GB>

# variants from the two haplotypes
run-dipcall -t <threads> <prefix> <ref.fa> hap1.fa hap2.fa > dip.mak
make -j2 -f dip.mak
```

#### Runtime and peak memory (chromosome 20)

```
/usr/bin/time -v <phasing command above>
```
